# Covalent Modification of Aspartic Acid K-Ras Mutants G12D and G13D Using Sulfamate-Acetamide Electrophiles

**DOI:** 10.64898/2026.12.09.772459

**Authors:** Dattatraya-Gautam Rawale, Niv Koriat, Adi Rogel, Ronen Gabizon, Almog Nadir, Harish Battu, Yuval Avivi, Orly Dym, Nir London

## Abstract

Targeted covalent binding of acidic residues remains challenging because of their weak nucleophilicity and high abundance on protein surfaces. Here, we introduce sulfamate acetamides as electrophilic warheads for proximity-driven covalent targeting of oncogenic K-Ras mutants bearing aspartate substitutions. Installation of sulfamate acetamides onto the high-affinity K-Ras^G12D^ reversible inhibitor MRTX1133 enabled efficient covalent modification of Asp12 despite low intrinsic reactivity toward model aspartate and glutamate nucleophiles. We identified DR-2, a methyl-sulfamate derivative that combines efficient and stable K-Ras^G12D^ covalent labeling with low intrinsic reactivity. We confirmed the predicted covalent ester formation by X-ray crystallography. DR-2 displayed cellular activity in K-Ras-mutant cancer cells and suppressed downstream ERK phosphorylation. We further extended this approach to K-Ras^G13D^, an understudied, yet prevalent, K-Ras mutation for which no covalent inhibitors have been reported. Systematic linker optimization resulted in NK-31, as a covalent binder of mutant Asp13. Structural characterization of the K-Ras^G13D^-NK-31 complex revealed the molecular basis for covalent engagement of the more distal Asp13 residue. To our knowledge, this represents the first structure of a small-molecule inhibitor covalently bound to Asp13 of K-Ras^G13D^. Together, these findings establish sulfamate acetamides as a versatile electrophilic platform for proximity-driven covalent targeting of weakly nucleophilic acidic residues and expand the chemical strategies available for targeting oncogenic K-Ras mutants.

## Introduction

K-Ras is a small GTPase that transduces extracellular signals through multiple downstream signaling pathways, thereby regulating cellular processes such as growth, proliferation, and differentiation^1,2^. K-Ras functions by cycling between an active GTP-bound state and an inactive GDP-bound state. This cycle is highly regulated by guanine nucleotide exchange factors (GEFs), which promote GDP release, allowing the binding of the more abundant GTP, thereby activating K-Ras, and by GTPase-activating proteins (GAPs), which accelerate GTP hydrolysis and return K-Ras to its inactive GDP-bound state^3^. Oncogenic mutations in K-Ras disrupt this regulatory cycle, resulting in constitutive activation of K-Ras and persistent downstream signaling ultimately leading to tumorigenesis. K-Ras mutations are among the most common alterations in human cancer and occur in approximately 31% of non-small cell lung cancers (NSCLC), 43% of colorectal cancers (CRC), and 85% of pancreatic ductal adenocarcinomas (PDAC)^4^. Their high prevalence has driven extensive efforts to develop selective inhibitors targeting mutant K-Ras.

For many years, K-Ras was considered an “undruggable” target because of its relatively smooth surface and the absence of well-defined binding pockets for small-molecule ligands, together with its picomolar affinity for guanine nucleotides and the high intracellular concentrations of GDP and GTP^5^. This paradigm shifted in 2013 when Shokat and co-workers identified an inducible allosteric binding site, now known as the Switch-II Pocket (SWII pocket), using cysteine-reactive small-molecule fragments that selectively targeted K-Ras^G12C^ mutant^6^. The discovery of this previously unrecognized druggable pocket ultimately led to the development of the FDA-approved covalent inhibitors sotorasib^7^ and adagrasib^8^, establishing covalent inhibition as a successful therapeutic strategy for mutant K-Ras.

Targeted covalent inhibitors (TCIs), such as these, became a staple of modern drug discovery^9–11^ by enabling selective and sustained inhibition of disease-associated proteins. TCIs combine high-affinity noncovalent recognition with covalent bond formation between an electrophilic warhead and a nucleophilic amino acid residue, resulting in prolonged target occupancy, enhanced pharmacodynamic effects, and improved mutant selectivity^12^. Consequently, as K-Ras demonstrates, covalent inhibition has emerged as a powerful strategy for targeting proteins previously considered undruggable.

Building on this success, extensive efforts have focused on targeting other clinically important K-Ras mutants, including G12D and G13D, which lack a nucleophilic cysteine and therefore cannot be targeted using conventional cysteine-directed warheads. A major advance was the discovery of MRTX1133, a highly potent and selective reversible inhibitor of K-Ras^G12D^ developed by Mirati Therapeutics^13^. Its well-characterized binding mode and high affinity make MRTX1133 an attractive scaffold for the design of covalent inhibitors targeting K-Ras mutants containing aspartate substitutions.

K-Ras^G12D^ is the most prevalent K-Ras mutation, accounting for approximately one-third of all K-Ras-mutant tumors^14^. K-Ras^G13D^, although less common, is also a clinically important mutation, occurring in approximately 7–10% of colon cancer patients in the United States^15,16^. The high clinical prevalence of these mutations underscores the need to develop selective covalent inhibitors targeting the G12D and G13D mutations. Unlike K-Ras^G12C^, which introduces a highly nucleophilic cysteine that can be selectively targeted by electrophilic warheads, both K-Ras^G12D^ and K-Ras^G13D^ replace glycine with an aspartic acid. The weak nucleophilicity of the aspartate side chain, together with the high abundance of aspartate residues on protein surfaces, makes the development of potent and selective covalent inhibitors considerably more challenging. Additional challenges are specific to K-Ras^G13D^ ^17^, including the greater distance of Asp13 from the Switch-II Pocket, the expected conformational flexibility of its side chain, and its solvent exposure, which may impose a desolvation penalty^18^. Moreover, K-Ras^G13D^ exhibits a faster nucleotide exchange rate and lower nucleotide affinity^19^, which together reduce the population of the GDP-bound state preferred by many K-Ras inhibitors.

The development of covalent warheads has historically focused on highly nucleophilic amino acid residues, with cysteine serving as the principal target owing to its high nucleophilicity and relatively low abundance on protein surfaces^20,21^. Lysine has also emerged as an attractive target for covalent inhibition^22^. More recently, sulfur(VI)-based chemistries have enabled promising advances in the covalent targeting of tyrosine^23,24^ and histidine^25^, although selective covalent targeting of these residues remains challenging. Furthermore, proof-of-concept studies have demonstrated the feasibility of covalently targeting additional amino acid residues, including arginine^26^, non-catalytic serine^27^, methionine^28,29^ and other^30^. Nevertheless, broadly applicable warheads for these residues remain scarce^31,32^.

Several classes of strained heterocyclic electrophiles, including aziridines^33,34^, β-lactones^35^, and epoxides^36^, have been developed for covalent targeting of the mutant Asp12 residue in K-Ras^G12D^ via nucleophilic ring opening. More recently, diazoacetamide-based warheads developed independently by the Shokat and Zhou groups provided an alternative strategy based on denitrogenative alkylation, enabling highly chemoselective modification of K-Ras^G12D^ ^37,38^. A recent study introduced carbodiimide-based warheads as an alternative strategy for covalent targeting of Asp12 in K-Ras^G12D^, further expanding the range of electrophilic approaches for targeting this mutant^39^.

Despite these advances, the repertoire of electrophilic warheads capable of targeting mutant aspartate residues remains limited, highlighting the need for new chemotypes with distinct reactivity and greater synthetic versatility. We have previously developed sulfamate acetamides as an attractive electrophilic warhead that provide tunable electrophilicity, synthetic accessibility and the opportunity for covalent ligand directed release (CoLDR) chemistry^40^. *Sulfonates* were previously shown proteomically to be able to covalently label acidic residues^41^ however are likely too reactive to serve as selective chemical probes or therapeutics. *Sulfamates*’ reactivity can be tuned to be very mild^40^, which suggested that sulfamate acetamides represent a promising platform for the development of covalent inhibitors targeting mutant aspartate residues.

Here we employed the MRTX1133 scaffold to develop sulfamate-based covalent inhibitors targeting K-Ras^G12D^ and K-Ras^G13D^. We identified a low reactivity methyl-sulfamate derivative that efficiently labels K-Ras^G12D^ in vitro and in cells, and further extended this approach to K-Ras^G13D^, for which no covalent inhibitors have been reported. Linker optimization identified NK-31 which was able to fully label mutant Asp13, and enable what to our knowledge is the first structure of K-Ras^G13D^ bound by a covalent inhibitor. Together, these findings establish sulfamate acetamides as a suitable electrophile for proximity-driven covalent targeting of weakly nucleophilic acidic residues.

## Results

### Low Reactivity Sulfamate Acetamides Can Modify K-Ras^G12D^

To evaluate the potential of sulfamate acetamides as electrophilic warheads for covalent targeting of K-Ras^G12D^, we synthesized a series of MRTX1133-derived analogues by installing sulfamate acetamide electrophiles onto the free amine of MRTX1133 (Figure 1A). Incorporation of methyl, isopropyl, and phenyl sulfamate acetamide warheads afforded compounds DR-2, DR-3, and DR-4, respectively. We also synthesized and evaluated under the same conditions two reference compounds: the corresponding chloroacetamide analogue (DR-1) and a sulfonate analogue (DR-5), while the precursor pre-1 served as a noncovalent analogue.

**Figure 1.**
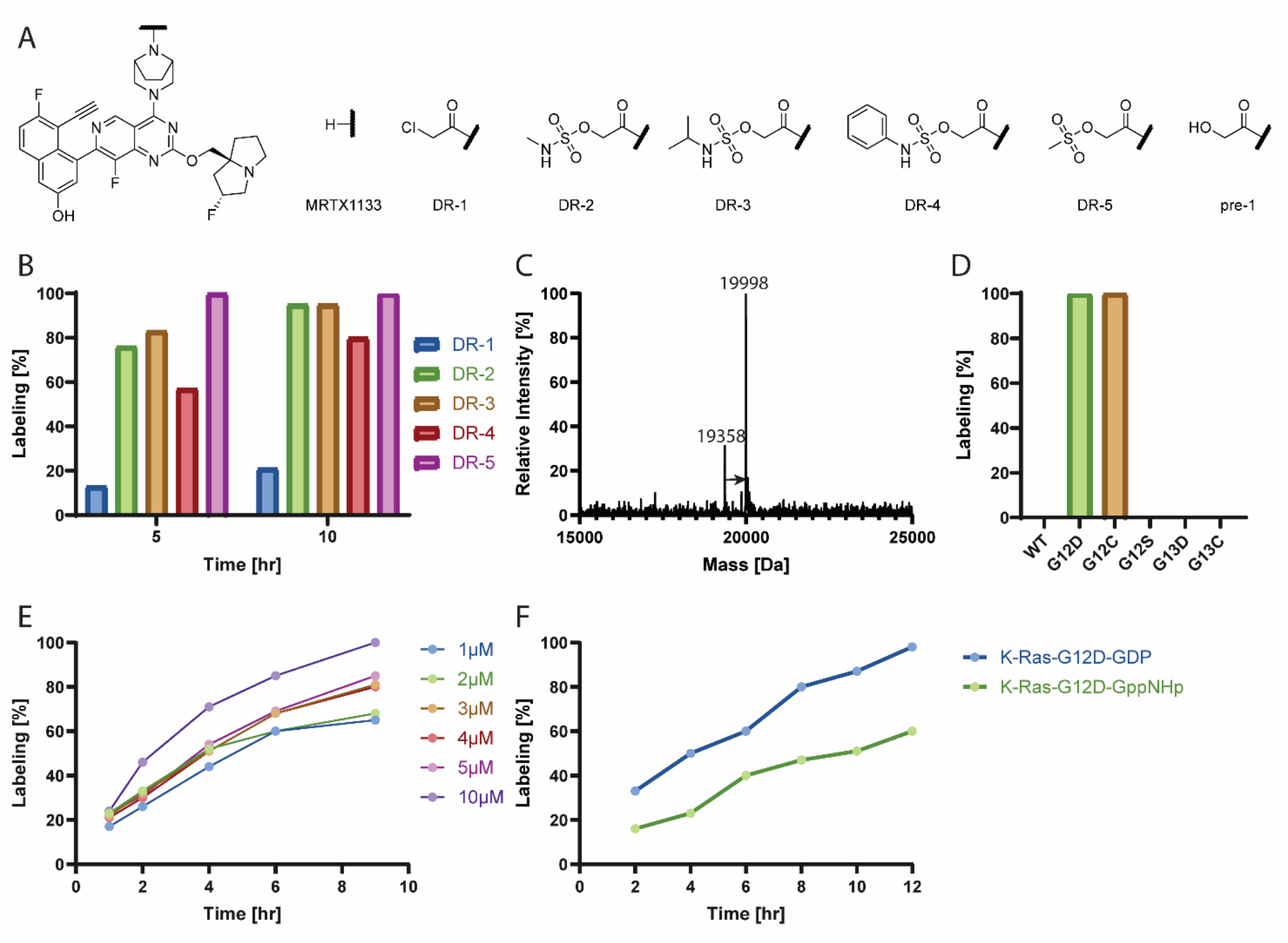
Identification and characterization of DR-2 for covalent K-Ras^G12D^ labeling. (A) Chemical structures of the tested compounds. (B) Labeling of K-Ras^G12D^·GDP (1 µM) by DR-1-DR-5 (5 µM) following incubation of 5 or 10 h at room temperature. (C) Mass shift of K-Ras^G12D^·GDP (1 µM) following incubation with DR-2 (5 µM) for 5 h at room temperature. (D) Labeling of different K-Ras·GDP mutants (1 µM) by DR-2 (50 µM) following incubation for 24 h at room temperature. (E) Concentration-dependent labeling kinetics of K-Ras^G12D^·GDP (1 µM) by DR-2 at room temperature. (F) Nucleotide-dependent labeling of K-Ras^G12D^·GDP and K-Ras^G12D^·GppNHp (1 µM) by DR-2 (5 µM) at room temperature. Experiments were performed in HEPES buffer containing 150 mM NaCl, 1% DMSO, pH 7.5. In (B) and (C) HEPES concentration was 25 mM, whereas in (D)-(F) HEPES concentration was 50 mM.

We first evaluated the intrinsic reactivity of the sulfamate acetamides toward biologically relevant nucleophiles by incubation with glutathione (GSH), aspartic acid, and glutamic acid. DR-5 exhibited the highest reactivity toward GSH, with approximately 50% of the starting material remaining after 1 h. DR-1 and DR-3 reached the same level of conversion after approximately 2 and 6 h, respectively. In contrast, more than 50% of DR-2 and DR-4 remained even after 20 h, indicating substantially lower GSH reactivity (Figure S1). No detectable reaction was observed between the sulfamate acetamide analogues (DR-2-DR-4) and either protected Aspartate (Figure S2) or protected Glutamate (Figure S3).

Although the sulfamate acetamides showed no detectable reactivity toward Asp or Glu model compounds, we next investigated whether the high-affinity binding of MRTX1133 to K-Ras could promote covalent modification of K-Ras^G12D^ through proximity-driven reactivity. While the chloroacetamide DR-1 achieved only 21% labeling of recombinant K-Ras^G12D^ (10 h, 1μM protein, 5μM compound, RT), the sulfamate acetamide derivatives DR-2, DR-3, and DR-4 achieved 95%, 95%, and 80% labeling, respectively, under the same conditions (Figure 1B), while the more reactive sulfonate derivative (DR-5) achieved complete (100%) labeling within 5 h.

The observed mass shift of the sulfamate acetamides was consistent with the expected mass increase corresponding to addition of the adduct remaining after elimination of the sulfamate (Figure 1C), supporting the proposed reaction mechanism (Figure 2).

**Figure 2.**
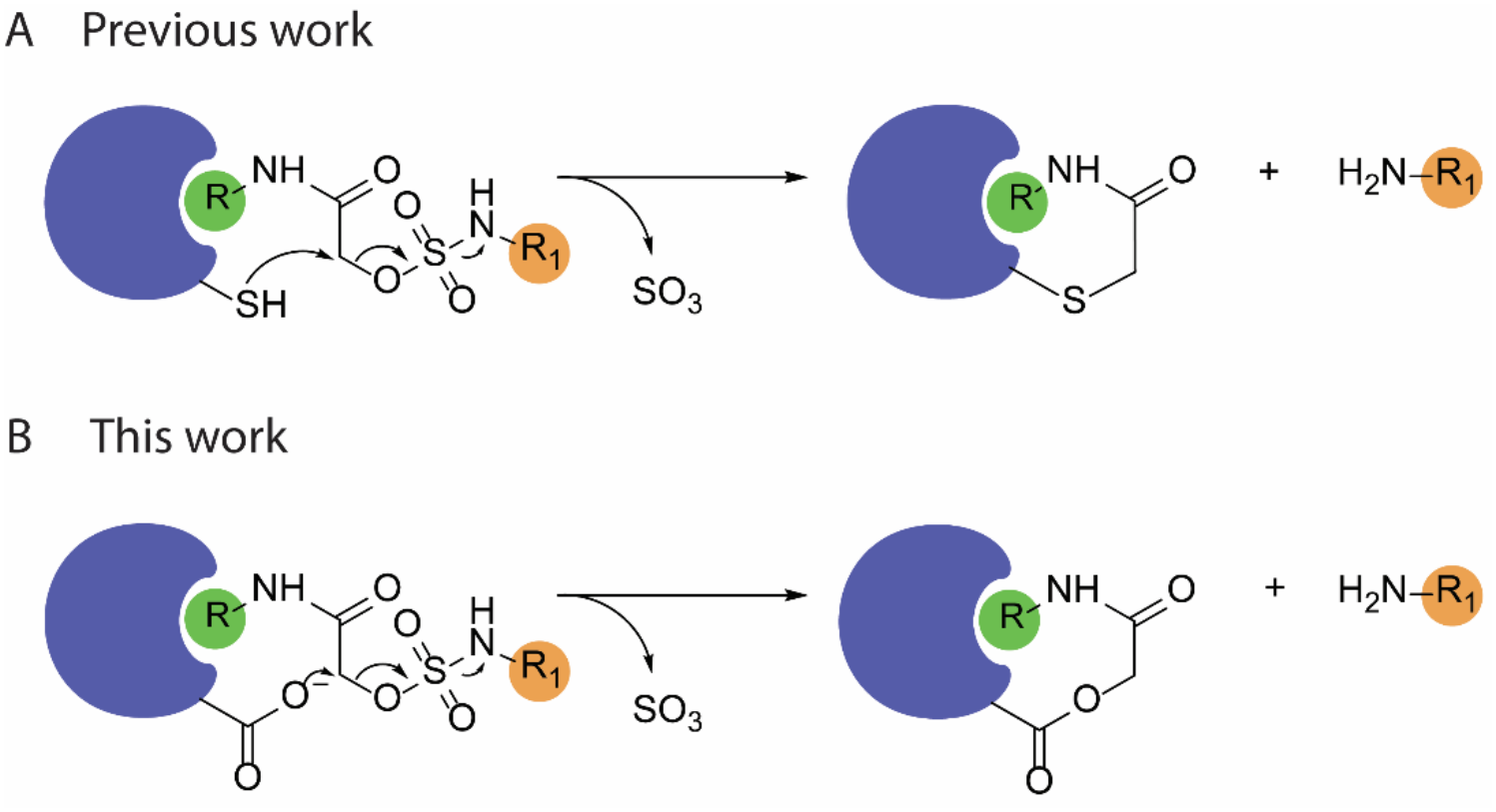
Proposed mechanism for covalent labeling of K-Ras by sulfamate acetamide derivatives. (A) previous work targeted cysteine residues. (B) This work targets aspartate residues. The recognition element (R; MRTX1133 in this study) mediates noncovalent binding to K-Ras, positioning the sulfamate acetamide warhead in close proximity to the target residue, thereby enabling covalent reaction. The carboxylate oxygen of Asp12/13 attacks the electrophilic α-carbon of the sulfamate acetamide warhead, forming a covalent bond and releasing sulfur trioxide (SO₃) and free amine (H_2_N-R_1_) as leaving groups.

While DR-2 and DR-3 exhibited comparable labeling efficiencies toward K-Ras^G12D^, the GSH assay (Figure S1) demonstrated that DR-2 has lower intrinsic reactivity than DR-3. Therefore we selected DR-2 for further characterization, as it exhibited the best balance between protein labeling efficiency and low intrinsic reactivity, suggesting a greater potential for selective engagement of the target protein.

### Characterization of DR-2 Covalent Labeling

DR-2 exclusively labeled K-Ras^G12D^ and K-Ras^G12C^, whereas no covalent labeling was detected for wild-type K-Ras or three other K-Ras mutants: G12S, G13D, and G13C, under the same conditions (Figure 1D). DR-2 labeled K-Ras^G12D^ in a dose- and time-dependent manner, consistent with the behavior of a covalent binder (Figure 1E). However, increasing the concentration of DR-2 above 10 µM did not substantially improve K-Ras^G12D^ labeling, potentially due to reduced compound solubility at higher concentrations (Figure S4).

In terms of nucleotide preference, DR-2 was able to form covalent adducts with both GDP-bound K-Ras^G12D^ as well as K-Ras^G12D^ bound to GppNHp, a non-hydrolyzable GTP analog that mimics the GTP-bound state. Labeling of the GppNHp-bound form displayed slightly slower kinetics (Figure 1F).

The covalent labeling of K-Ras^G12D^ by DR-2 was insensitive to pH in the range of pH 6.0-7.5 (Figure S5). The stability of DR-2 itself was evaluated in phosphate-buffered saline (PBS, pH 6.0-7.5; RT; 24h; Figure S6). DR-2 exhibited moderate aqueous stability across the tested pH range, with a modest pH-dependent increase in hydrolysis. After 24 h, 85%, 83%, 80%, and 79% of intact DR-2 remained at pH 6.0, 6.5, 7.0, and 7.5, respectively, corresponding to approximately 15–21% hydrolysis. The stability of the K-Ras^G12D^-DR-2 covalent adduct was subsequently evaluated in PBS (pH 6.0-8.0) at 37 °C for 24 h (Figure S7). In contrast to the free compound, the covalent adduct was highly stable under mildly acidic and neutral conditions, with no detectable hydrolysis at pH 6.0-7.0. Hydrolysis increased at higher pH, reaching approximately 9% and 17% at pH 7.5 and 8.0, respectively.

We also evaluated the thermal stabilization of K-Ras^G12D^ by DR-2 using differential scanning fluorimetry (DSF). Formation of the covalent adduct resulted in a 21 °C increase in the melting temperature (Tₘ) relative to the unmodified protein, indicating substantial thermal stabilization of K-Ras^G12D^ upon DR-2 binding (Figure S8).

### Structural Characterization of the K-Ras^G12D^-DR-2 Complex

We were able to determine the crystal structure of the covalent K-Ras^G12D^-DR-2 complex, providing structural insight into the binding mode of DR-2 (PDB ID: 34IW; Figure 3, S9, Table S1). The MRTX1133 scaffold retained its previously reported binding mode within the Switch-II pocket (0.41 Å RMSD; Figure 3A), while the appended sulfamate acetamide warhead formed a new hydrogen bond with the backbone amine of Gly60 and a covalent ester bond with the side chain of Asp12 (Figure 3B). In order to form the bond, the aspartate only slightly adjusted its rotamer in comparison to the MRTX1133 bound structure (Figure 3C).

**Figure 3.**
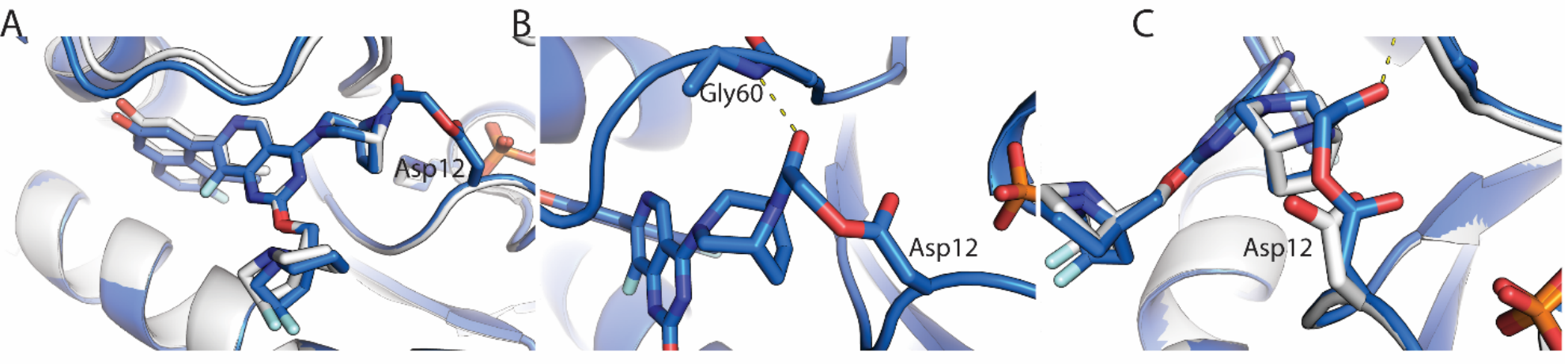
Crystal structure of DR-2 in complex with K-Ras^G12D^·GDP. (A) Overlay of the DR-2-bound structure (blue) with the MRTX1133-bound K-Ras^G12D^·GDP structure (PDB ID: 7RPZ; white). (B) The sulfamate acetamide introduces a covalent bond formation between DR-2 and Asp12, and a hydrogen bond between the amide oxygen of DR-2 and the backbone amine of Gly60. (C) Overlay of the DR-2-bound (blue) and MRTX1133-bound (white) structures, highlighting Asp12 in both structures.

### Cellular Activity of DR-2 in K-Ras G12D and G12C Models

We next evaluated the effects of DR-2 on cellular viability of either AsPC-1 (K-Ras^G12D^) and H358 (K-Ras^G12C^) cells. In AsPC-1 cells, the reversible inhibitor MRTX1133 showed an average EC₅₀ of approximately 90 nM. DR-2 exhibited an average EC₅₀ of approximately 7 µM, whereas pre-1, its precursor lacking the sulfamate acetamide warhead, (but no longer containing the positive charge of MRTX1133) exhibited an average EC₅₀ of approximately 31 µM (Figure 4A). In H358 cells, DR-2 showed the best potency, with an average EC₅₀ of approximately 145 nM, whereas MRTX1133 and pre-1 exhibited average EC₅₀ values of approximately 1.5 and 7 µM, respectively (Figure 4B).

**Figure 4.**
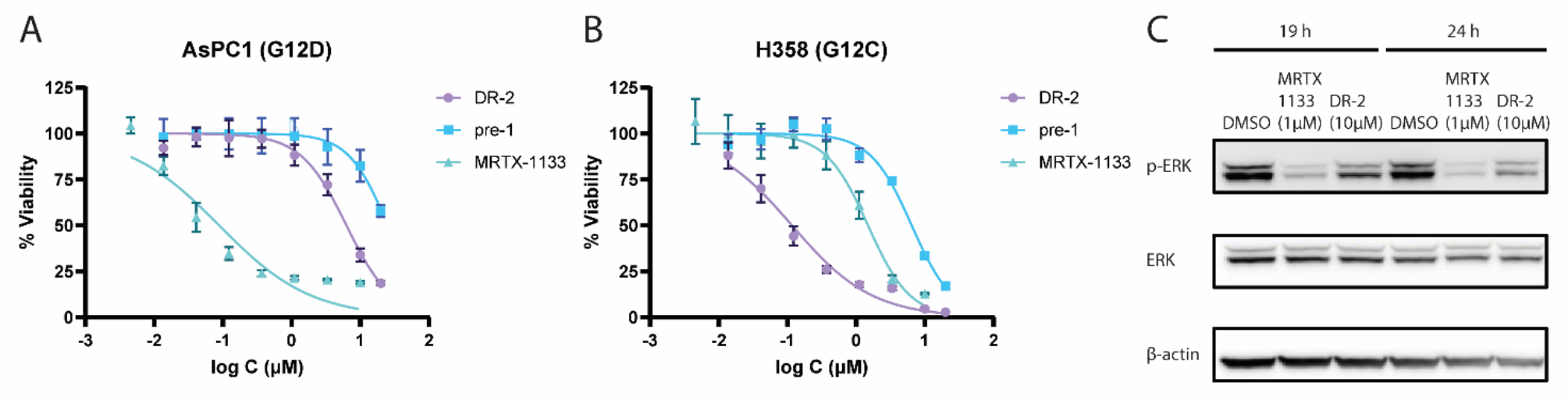
Cellular activity of DR-2 in K-Ras-mutant cancer cells. (A,B) Dose-response analysis of DR-2, pre-1, and MRTX1133 in (A) AsPC-1 (K-Ras^G12D^) and (B) H358 (K-Ras^G12C^) cells. Cells were treated with the indicated compounds for 72 h, and cell viability was measured using the CellTiter Blue Assay (Promega, G8080). Viability was normalized to DMSO-treated controls (100%). Data are shown as mean ± SD of six technical replicates from one representative experiment. Similar results were obtained in four independent experiments for DR-2 and pre-1 and three independent experiments for MRTX1133 (Figure S10). (C) Effect of DR-2 on ERK phosphorylation in K-Ras-mutant cells. AsPC-1 (K-Ras^G12D^) cells were treated with DMSO, MRTX1133 (1 µM), or DR-2 (10 µM) for 19 or 24 h. Cell lysates were analyzed by western blotting for phosphorylated ERK (p-ERK) and total ERK, with β-actin used as a loading control. p-ERK and total ERK were analyzed on separate membranes. The β-actin shown here corresponds to the p-ERK membrane; the β-actin from the total ERK membrane is shown in Figure S12. Similar results were obtained in two more independent experiments for the 24 h time point (Figure S11).

DR-2 also suppressed downstream MAPK signaling in AsPC-1 cells, as assessed by ERK phosphorylation (Figure 4C). Treatment with MRTX1133 (1 µM) or DR-2 (10 µM) reduced pERK levels relative to the DMSO control after 19 h, with a more pronounced reduction observed after 24 h.

### Linker Design and Optimization for Covalent Targeting of K-Ras^G13D^

Encouraged by the ability of sulfamate acetamides to covalently bind the Asp12 mutant, we attempted to develop the first covalent inhibitor targeting K-Ras^G13D^. To do so, we fixed the MRTX1133 scaffold as well as the methyl sulfamate acetamide electrophile of DR-2 and introduced a linker to bridge the additional distance to Asp13. We chose to use amino acids as linkers because they provide a modular synthetic strategy: the carboxylic acid group enables coupling to the free amine of MRTX1133, while deprotection generates a free amine at the opposite end of the linker for subsequent coupling to the electrophilic warhead.

To determine the optimal linker length, we first synthesized four compounds containing the simplest α-, β-, γ-, and δ-amino acid linkers (NK-1-NK-4, respectively; Figures 5 and S13A) and evaluated their ability to covalently label K-Ras^G13D^ (Figure 5A). Among these compounds, NK-3, bearing a γ-amino acid linker, displayed the highest labeling efficiency, identifying γ-linkers as the preferred starting point for further optimization.

**Figure 5.**
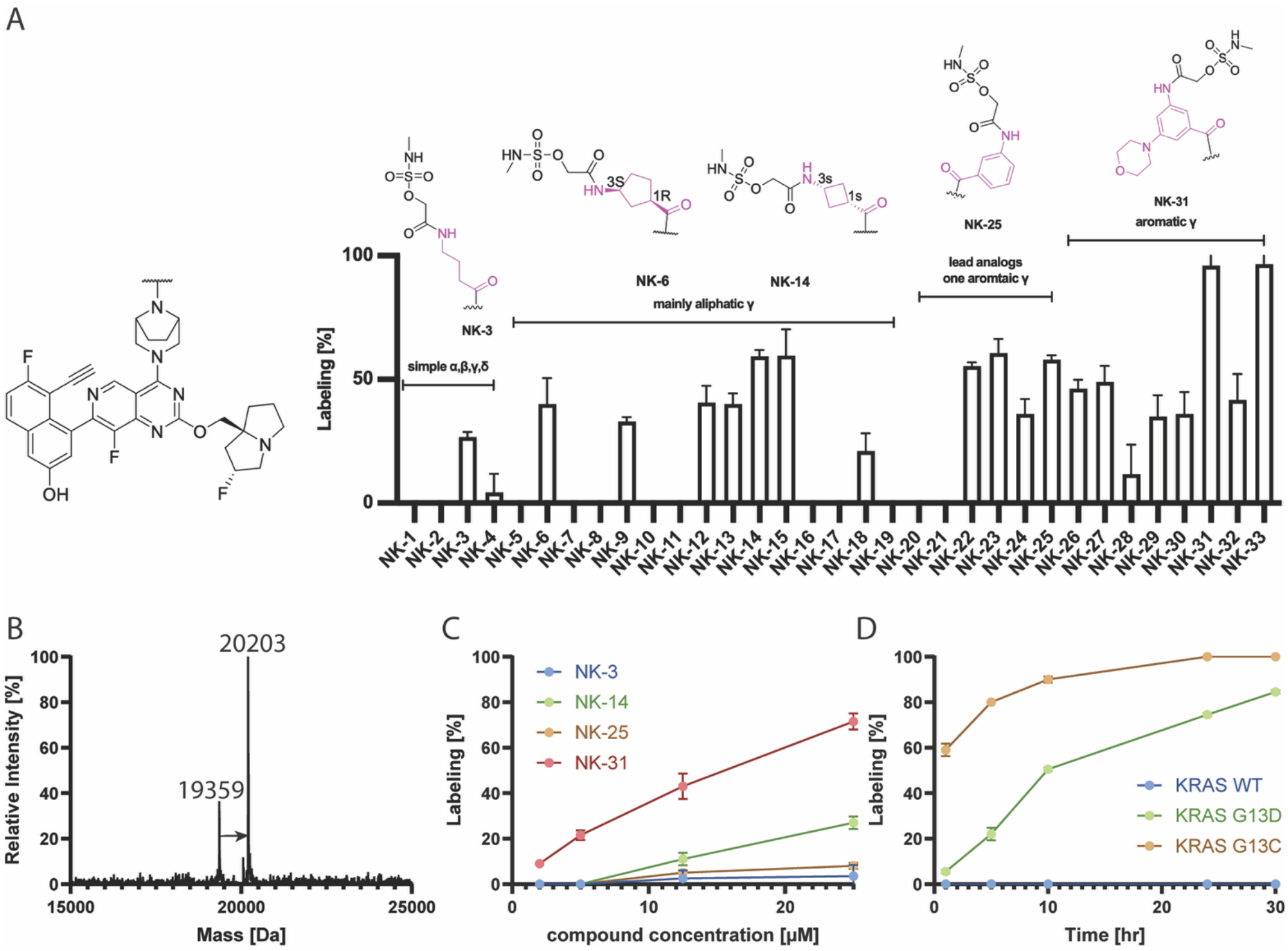
Linker optimization leads to a covalent sulfamate acetamide binder of K-Ras^G13D^. (A) Labeling efficiency of all synthesized compounds. K-Ras^G13D^ (1 µM) was incubated with each compound (25 µM) at 37 °C for 18 h. Each bar represents the mean of three replicates, with error bars indicating SD. The 33 synthesized compounds are grouped into four batches. The linker type(s) and the compound(s) selected for further optimization at each stage are indicated above each group. (B) Mass shift of K-Ras^G13D^·GDP (10 µM) following incubation with NK-31 (25 µM) for 24 h at room temperature. (C) Dose-response comparison of the four lead compounds selected from each optimization round. K-Ras^G13D^ (10 µM) was incubated with increasing concentrations of each compound for 24 h at room temperature. Each data point represents the mean ± SD of two replicates. (D) Time-dependent labeling of K-Ras G13D, G13C, and WT by the lead compound NK-31. Proteins (10 µM) were incubated with NK-31 (25 µM) at room temperature for the indicated times. Each data point represents the mean ± SD of two replicates. All labeling experiments were performed in a 25 mM HEPES buffer containing 150 mM NaCl, pH 7.5.

We expanded the γ-linkers series by synthesizing fourteen structurally diverse γ-amino acid derivatives (Figure S13B) as well as one conformationally constrained δ-amino acid linker (NK-18). These compounds differed in stereochemistry, rigidity, and overall geometry, allowing systematic evaluation of linker architecture. Labeling efficiencies varied across the series, demonstrating that covalent engagement depends not only on linker length but also on three-dimensional orientation and geometry. For example, while NK-6 produced detectable labeling of K-Ras^G13D^, neither its enantiomer NK-7 nor its diastereomer NK-8, showed any labeling activity, highlighting the importance of optimal stereochemistry and geometry for covalent bond formation (Figure 5A).

We further explored analogs of NK-6 and NK-14 (Figure S13C). Although NK-15 showed comparable labeling efficiency at 37 °C after 18 h (Figure 5A), NK-14 exhibited more efficient labeling at room temperature (Figure S14) and was therefore prioritized.

In addition, we attempted to use AlphaFold3^42^ to discover and prioritize additional possible linkers. We filtered commercially available amino acids (Enamine amino acid building block catalogue, October 2025 release) for compounds containing both a free amine and a free carboxylic acid group to obtain a set of 7,846 amino acids. These were modeled covalently^43^ attached through an acetamide to Asp13 on one end and to the MRTX1133 scaffold on the other (modeling the covalent adduct resulting from a sulfamate acetamide binding). We ranked the models based on the minimum predicted aligned error (mPAE) between the linker atoms and the K-Ras chain, identifying 54 linkers with an mPAE below 1.0 Å (Figure S15). Among these compounds, 26 amino acids (48%) exhibited an aryl with a 1,3 relative positioning between the amine and carboxylic acid groups. These included 18 benzene derivatives, 5 pyridine derivatives, 2 pyrimidine derivatives, and 1 thiophene derivative, all preserving the same relative arrangement of the two functional groups of the linker (Figure S15). We therefore included the simplest amino acid representing this structural pattern (NK-25) in the next round (Figure S13C).

Neither NK-6 nor NK-14 analogues show significant improvements (Figure 5A). The aromatic AlphaFold3 predicted, NK-25 also exhibited labeling activity comparable to that of NK-14, but had a range of available derivatives for testing, therefore we attempted a final optimization round around NK-25.

We prepared an additional series of aromatic γ-amino acid linkers bearing different substituents on the benzene ring (Figure S13D), prioritizing commercially affordable and synthetically accessible building blocks. Only two linkers from the top 54 AlphaFold3 predictions were selected for this series: the 4th-ranked linker (mPAE = 0.89 Å) was incorporated to afford NK-33, and the 13th-ranked linker (mPAE = 0.92 Å) was incorporated to afford NK-31. Notably, NK-31 and NK-33 emerged as the two most potent compounds of the entire campaign. Both compounds have a single substituent in the *meta* position relative to both amine and carboxylic acid of the linker, suggesting that this substitution pattern promotes binding. While NK-31 and NK-33 both reached nearly complete labeling after incubation of 18 h at 37°C (Figure 5A), NK-31 displayed faster activity at room temperature (Figure S14), and was therefore selected for further characterization.

### Characterization and Selectivity of NK-31 Covalent Labeling

Mass spectrometry analysis confirmed covalent modification of K-Ras^G13D^ by NK-31. The observed mass increase (Δm = 844 Da) matched the expected mass shift for covalent labeling by this compound, consistent with the proposed reaction mechanism involving the loss of SO₃ and methylamine (Figure 5B).

Dose-response experiments further confirmed that NK-31 exhibited greater potency than the earlier compounds in the series, producing dose-dependent labeling of K-Ras^G13D^ (Figure 5C). Increasing the compounds’ concentration above 25 μM did not further improve labeling, which may reflect reduced compound solubility at higher concentrations (Figure S16).

A time-course experiment demonstrated that K-Ras^G13D^ labeling by NK-31 increased progressively over time, consistent with the expected behavior of a covalent inhibitor, whereas no detectable labeling was observed for WT K-Ras under identical conditions. As expected, K-Ras^G13C^ was labeled faster by NK-31 under the same conditions, probably due to the higher intrinsic nucleophilicity of cysteine compared to aspartic acid (Figure 5D).

### Structural Characterization of the K-Ras^G13D^-NK-31 Covalent Complex

We determined the crystal structure of NK-31 in complex with K-Ras^G13D^·GDP to characterize the binding mode of the compound and the structural basis for covalent targeting of Asp13 (PDB ID: 34JA; Figures 6 and S17, Table S1). To our knowledge this is the first structure of a covalent binder of K-Ras^G13D^.

**Figure 6.**
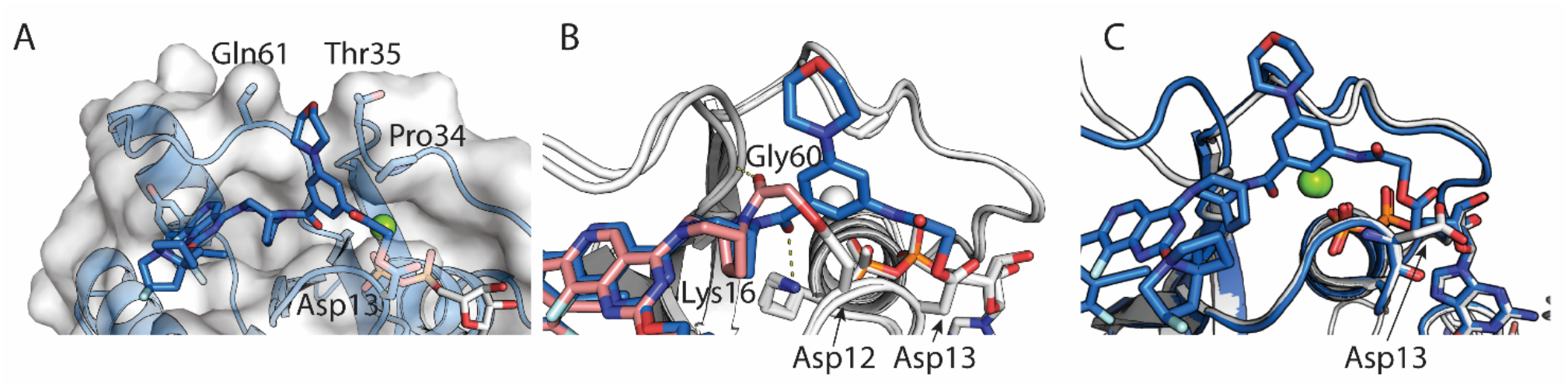
Crystal structure of NK-31 in complex with K-Ras^G13D^·GDP. (A) The morpholine moiety occupies the subpocket defined by Gln61, Thr35, and Pro34. (B) Overlay of the NK-31-bound K-Ras^G13D^ structure (blue) with the DR-2-bound K-Ras^G12D^ structure (salmon). (C) Overlay of the NK-31-bound K-Ras^G13D^ structure (blue) with the previously reported K-Ras^G13D^·GDP structure (PDB ID: 4TQA; white), highlighting Asp13 in both structures.

The substituted γ-aromatic linker extends from the MRTX1133 scaffold toward the mutant Asp13 residue, positioning the electrophilic warhead in a geometry that enables covalent bond formation while orienting the morpholine moiety into an adjacent sub-pocket of K-Ras (Figure 6A). This sub-pocket is bordered by Gln61, Thr35, and Pro34.

An overlay of the crystal structures of NK-31 bound to K-Ras^G13D^·GDP and DR-2 bound to K-Ras^G12D^·GDP is shown in Figure 6B. The shared MRTX1133-derived scaffold adopts a similar position and orientation within the switch-II pocket in both structures (backbone-aligned RMSD over common scaffold of 0.74 Å). In contrast, the linker geometries diverge outside the conserved scaffold, positioning the respective covalent warheads toward Asp13 in K-Ras^G13D^ and Asp12 in K-Ras^G12D^.

The newly introduced carbonyl oxygen adjacent to the amine of the MRTX1133 scaffold forms a hydrogen bond with the side chain of Lys16. While the lysine adopts the same conformation as in the K-Ras^G12D^-DR-2 complex, the amide bond of DR-2 is rotated by 53.1 Deg to form a hydrogen bond with the nitrogen backbone of Gly60 instead (Figure 6B). In addition, structural alignment of the NK-31–K-Ras^G13D^ complex with the previously reported MRTX1133–K-Ras^G12D^ structure (PDB ID: 7RPZ) yielded a backbone RMSD of 0.5 Å over the common scaffold.

An overlay of the crystal structure of NK-31-bound K-Ras^G13D^·GDP with the previously reported K-Ras^G13D^·GDP structure (PDB ID: 4TQA)^44^ is shown in Figure 6C. The Asp13 side chain undergoes a substantial rotameric reorientation upon NK-31 binding, with its N–Cα–Cβ–Cγ (χ_1_) dihedral angle shifting from −148.7° in the unbound structure (PDB ID: 4TQA) to −64.6° in the NK-31-bound structure (Δχ_1_ = 84.1°). This reorientation positions the Asp13 side chain in a geometry compatible with covalent bond formation with NK-31. An alternative conformation of K-Ras^G13D^·GDP has also been previously reported (PDB ID: 6E6G^19^; Figure S18).

## Discussion

After decades of failure to drug K-Ras, covalent inhibitors unlocked it as a druggable target. These efforts however, were largely focused on the highly nucleophilic G12C mutant. A much larger patient population harbours the G12D and G13D mutations, that are more challenging for covalent targeting.

Here, we introduce sulfamate acetamides as a distinct electrophilic strategy for covalent targeting of oncogenic K-Ras mutants bearing aspartate substitutions. Despite showing no intrinsic reactivity toward model Asp and Glu nucleophiles (Figures S2, S3, respectively), sulfamate acetamides efficiently modify mutant Asp12 when installed on the high-affinity MRTX1133 scaffold. DR-2 combined low intrinsic reactivity with efficient covalent labeling of K-Ras^G12D^, and crystallography directly established formation of the proposed ester linkage to Asp12 (Figure 3). These observations highlight the fact that the covalent bond formation here is driven predominantly by molecular recognition and productive positioning rather than by high intrinsic electrophile reactivity.

Several chemical solutions for covalently targeting Asp12 of K-Ras^G12D^ have recently emerged. The malolactone approach^35^ demonstrated that carefully tuned strain and stereoelectronic geometry can provide efficient modification of both GDP- and GTP-bound K-Ras^G12D^ and translate into potent cellular and in vivo activity. Oxirane electrophiles^36^, can also react with both G12D and the G12C mutant, as we observed for DR-2 (Figure 1D). More recently, diazoacetamide electrophiles have provided a mechanistically distinct solution with remarkable chemoselectivity for carboxylates: reported compounds covalently modify G12D while sparing G12C and can produce potent, mutant-dependent cellular activity^37,38^. Finally, Carbodiimide-based warheads have also demonstrated covalent targeting of Asp12 in K-Ras^G12D^, with selected compounds showing preferential cellular labeling of G12D over G12C^39^. Together, these studies illustrate that Asp12 can be addressed through substantially different reaction mechanisms, each providing a different balance of intrinsic reactivity, residue selectivity, stability, and cellular activity.

Sulfamate acetamides add another chemical solution to this emerging repertoire. Their distinguishing feature is the combination of low background reactivity and tunable electrophilicity, that can be modulated by the substitution at the sulfamate nitrogen, providing a straightforward handle for tuning the warhead (Figure 1A; S1). The observation that DR-2 also modifies K-Ras^G12C^, but not WT, G12S, G13D or G13C further emphasizes that reactivity alone does not determine covalent engagement. Another differentiating feature of sulfamate acetamides is their potential for target driven cargo release^40^, or site-specific labeling concurrent with guiding ligand release. While we haven’t demonstrated functional cargo release in the current work, our previous examples should transfer seamlessly to K-Ras, potentially allowing the release of a fluorophore or toxin as a function of the mutation^45–47^.

The extension of this chemistry from G12D to G13D further illustrates the geometrical dependency of sulfamate acetamides. Asp13 is more distant from the Switch-II pocket, and DR-2 itself did not modify either G13D or G13C. Introducing a linker between the MRTX1133 recognition element and the sulfamate acetamide enabled covalent engagement of Asp13, with relatively small changes in linker geometry and stereochemistry producing large differences in labeling efficiency (Figure 5A). Optimization ultimately yielded NK-31, which quantitatively modified recombinant K-Ras^G13D^ under the tested conditions. The NK-31 co-crystal structure provides a structural explanation for this strong geometry dependence: the MRTX1133-derived scaffold preserves its binding mode in the Switch-II pocket, whereas the linker projects the electrophile toward Asp13 and simultaneously accesses an adjacent pocket bordered by Gln61, Thr35 and Pro34. Covalent engagement also requires a substantial reorientation of the Asp13 side chain (Figure 6C). To our knowledge, NK-31 provides the first structurally characterized small molecule covalently targeting Asp13 of K-Ras^G13D^.

An important limitation of the present compounds is their modest cellular potency, particularly against K-Ras^G12D^. DR-2 inhibited AsPC-1 cell viability with an EC50 of approximately 7 µM, compared with approximately 90 nM for MRTX1133, despite efficient covalent modification of recombinant K-Ras^G12D^. This gap between biochemical labeling and cellular activity contrasts with the substantially higher cellular potencies achieved with optimized malolactone and diazo G12D inhibitors and indicates that efficient covalent chemistry alone is insufficient to generate a potent cellular inhibitor. The origin of this limitation remains to be established and could reflect suboptimal cellular exposure, the relatively slow kinetics of Asp12 modification, physicochemical properties introduced by the sulfamate-acetamide appendage, or, very likely, reduced noncovalent affinity relative to MRTX1133 due to the loss of salt bridge with the mutant aspartate residue upon warhead attachment. Improving cellular exposure and accelerating productive Asp labeling while preserving the low intrinsic reactivity of the sulfamate electrophile will be necessary to determine the therapeutic potential of this chemistry. NK-31 should likewise be regarded primarily as a proof of concept for covalent engagement of G13D.

Overall, these findings expand the chemical repertoire available for targeting weakly nucleophilic carboxylate residues. The structures of the DR-2/K-Ras^G12D^ and NK-31/K-Ras^G13D^ complexes further show that a common recognition scaffold and electrophile can be adapted to different mutant aspartates primarily through control of linker geometry. While substantial optimization will be required to translate this biochemical reactivity into potent cellular activity, the ability to covalently engage both Asp12 and the more distal Asp13 suggests that sulfamate acetamides may provide a useful platform for expanding targeted covalent chemistry to acidic residues that remain difficult to address with conventional electrophiles.

## Methods

### Compound synthesis and characterization

Compound DR-1 was synthesized by reaction of MRTX1133-amine with 2-chloroacetic anhydride to introduce a chloroacetamide warhead onto the MRTX1133 scaffold. The sulfamate acetamide derivatives DR-2-DR-4 were synthesized from the common precursor pre-1, which was prepared by amide coupling of MRTX1133-amine with glycolic acid. Subsequent reaction of pre-1 with methyl, isopropyl, or phenyl sulfamoyl chloride afforded DR-2, DR-3, and DR-4, respectively. DR-5 was prepared by reacting the bis-labeled pre-1 with methanesulfonyl chloride, followed by hydrolysis.

Compounds NK-1-NK-33 were synthesized using a similar synthetic strategy. MRTX1133-amine was first coupled to the carboxylic acid of the corresponding amino acid linker, followed by Boc deprotection to afford the free amine. A second amide coupling with glycolic acid afforded the corresponding linker-containing analogue of pre-1. Finally, reaction with methyl sulfamoyl chloride yielded the desired sulfamate acetamide derivatives.

Detailed synthetic procedures and characterization data for all compounds are provided in the Supporting Information.

### Recombinant K-Ras expression and purification

K-Ras encoding the mutation G12C was cloned into pET28 vector, generating His6 tag-K-RAS^G12C^. Culture of BL21(DE3) bacteria was induced with 400 µM IPTG and grown at 16 °C overnight. The bacteria were harvested and lysed by sonication in lysis buffer (20 mM Tris, pH 8, 500 mM NaCl, 20 mM imidazole) containing 0.1 mg/ml lysozyme and protease inhibitor cocktail. After clarification by centrifugation (20,000 rpm for 20 min), the lysate was filtered and loaded on a 5 ml HisTrap HP column (Cytiva). The column was washed with 25 ml of lysis buffer. Another wash with 25 ml of lysis buffer (90%) + lysis buffer that has a higher concentration of imidazole-500 mM imidazole (10%). The protein was eluted using lysis buffer + 500 mM imidazole and digested with TEV (1:50 molar ratio) and 5 mM EDTA, overnight at 4 °C, while dialyzing against the lysis buffer with the lower concentration of imidazole (20 mM) and 5 mM of EDTA. The next day, 2.5 mM MgCl2 and 2 mM GDP were added to the sample. The dialyzed sample was passed through the HisTrap HP column again to remove the cleaved His-TEV segment. The solution was concentrated and injected into a Hiload Superdex 75 column equilibrated with 20 mM Tris, pH = 8, 300 mM NaCl (also the storage buffer). Fractions containing pure K-Ras^G12C^ were pooled and frozen (−80 °C) in aliquots. The same method was used for K-Ras G12D, G13D, G13C, G12S, and WT.

### Nucleotide exchange of K-Ras^G12D^

K-Ras^G12D^·GDP (52 µM; 50 µL) was subjected to nucleotide exchange with GppNHp in Tris 20 mM buffer (pH 8.0) containing 100 mM NaCl and 10 mM MgCl₂. Following the same protocol as Zhang et al.^27^, the protein sample was first passed through a Bio-Spin desalting column (Bio-Rad) equilibrated with the same buffer. 1 µL of Quick Calf Intestinal Phosphatase (Quick CIP; New England Biolabs, M0525S) was then added, followed by GppNHp (200 µM). The reaction mixture was incubated for 2 h at room temperature, followed by 10 min at 37 °C. Following incubation, the sample was passed through a Bio-Spin desalting column (Bio-Rad) equilibrated with HEPES buffer (25mM HEPES, 150mM NaCl, pH 7.5) prior to the covalent labeling experiment.

Formation of the GppNHp-bound state was assessed using RMC-9805 (Ambeed, Inc.), a covalent inhibitor selective for the active K-Ras^G12D^(ON) state^34^. GppNHp-loaded K-Ras^G12D^ (1 µM) was incubated with cyclophilin A (1 µM) and RMC-9805 (50 µM) at room temperature. Complete labeling of the GppNHp-loaded protein, as monitored by LC-MS, was achieved after 16 h of incubation, confirming that the protein was bound to the desired nucleotide.

### Intact-protein LC-MS covalent labeling assays

Proteins were thawed on ice and centrifuged for 10 min at 4 °C at maximum speed in a benchtop centrifuge. Protein concentrations were determined by measuring absorbance at 280 nm (A₂₈₀) using a NanoDrop spectrophotometer. Three measurements were performed for each sample, and the average concentration was used for subsequent experiments.

Covalent labeling reactions were performed in HEPES buffer (pH 7.5) containing 150 mM NaCl. HEPES concentration (25 or 50 mM), protein and compound concentrations, incubation times, and temperatures for individual experiments are specified in the corresponding figure legends. Proteins were first diluted in buffer to the desired concentration, followed by addition of the compounds from DMSO stock solutions to achieve the desired final compound concentrations. Reactions were performed in a final volume of 50 µL with a final DMSO concentration of 1%.

For time-dependent labeling experiments, samples were quenched at the indicated time points by addition of 10 µL of a solution containing 80% acetonitrile (ACN) and 1% trifluoroacetic acid (TFA), followed by LC-MS analysis. Raw mass spectra were deconvoluted at 1 Da resolution using a mass deconvolution window of 15,000-30,000 Da. Covalent labeling was quantified from the deconvoluted spectra as the intensity of the labeled protein peak relative to the combined intensities of the labeled and unlabeled protein peaks and expressed as a percentage.

### LC-MS measurements

LC-MS runs were performed on a Waters ACQUITY UPLC class H instrument in positive ion mode using electrospray ionization. UPLC separation for small molecules used a C18-CSH column (1.7 μm, 2.1 mm × 100 mm). The column was held at 40 °C, and the autosampler at 10 °C. Mobile phase A was 0.1% formic acid in water, mobile phase B was 0.1% formic acid in acetonitrile, and the run flow was 0.3 mL/min. The first gradient used (10 min run) was 99% A for 2 min, increasing linearly to 95% B for 5 min, holding at 95% B for 1 min, changing to 1% B in 1 min, and holding at 1% B for 1 min. The second gradient used (5 min run, for HPLC fractions) was 99% A for 0.3 min, increasing linearly to 95% B for 2.3 min, holding at 95% B for 1.2 min, changing to 1% B in 0.1 min, and holding at 1% B for 1.1 min. UPLC separation for proteins used a C4 column (300 Å, 1.7 μm, 2.1 mm × 100 mm). The column was held at 40 °C, and the autosampler at 10 °C. Mobile phase A was 0.1% formic acid in water, mobile phase B was 0.1% formic acid in acetonitrile, and the run flow was 0.4 mL/min. The first gradient used (6 min run) was 1% B for 2 min, increasing linearly to 80% B in 2.5 min, holding at 80% B for 0.5 min, changing to 1% B in 0.2 min, and holding at 1% B for 0.8 min. The second gradient used (3.3 min run) was 1% B for 0.2 min, increasing linearly to 95% B in 1.6 min, holding at 95% B for 0.4 min, changing to 1% B in 0.1 min and holding at 1% for 1 min. The mass data were collected on a Waters SQD2 detector with an m/z range of 2− 3071.98 at a range of m/z of 600-1900 Da for proteins measurements and 80-2500 Da for small molecules measurements.

### Preparation and crystallization of the K-Ras^G12D^·GDP-DR-2 complex

K-Ras^G12D^·GDP was diluted to 20 µM in HEPES 20 mM, pH = 7.5, 50 mM NaCl, and incubated with 50 µM of molecule (DR-2) overnight at room temperature. LC-MS after overnight incubation indicated full labeling. The complex was concentrated using a 5000 MWCO membrane and got to OD280 of 12.5.

Screening for crystallography conditions was done using the Hampton Peg-Ion HT screen, using a 96 well plate in the sitting drop method. Drops containing 100 nL of protein solution and either 50, 100 or 150 nL of well solution were prepared and incubated at 20℃.

After 6 weeks a large crystal appeared in well D10 (8% tascimate pH = 4, 20% PEG 3350). The crystal was soaked in cryo solution (well solution + 25% glycerol) and measured.

### Preparation and crystallization of the K-Ras^G13D^·GDP–NK-31 complex

K-Ras^G13D^·GDP (20 µM) was reacted with NK-31 (50 µM) in 25 mM HEPES, pH 7.5, and 150 mM NaCl, in a total volume of 10 mL. The reaction was incubated at room temperature for 65 h. LC-MS analysis confirmed full labeling of the protein (20-fold dilution for the LC-MS measurement).

The protein was concentrated by centrifugation in 20-min rounds at maximum speed at 4 °C using a 4-mL Amicon filter unit (MWCO 3 kDa). After each round, an additional amount of the reaction mixture was added. At the end, the reaction tube was washed with the labeling buffer, and the wash was transferred to the Amicon filter unit. The protein was concentrated to a volume of approximately 150 µL.

The solution was then transferred to an Eppendorf tube and centrifuged for 5 min at maximum speed at 4 °C. The supernatant was transferred to a clean Eppendorf tube. An additional 100 µL of dialysis buffer (20 mM HEPES, pH 7.5, and 50 mM NaCl) was added to the Amicon filter unit to wash the membrane. The solution was then transferred to the first Eppendorf tube and centrifuged again, and the resulting supernatant was combined with the previously collected supernatant.

The combined solution was dialyzed using an 800-µL GEBAPlex tube against 20 mM HEPES, pH 7.5, and 50 mM NaCl. Dialysis was performed overnight at 4 °C, with a single buffer exchange after 3 h.

The following day, the protein was further concentrated using a 0.5-mL Amicon filter unit (MWCO 3 kDa), prewashed with the dialysis buffer, until a volume of approximately 50 µL was reached. The solution was transferred to a clean Eppendorf tube, and the absorbance at 280 nm was measured using buffer from the dialysis vessel as the blank. OD280 was 32.107.

Screening for crystallization conditions was performed using the Hampton PEG/Ion HT screen in a 96-well plate using the sitting-drop method. Drops containing 100 nL of protein solution and 100 nL of well solution were prepared using a Mosquito liquid-handling system and incubated at 20 °C.

After 6 days, a few large crystals appeared in well D7 (0.2 M ammonium phosphate monobasic, pH 4.6, and 20% w/v PEG 3350). The crystal was soaked in cryo solution (well solution supplemented with 25% glycerol) and used for X-ray diffraction data collection.

### X-ray Data Collection and Structure Determination

X-ray diffraction data for the K-Ras complexes were collected at 100 K using an in-house Rigaku XtaLAB Synergy system equipped with a liquid-metal-jet X-ray source and a HyPix-Arc 150° detector. Data were collected to resolutions of 1.7 Å for K-Ras^G13D^–NK-31 and 1.6 Å for K-Ras^G12D^–DR-2. Both complexes crystallized in space group *P*2₁2₁2₁, with one protein molecule in the asymmetric unit. Both structures were determined by molecular replacement using a previously determined K-Ras structure (PDB ID 30YF) as the search model. The models were subjected to iterative cycles of manual rebuilding in Coot^48^ and refinement using PHENIX^49^. The stereochemical quality of the final models was evaluated using MolProbity^50^. Data-collection and refinement statistics for both complexes are presented in Table S1. The atomic coordinates and structure factors for the K-Ras^G13D^–NK-31 and K-Ras^G12D^–DR-2 complexes have been deposited in the Protein Data Bank under accession codes 34JA and 34IW, respectively.

### Viability Assay

Cell viability was measured using the CellTiter Blue Assay (Promega, G8080). AsPC-1 and H358 cells were seeded in 96-well plates (3,000 cells/ well) and incubated overnight before treatment. Cells were treated with the indicated compounds at a range of concentrations for 72 h. Following treatment, CellTiter Blue reagent was added, and the plates were incubated for 1.5 h at 37 degrees in a humidified incubator containing 5% CO2. Fluorescence (Ex/Em 560/590 nm) was measured using a Spark microplate reader (Tecan). Cell viability was calculated as a percentage relative to DMSO treated control.

### ERK pathway activity

AsPC-1 cells were plated in a 6-well plate (300,000 cells/ well) and treated with the indicated concentrations of DR-2 or MRTX-1133 for 24 h. Cells were harvested, and cell pellets were washed with ice-cold PBS and lysed using RIPA buffer (Sigma-Aldrich, R0278) supplemented with protease inhibitor cocktail (Sigma-Aldrich, P8340) and PhosSTOP phosphatase inhibitor (Roche). Lysates were clarified at 21,000g for 20 min at 4 degrees and protein concentration was determined using BCA Protein Assay (Thermo Fisher Scientific, 23225). Protein lysates (20 micrograms per sample) were resolved by SDS-PAGE using 4-20% Bis-Tris Gel (GeneScript, SurePAGE), proteins were separated by electrophoresis and were then transferred to a nitrocellulose membrane (Bio-Rad, 1704158) using Trans-Blot turbo system (Bio-Rad). Membranes were blocked with 5% BSA in TBS-T for 1 h at room temperature, washed four times for 5 minutes with TBS-T and incubated with the following primary antibodies: mouse anti phospho-ERK (#9106, cell-signaling, 1:2000, overnight at 4 degrees), rabbit anti ERK (#4695, cell-signaling, 1:1000, overnight at 4 degrees), mouse anti b-actin (#3700, cell-signaling, 1:1000, 1 h at room-temperature). Membranes were washed four times for 5 minutes with TBS-T and incubated with the corresponding HRP-linked secondary antibody (Mouse #7076 /Rabbit #7074, cell-signaling) for 1 hour at room-temperature. HRP activity was detected using SuperSignal West Pico PLUS (Thermo Fisher Scientific, 34580). Membranes were stripped using Restore Western Blot Stripping Buffer (Thermo Fisher Scientific, 21059) after detection with each primary antibody and subsequently reprobed with the next antibody.

### AlphaFold3 modeling

#### Setup

The AF3 data pipeline was run once, using default settings, on the K-Ras^G13D^ sequence obtained from PDB 6E6G. The resulting multiple sequence alignment (MSA) and templates were reused for all ligands, such that predictions differed only in the linker. Each complex comprised K-Ras^G13D^, the candidate linker, MRTX1133, GDP and Mg²**⁺.**

#### Ligand input

Because parts of the warhead are displaced upon covalent binding to the protein, the complexes were modelled as post-reaction covalent adducts, in which the free amine of the linker was converted to an amide containing a carbonyl-linked methylene group that forms a covalent ester bond with the OD2 atom of Asp13, and the carboxyl carbon at the opposite end of the linker forms an amide bond with MRTX1133. Each linker and MRTX1133 were specified as CCD mmCIF blocks and supplied together through the userCCD field of the input JSON.

#### Covalent bonds

Two bonds were specified per complex through bondedAtomPairs: one between a side-chain carboxylate oxygen of Asp13 (OD2) and the electrophilic methylene carbon of the warhead, and one between the secondary amine nitrogen of MRTX1133 and the carboxyl carbon of the linker.

Because CCD atom numbering is generated independently for each molecule and is therefore not consistent across the linker library, linker functionalization sites were identified for each compound by RDKit substructure matching. Free amines, used for warhead attachment, were identified using the SMARTS pattern [NX3;H1,H2;!(*N* − *C* = *O*); !(N-S=O);!(*N* =∗); !([N+])], which matches primary and secondary aliphatic and aniline nitrogens while excluding amides, sulfonamides, imines, and cationic nitrogens. Carboxylic acids, used for conjugation to MRTX1133, were identified using [CX3](=[OX1])[OX2H1]. Only compounds containing exact matches to each pattern were carried forward.

#### Inference

A single seed was used, yielding five samples per complex. The top-ranked prediction by AF3 ranking score was taken forward.

#### Analysis

Linkers were ranked by the linker–protein chain_pair_pae_min, AF3’s minimum predicted aligned error (mPAE) between the two chains; lower values indicate greater confidence in their relative placement. We focused on a set with a linker–protein mPAE below 1.0 Å.

## Acknowledgments

This research was funded by the Israel Cancer Research Fund (PG-25-1465171). Research in the London lab is also funded by the European Research Council (ERC_CoG 101125683) the Israel Science Foundation (1869/24), the Honey and Dr. Barry Sherman Lab, the Moross Integrated Cancer Center, the Goldhirsh-Yellin Foundation and Celia Zwillenberg-Fridman.

