## Supporting Information for "Covalent Modification of Aspartic Acid K-Ras Mutants G12D and G13D Using Sulfamate-Acetamide Electrophiles"

[#] Correspondence: N.L. nir.london@weizmann.ac.il


#### Supporting Information

A. Supplementary Figures

B. Supplementary Methods

C. Crystallographic Data and Refinement Statistics

D. Synthetic Procedures and Analytical Data

E. NMR Spectra

### A. Supplementary Figures

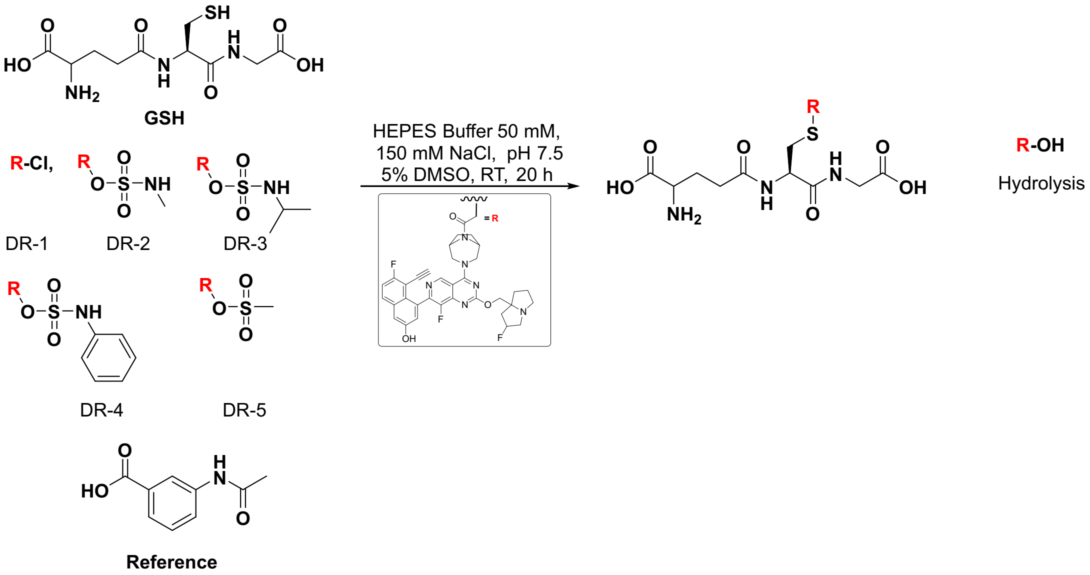


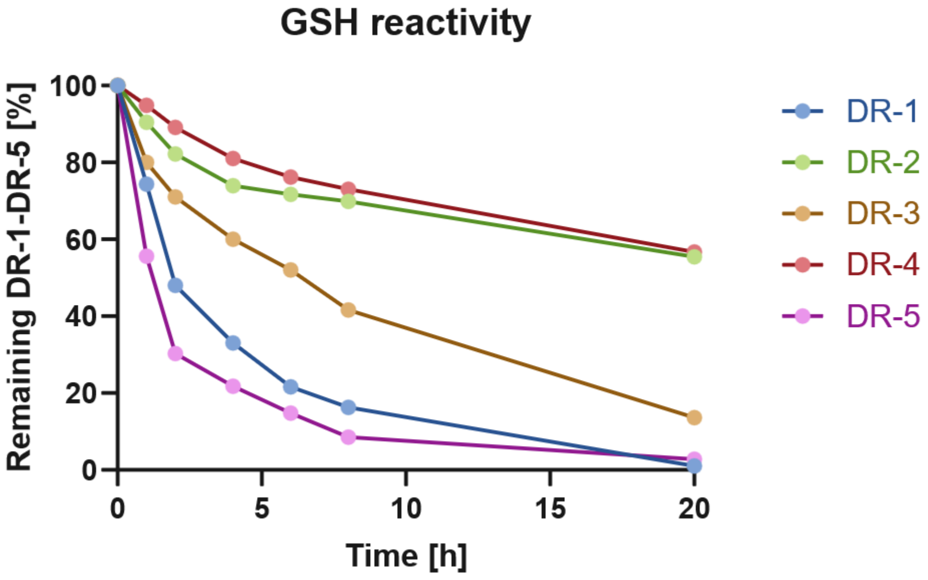


**Figure S1. GSH reactivity of DR-1-DR-5**, presented as the percentage of remaining starting material as a function of time (normalized to a reference compound). The experiment was performed using 5mM GSH, 100µM compound (DR-1-DR-5), 100µM reference compound.

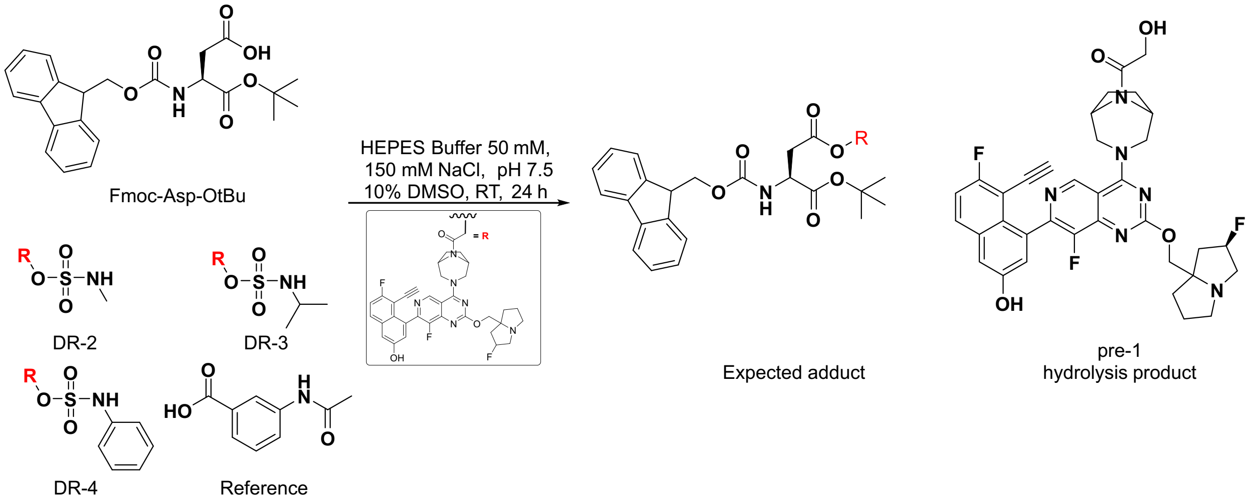


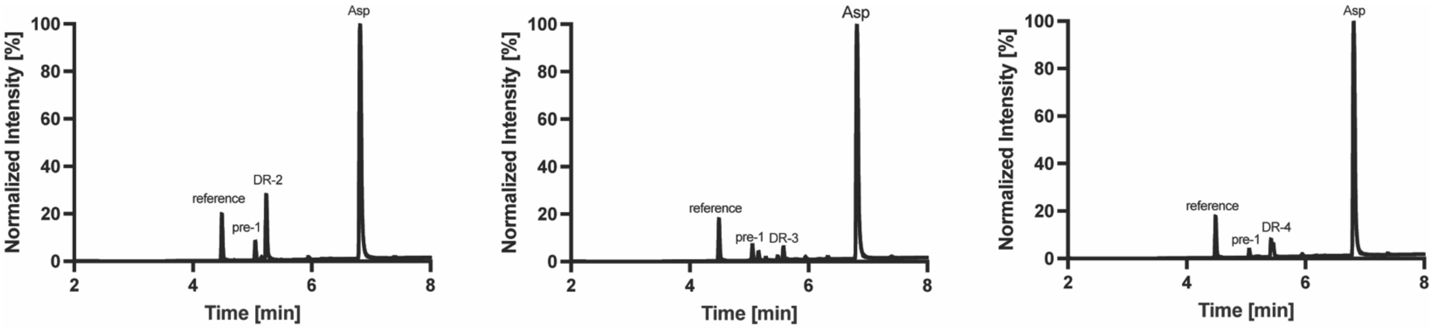


**Figure S2. Aspartate reactivity of DR-2-DR-4.** Total absorbance UV chromatograms (220–480 nm) obtained from LC–MS analysis are shown for each compound. Reactivity was assessed using 5 mM Fmoc-Asp-OtBu, 100 μM of each test compound (DR-2-DR-4), and 100 μM reference compound. No detectable reactivity of DR-2-DR-4 with Fmoc-Asp-OtBu was observed following 24 h incubation at room temperature.

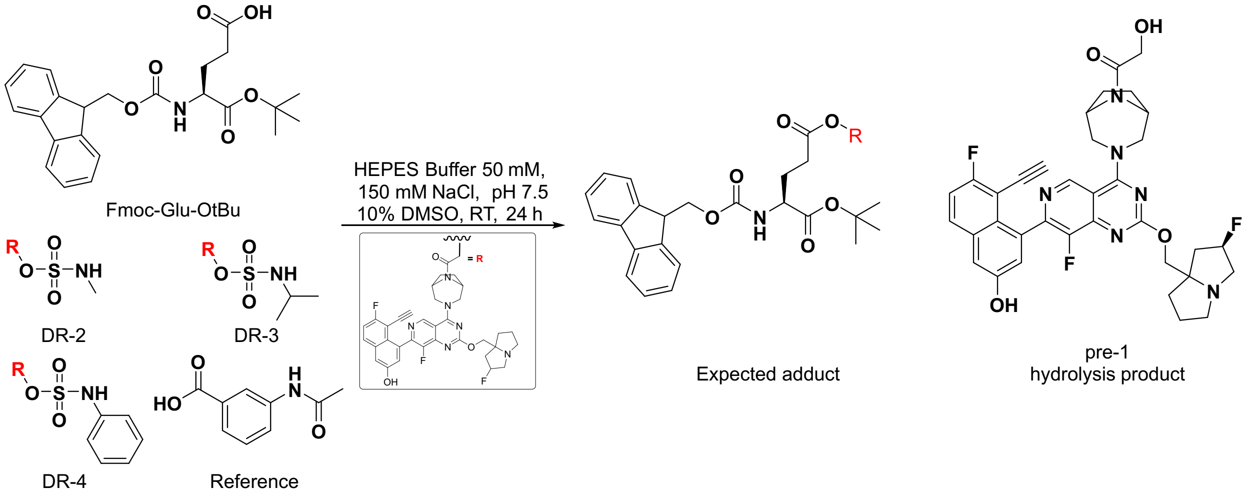


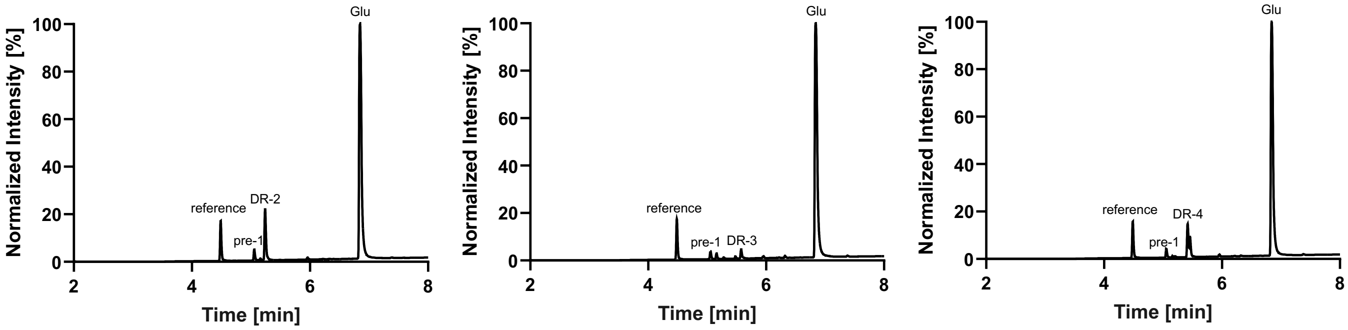


**Figure S3. Glutamate reactivity of DR-2-DR-4.** Total absorbance UV chromatograms (220–480 nm) obtained from LC–MS analysis are shown for each compound. Reactivity was assessed using 5 mM Fmoc-Glu-OtBu, 100 µM of each test compound (DR-2-DR-4), and 100 µM reference compound. No detectable reactivity of DR-2-DR-4 with Fmoc-Glu-OtBu was observed following 24 h incubation at room temperature.

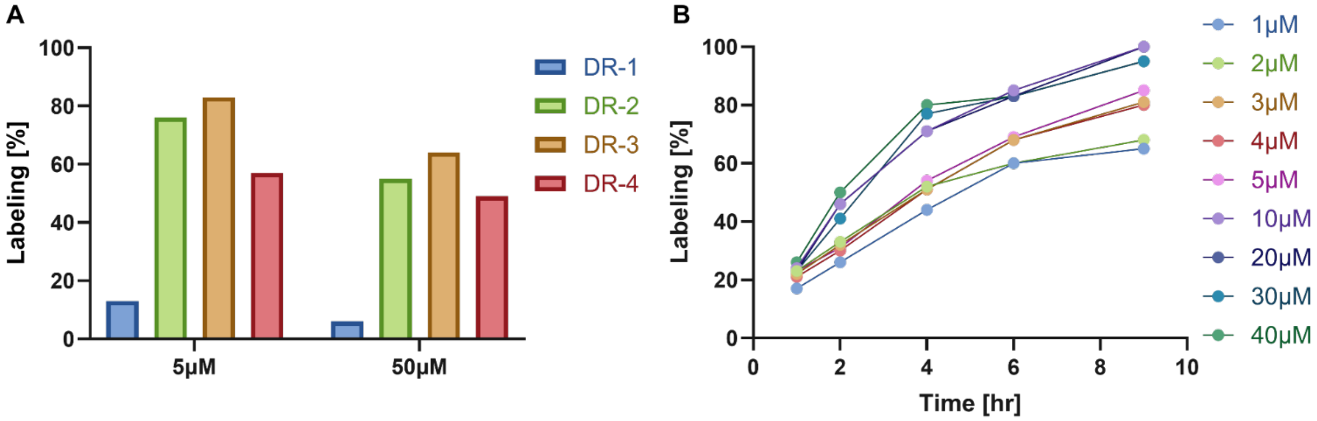


**Figure S4. Concentration-dependent labeling of K-Ras$^{G12D}$•GDP.** (A) Labeling of recombinant K-Ras$^{G12D}$ (1 µM) by DR-1-DR-4 (5 and 50 µM) after 5 h incubation at room temperature. Increasing the compound concentration to 50 µM resulted in reduced labeling efficiency compared with 5 µM. (B) Time- and concentration-dependent labeling of recombinant K-Ras$^{G12D}$ (1 µM) by DR-2 over a concentration range of 1–40 µM. Increasing DR-2 concentration beyond 10 µM did not further improve labeling efficiency.

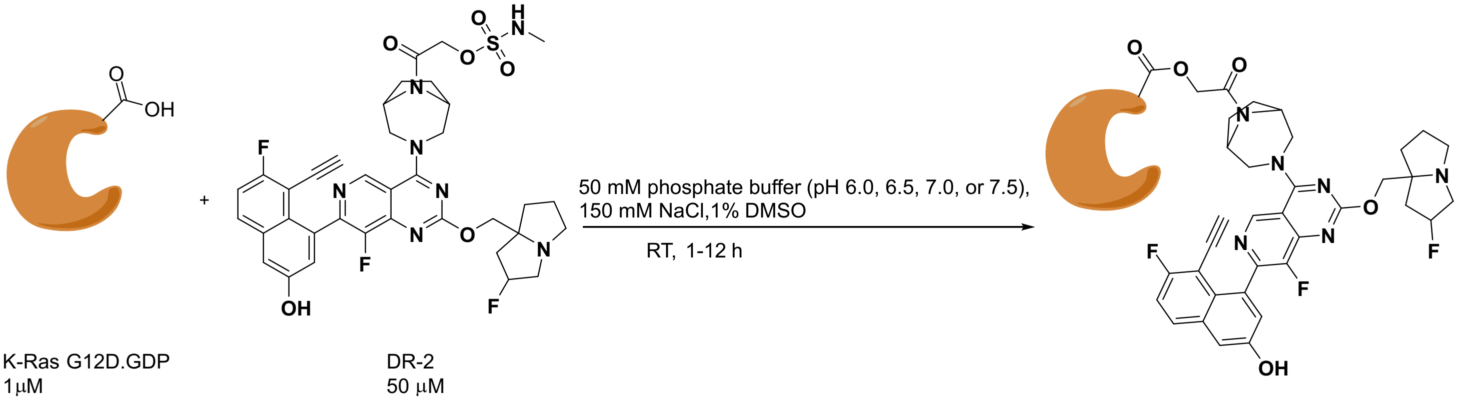


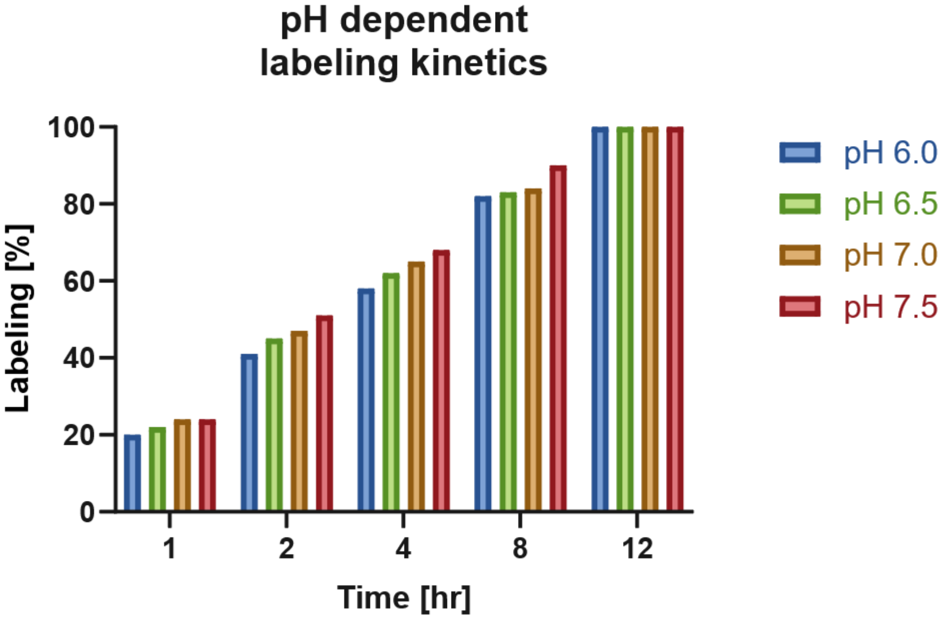


**Figure S5. No effect of pH on the labeling kinetics of K-Ras$^{G12D}$·GDP by DR-2.** Labeling was monitored over 12 h at room temperature across the indicated pH range.

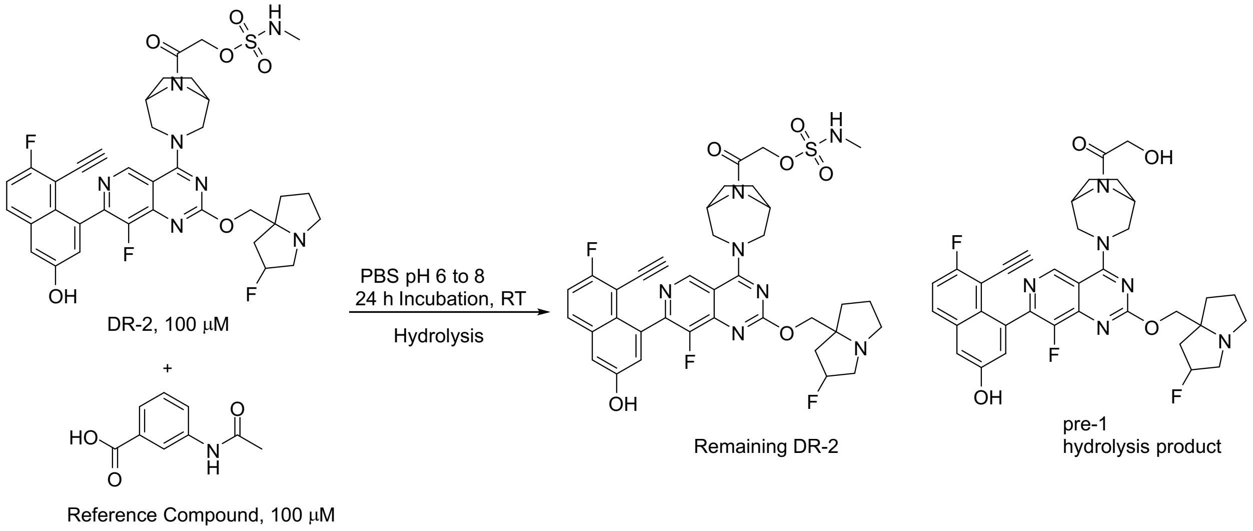


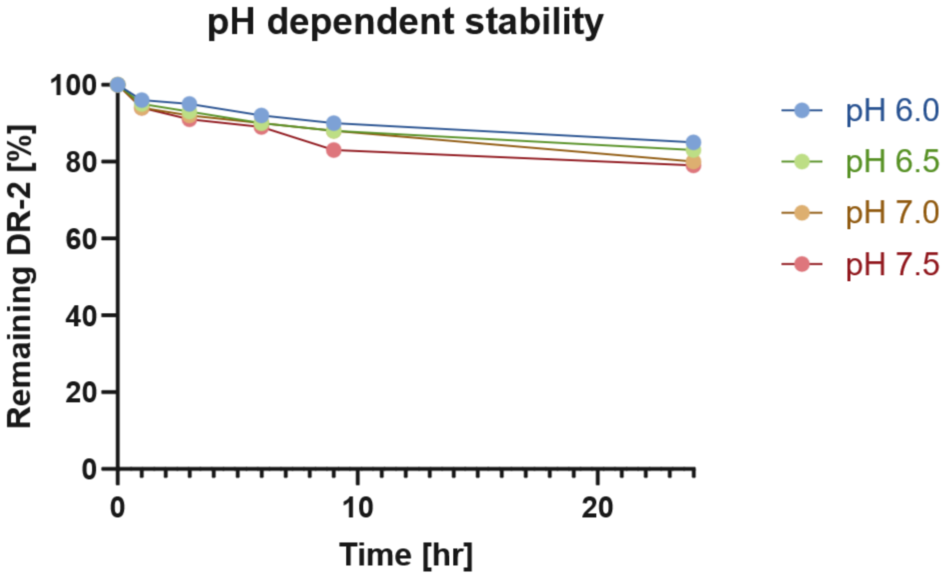


**Figure S6. pH-dependent stability of DR-2.** Stability was determined in PBS over 24 hours at room temperature.

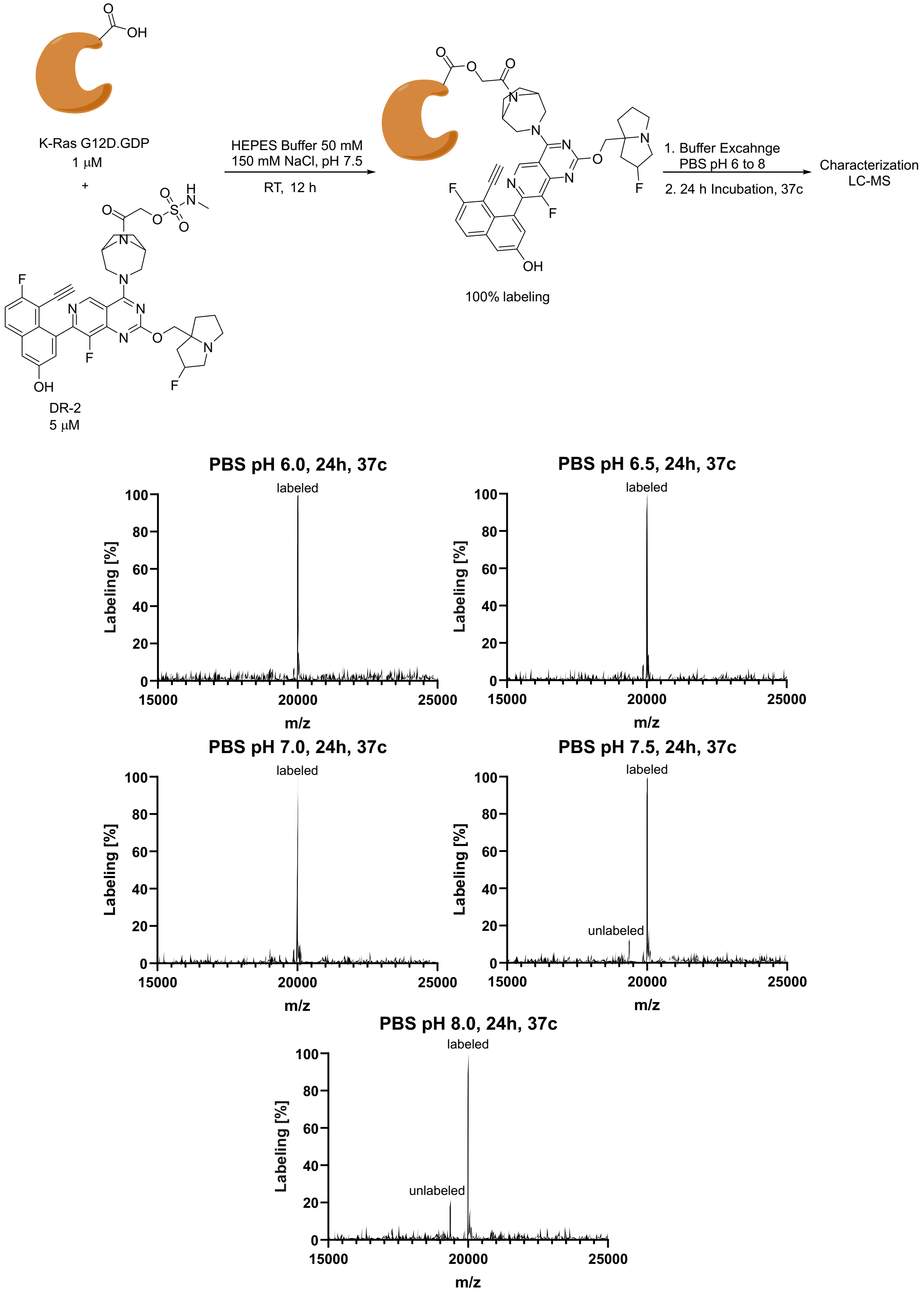


**Figure S7. pH-dependent stability of K-Ras$^{G12D}$- DR-2 covalent adduct.** Stability was determined in PBS over 24 hours at 37℃.

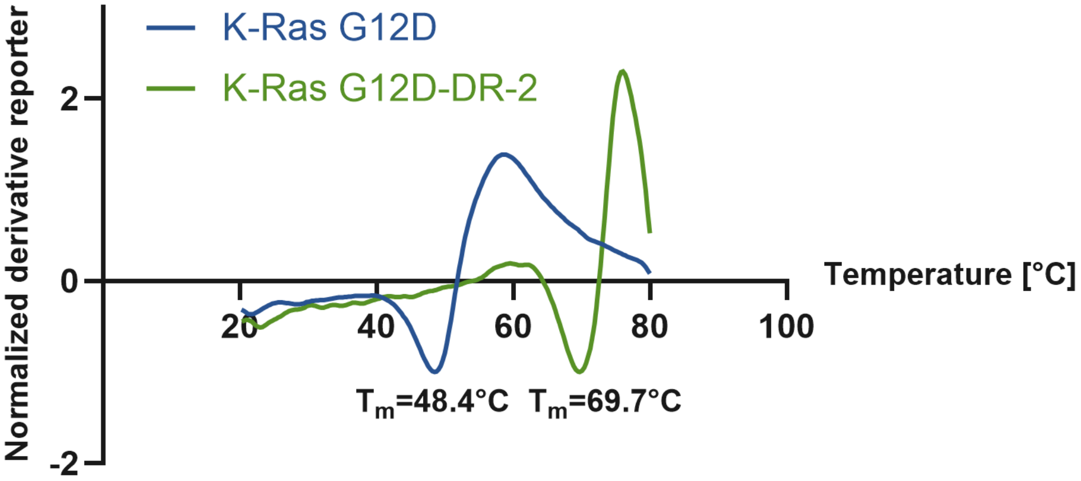


**Figure S8. Thermal stability of the K-Ras$^{G12D}$-DR-2 covalent adduct.** Differential scanning fluorimetry (DSF) analysis of unmodified K-Ras$^{G12D}$ and the K-Ras$^{G12D}$-DR-2 covalent adduct. Melting temperatures ($T_m$) were determined from the minima of the normalized first-derivative curves. The $T_m$ values were 48.4 °C for unmodified K-Ras$^{G12D}$ and 69.7 °C for the K-Ras$^{G12D}$-DR-2 adduct, corresponding to a $\Delta T_m$ of 21.3 °C.

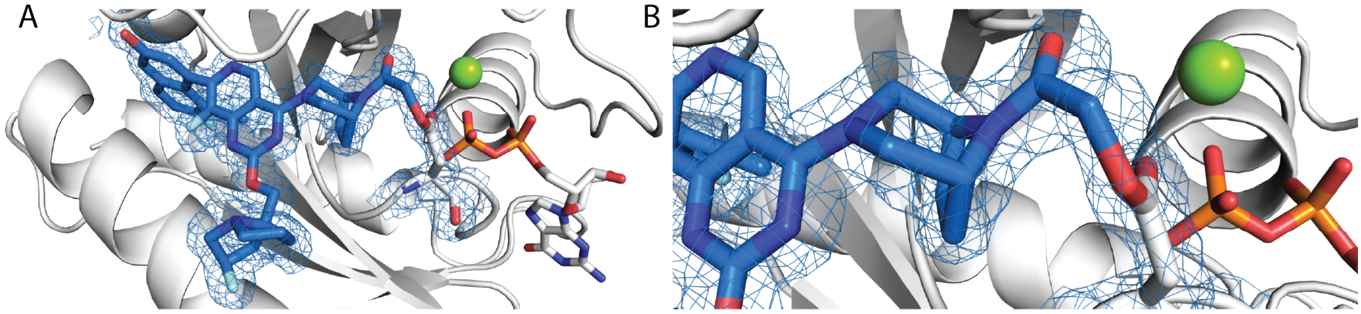


**Figure S9. Crystallographic electron density of the DR-2-K-Ras$^{G12D}$ complex supports covalent bond formation.** (A) Overall view of the ligand-binding site, showing the electron density surrounding DR-2 and Asp12. (B) Enlarged view highlighting the continuous electron density in the region of the covalent bond between DR-2 and Asp12. The 2mFo−DFc electron density map is shown as a blue mesh contoured at 1.0σ in both panels. K-Ras$^{G12D}$ is shown in white, and DR-2 is shown in blue.

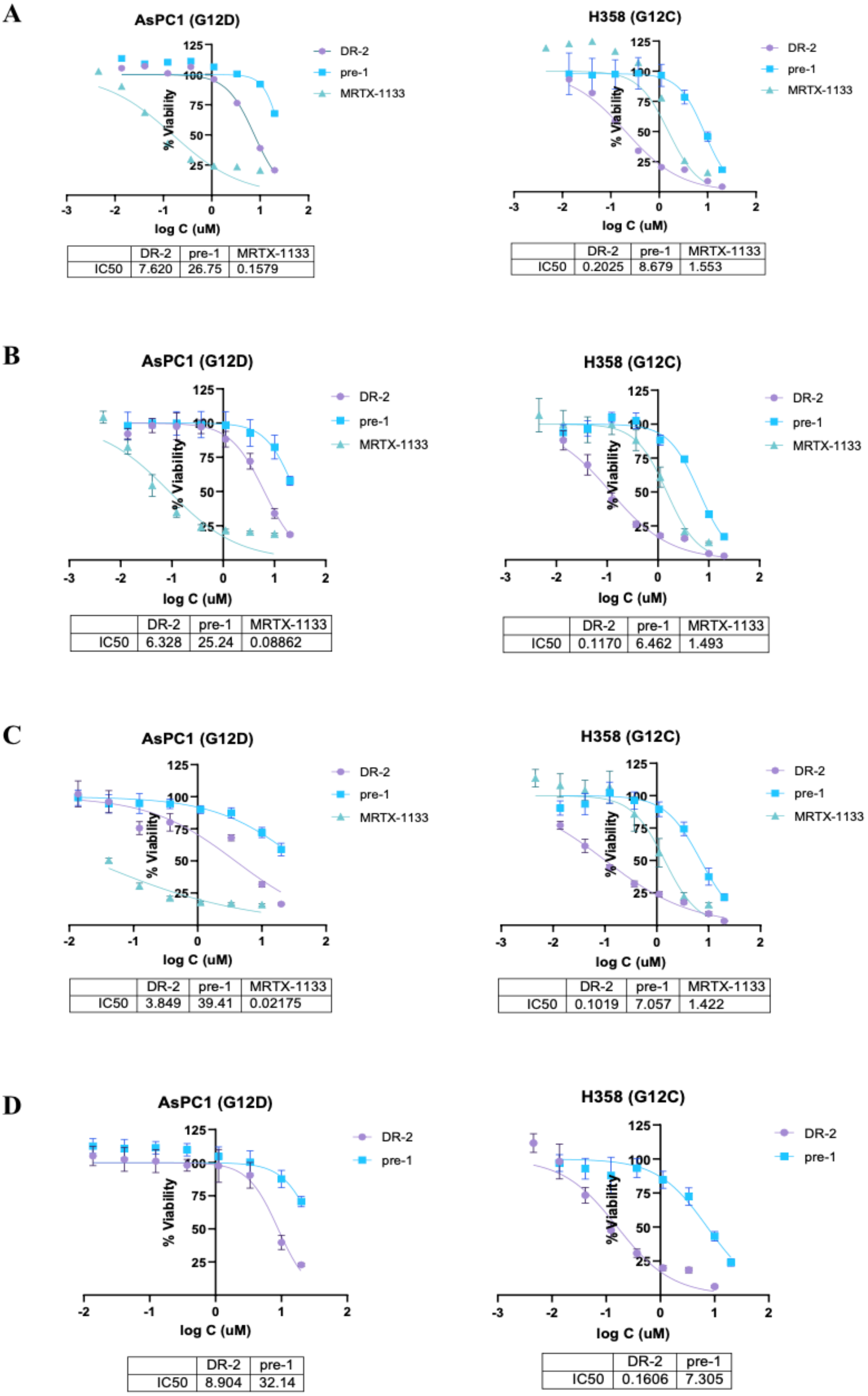



| | DR-2 | pre-1 | MRTX-1133 |
|---|---|---|---|
| IC50 | 7.620 | 26.75 | 0.1579 |



| | DR-2 | pre-1 | MRTX-1133 |
|---|---|---|---|
| IC50 | 0.2025 | 8.679 | 1.553 |



| | DR-2 | pre-1 | MRTX-1133 |
|---|---|---|---|
| IC50 | 6.328 | 25.24 | 0.08862 |



| | DR-2 | pre-1 | MRTX-1133 |
|---|---|---|---|
| IC50 | 0.1170 | 6.462 | 1.493 |



| | DR-2 | pre-1 | MRTX-1133 |
|---|---|---|---|
| IC50 | 3.849 | 39.41 | 0.02175 |



| | DR-2 | pre-1 | MRTX-1133 |
|---|---|---|---|
| IC50 | 0.1019 | 7.057 | 1.422 |



| | DR-2 | pre-1 |
|---|---|---|
| IC50 | 8.904 | 32.14 |



| | DR-2 | pre-1 |
|---|---|---|
| IC50 | 0.1606 | 7.305 |

**Figure S10. Independent viability experiments in AsPC1 (G12D) and H358 (G12C) cells.** Four independent experiments are shown (A-D). In experiments A-C, cell viability was assessed following treatment with DR-2, pre-1, and MRTX-1133. In experiment D, cells were treated with DR-2 and pre-1 only. Experiment B corresponds to the experiment presented in Figure 4A-B of the main text, whereas A, C, and D represent three additional independent experiments. $IC_{50}$ values (μM) are indicated below each graph. Each data point represents the mean ± SD of six technical replicates.

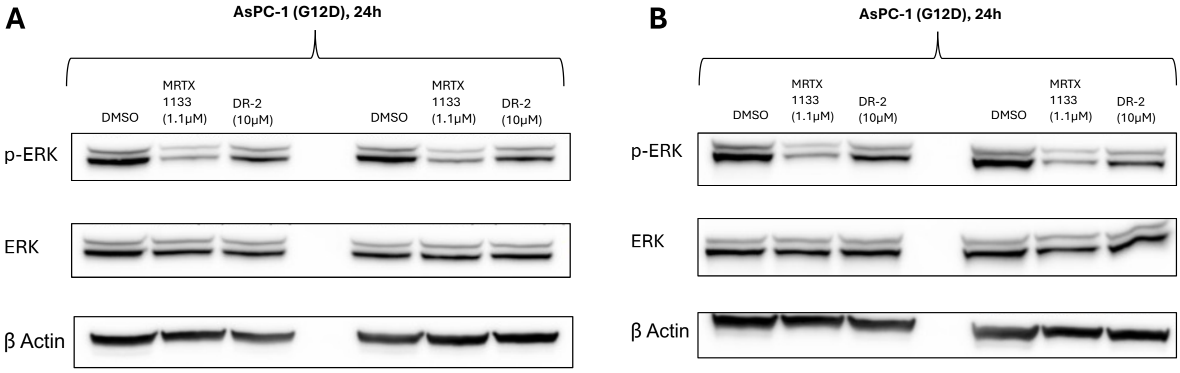


**Figure S11. Independent western blot experiments assessing ERK phosphorylation in AsPC-1 (G12D) cells following treatment with MRTX-1133 and DR-2.** Two additional independent experiments (A-B) corresponding to the experiment shown in Figure 4C of the main text are presented. AsPC-1 cells were treated with DMSO (control), MRTX-1133 (1.1 µM), or DR-2 (10 µM) for 24 h. Two samples are shown for each treatment condition in each experiment. Immunoblots for phosphorylated ERK (p-ERK), total ERK, and β-actin are shown. p-ERK and total ERK were analyzed on separate membranes; the β-actin shown corresponds to the p-ERK membrane.

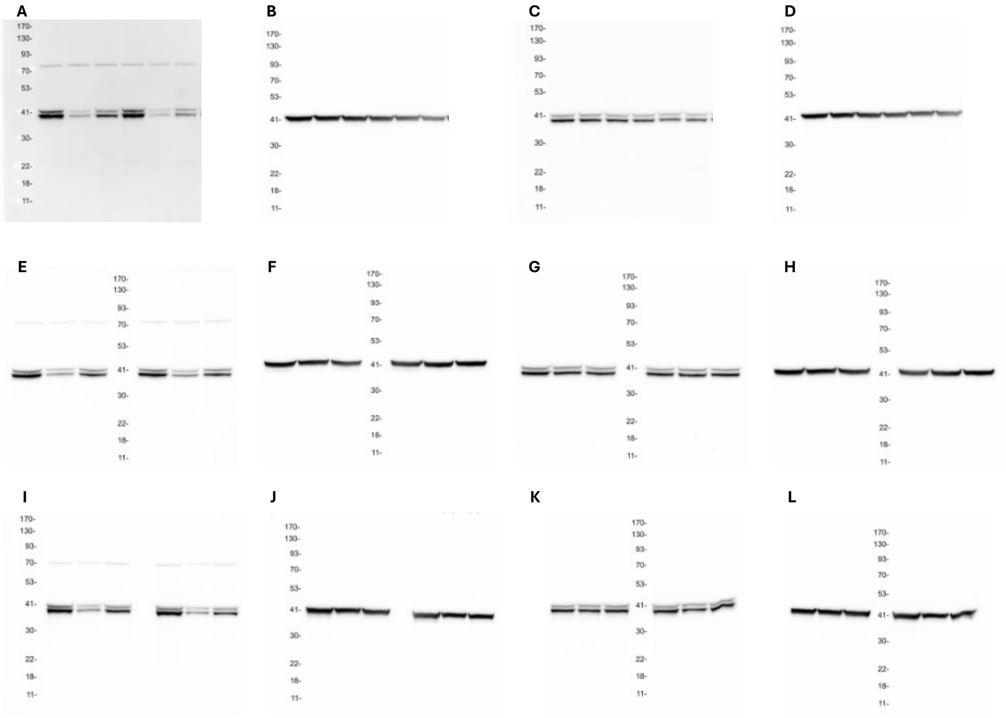


**Figure S12. Uncropped Western blots corresponding to Figure 4C and Figure S11.** Uncropped Western blot images from three independent experiments are shown. Panels A-D correspond to the experiment presented in Figure 4C of the main text, panels E-H correspond to the independent experiment shown in Figure S11A, and panels I-L correspond to the independent experiment shown in Figure S11B. For each experiment, the panels show, from left to right, p-ERK, β-actin from the p-ERK membrane, total ERK, and β-actin from the total ERK membrane. p-ERK and total ERK were analyzed on separate membranes. Molecular weight markers (kDa) are indicated alongside each blot.

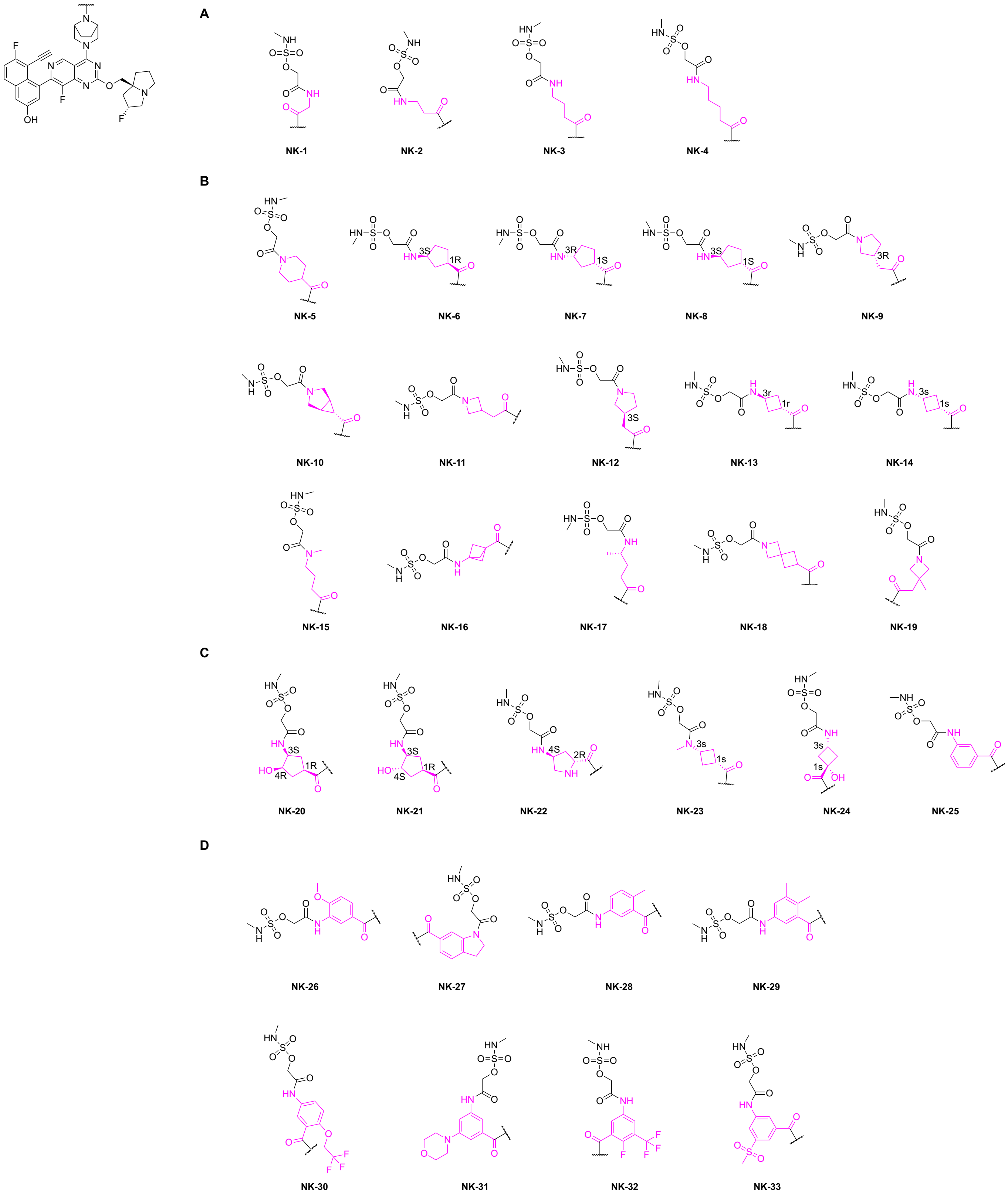


**Figure S13. Chemical structures of all synthesized compounds designed to target K-Ras$^{G13D}$.** Compounds are grouped into panels (A-D) according to the successive rounds of optimization. Compounds shown in panel A represent the initial synthesis and evaluation round, followed by subsequent rounds of optimization shown in panels B, C, and D.

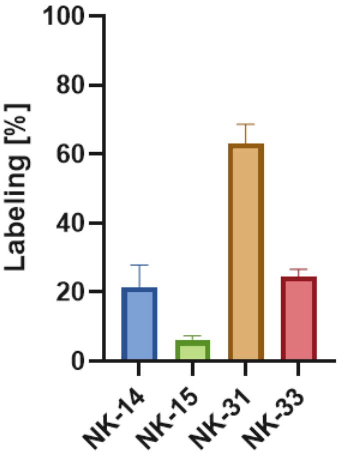


**Figure S14. Covalent labeling of K-Ras$^{G13D}$•GDP with the indicated compounds.** K-Ras$^{G13D}$ (1 µM) was incubated with each compound (25 µM) for 24 h at room temperature. Each data point represents the mean ± SD of two replicates.

| 1 | 2 | 3 | 4 | 5 | 6 |
|---|---|---|---|---|---|
| 0.85 | 0.87 | 0.88 | 0.89 | 0.90 | 0.90 |

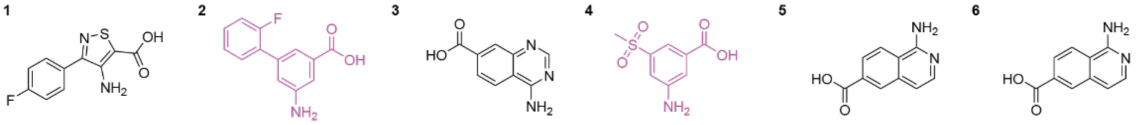



| 7 | 8 | 9 | 10 | 11 | 12 |
|---|---|---|---|---|---|
| 0.90 | 0.90 | 0.91 | 0.91 | 0.91 | 0.91 |

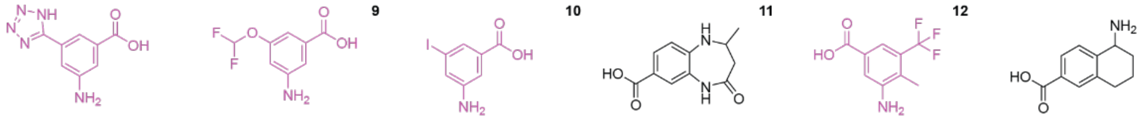



| 13 | 14 | 15 | 16 | 17 | 18 |
|---|---|---|---|---|---|
| 0.92 | 0.92 | 0.93 | 0.93 | 0.94 | 0.94 |

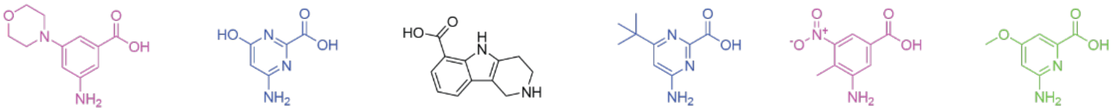



| 19 | 20 | 21 | 22 | 23 | 24 |
|---|---|---|---|---|---|
| 0.94 | 0.94 | 0.94 | 0.95 | 0.95 | 0.96 |

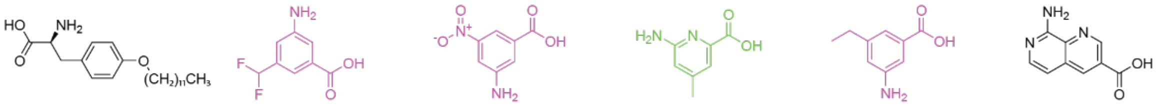



| 25 | 26 | 27 | 28 | 29 | 30 |
|---|---|---|---|---|---|
| 0.96 | 0.97 | 0.97 | 0.97 | 0.97 | 0.97 |

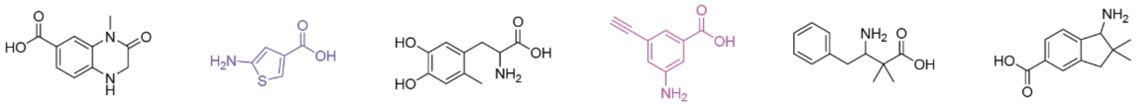



| 31 | 32 | 33 | 34 | 35 | 36 |
|---|---|---|---|---|---|
| 0.97 | 0.97 | 0.98 | 0.98 | 0.98 | 0.98 |

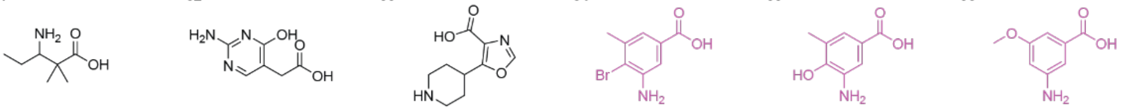



| 37 | 38 | 39 | 40 | 41 | 42 |
|---|---|---|---|---|---|
| 0.98 | 0.98 | 0.98 | 0.98 | 0.98 | 0.98 |

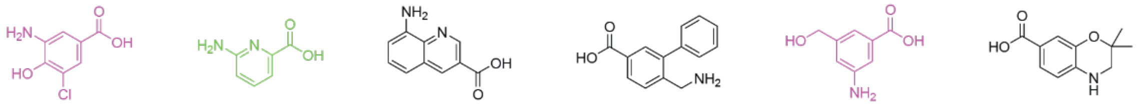



| 43 | 44 | 45 | 46 | 47 | 48 |
|---|---|---|---|---|---|
| 0.99 | 0.99 | 0.99 | 0.99 | 0.99 | 0.99 |

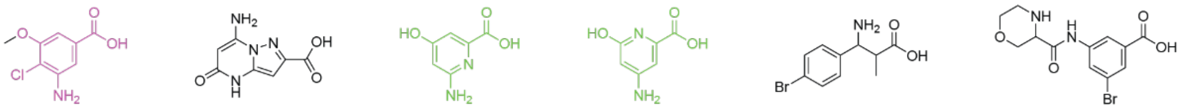



| 49 | 50 | 51 | 52 | 53 | 54 |
|---|---|---|---|---|---|
| 0.99 | 0.99 | 0.99 | 0.99 | 0.99 | 0.99 |

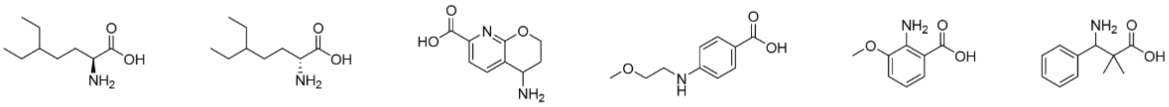

**Figure S15. Top 54 AlphaFold3 predictions with mPAE values below 1.0 Å.** Compounds are ordered from lowest to highest mPAE. The number in the upper-left corner indicates the rank of each compound, and the corresponding mPAE value is shown below each structure (in Å). Linkers exhibiting a 1,3 relationship between the carboxylic acid and amine groups are highlighted according to their aromatic scaffold: benzene derivatives in magenta, pyridine derivatives in green, pyrimidine derivatives in blue, and the thiophene derivative in purple.

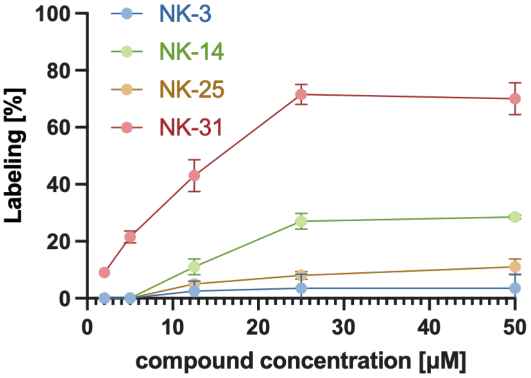


**Figure S16. Dose-response covalent labeling assay of K-Ras$^{G13D}$·GDP with lead compounds.** K-Ras$^{G13D}$ (10 µM) was incubated with increasing concentrations of the lead compounds for 24 h at room temperature. Each data point represents the mean ± SD of two replicates.

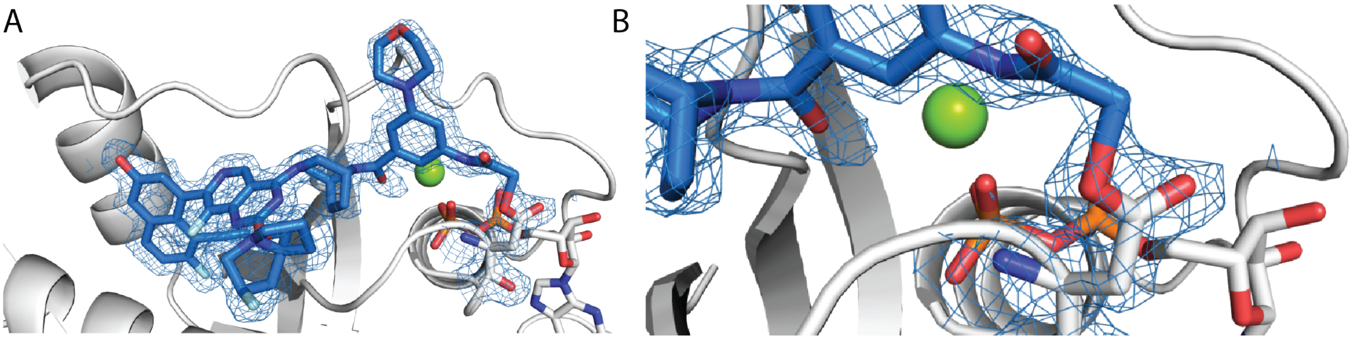


**Figure S17. Crystallographic electron density of the NK-31-K-Ras$^{G13D}$ complex supports covalent bond formation.** (A) Overall view of the ligand-binding site, showing the electron density surrounding NK-31 and Asp13. (B) Enlarged view highlighting the continuous electron density in the region of the covalent bond between NK-31 and Asp13. The 2mFo−DFc electron density map is shown as a blue mesh contoured at 1.0σ in both panels. K-Ras$^{G13D}$ is shown in white, and NK-31 is shown in blue.

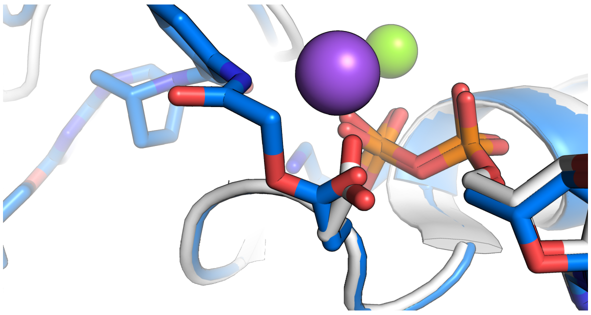

**Figure S18. Structural comparison of NK-31-bound and unbound K-Ras$^{G13D}$ structures.** Overlay of the crystal structure of NK-31-bound K-Ras$^{G13D}$·GDP (blue) and the previously reported K-Ras$^{G13D}$·GDP structure (PDB ID: 6E6G; white). In the 6E6G structure, a $Na^+$ ion (purple) is coordinated by the negatively charged Asp13 side chain and GDP, whereas no $Na^+$ ion is observed in the NK-31-bound structure despite its presence in the crystallization conditions. A $Mg^{2+}$ ion (green) is observed adjacent to the GDP-binding site in the NK-31-bound structure, whereas no $Mg^{2+}$ ion is observed in the 6E6G structure.

### B. Supplementary Methods

#### *GSH reactivity assay*

Each test compound (100 µM) was incubated with GSH (5 mM) and 3-acetamidobenzoic acid (100 µM) as an internal standard in 50 mM HEPES, pH 7.5, and 150 mM NaCl, with a total DMSO concentration of 5%. Reaction mixtures were kept at room temperature. The samples were then analyzed by LC-MS at predetermined time points, ranging from 0 min to 20 h.

The reaction was monitored based on the peak area of the remaining starting material, normalized to the peak area of the internal standard (3-acetamidobenzoic acid). The resulting ratio at each time point was normalized to the ratio at $t = 0$, which was set to 100%, to obtain the percentage of remaining starting material at each time point.

#### *Aspartate and glutamate reactivity assays*

Reactivity toward aspartate and glutamate was assessed using the same procedure as described for the GSH reactivity assay, with minor modifications. GSH was replaced with Fmoc-Asp-OtBu or Fmoc-Glu-OtBu at the same concentration (5 mM), and the total DMSO concentration was increased to 10%. Samples were analyzed by LC-MS after 24 h. No reaction was observed with either Fmoc-Asp-OtBu or Fmoc-Glu-OtBu.

#### *DR-2 stability assay*

DR-2 (100 µM) was incubated with 3-acetamidobenzoic acid (100 µM) as an internal standard in PBS buffers at four different pH values: 6.0, 6.5, 7.0, and 7.5. The reactions were kept at room temperature and analyzed by LC–MS at several time points from 0 min to 24 h.

The reaction was monitored based on the peak area of the remaining starting material, normalized to the peak area of the internal standard (3-acetamidobenzoic acid). The resulting ratio at each time point was normalized to the ratio at $t = 0$, which was set to 100%, to obtain the percentage of remaining starting material at each time point.

#### *K-Ras$^{G12D}$-DR-2 covalent adduct stability assay*

K-Ras$^{G12D}$·GDP (1 µM) was incubated with DR-2 (5 µM) in HEPES buffer containing 50 mM HEPES and 150 mM NaCl at pH 7.5. The reaction was kept at room temperature for 12 h, until full labeling of the protein was achieved, as monitored by LC-MS.

The complex was then transferred to PBS buffers at different pH values (6.0, 6.5, 7.0, 7.5, and 8.0) using a Bio-Spin desalting column (Bio-Rad) equilibrated with the desired buffer. The samples were kept for 24 h at 37 °C and then analyzed by LC-MS. Similar to the labeling experiment method described in the main text, raw mass spectra were deconvoluted at 1 Da resolution using a mass deconvolution window of 15,000-25,000 Da. Hydrolysis was quantified from the deconvoluted spectra as the intensity of the unlabeled protein peak relative to the combined intensities of the labeled and unlabeled protein peaks and expressed as percentage.

##### *Differential Scanning Fluorimetry (DSF)*

K-Ras$^{G12D}$·GDP (30 µM) was incubated with DR-2 (60 µM) in 20 mM HEPES, pH 7.5, and 50 mM NaCl at room temperature overnight. After complete labeling of the protein was confirmed by LC-MS, the sample was passed through a desalting column (Bio-Spin) to remove excess of unreacted DR-2.

SYPRO orange (X5000 stock) was diluted to 700X (~7 fold dilution) in buffer. 1 µl from this solution was added to 70 µl of the protein solution, resulting in a final SYPRO orange concentration of approximately 10X while maintaining the protein concentration at approximately 30 µM. The sample was then divided into three technical replicates and heated in a thermal cycler over 1.5 h to 95 °C while measuring the fluorescence. The thermal cycler model was StepOnePlus, and measurements were performed using the FAM channel with ROX as the passive reference. Raw fluorescence data (RFU) were normalized, smoothed, and plotted against temperature as the negative derivative (−d [RFU]/dT). The melting temperature ($T_m$) was determined as the minimum of these curves.

##### *Materials*

Unless otherwise stated, all reagents and solvents were purchased from commercial suppliers and used without further purification. MRTX1133 (CAS 2621928-55-8) was purchased from BLDpharm, N-methylsulfamoyl chloride (CAS 10438-96-7) was purchased from Aaron Chemicals, N-isopropylsulfamoyl chloride (CAS 26118-67-2) was purchased from Combi-Blocks, Inc., N-phenylsulfamoyl chloride (CAS 60260-49-3) was purchased from Otava, Ltd. and methanesulfonyl chloride (CAS 124-63-0) was purchased from Sigma-Aldrich. All linkers used for the synthesis of the K-Ras$^{G13D}$ compounds were purchased from Enamine, except for (2R,4S)-1-[(tert-butoxy)carbonyl]-4-({[(9H-fluoren-9-yl)methoxy]carbonyl}amino)pyrrolidine-2-carboxylic acid (CAS 1018332-23-4) and (1s,3s)-3-((tert-Butoxycarbonyl)(methyl)amino)cyclobutane-1-carboxylic acid (CAS 2248176-08-9), which were purchased from Aaron Chemicals, and (1R,3S,4S)-3-((tert-Butoxycarbonyl)amino)-4-hydroxycyclopentane-1-carboxylic acid (CAS 262280-12-6), which was purchased from BLDpharm.

*Abbreviations*

ACN (acetonitrile), Asp (aspartic acid), Boc (tert-butoxycarbonyl), DCM (dichloromethane), DIPEA (N,N-diisopropylethylamine), DMF (N,N-dimethylformamide), DMSO (dimethyl sulfoxide), EDC (1-ethyl-3-(3-(dimethylamino)propyl)carbodiimide), GDP (guanosine diphosphate), Glu (glutamic acid), GSH (glutathione), GTP (guanosine triphosphate), GTPase (guanosine triphosphatase), HATU (1-[bis(dimethylamino)methylene]-1H-1,2,3-triazolo[4,5-b]pyridinium 3-oxide hexafluorophosphate), HCl (hydrochloric acid), HEPES (4-(2-hydroxyethyl)-1-piperazineethanesulfonic acid), HPLC (high-performance liquid chromatography), KRAS (Kirsten rat sarcoma viral oncogene homolog), PBS (phosphate-buffered saline), RT (room temperature), TFA (trifluoroacetic acid), THF (tetrahydrofuran), WT (wild type).

### C. Crystallographic Data and Refinement Statistics

| | K-Ras$^{G12D}$-DR-2 | K-Ras$^{G13D-}$NK-31 |
|---|---|---|
| Wavelength | 1.34 | 1.34 |
| Resolution range | 17.49 - 1.601 (1.66 - 1.6) | 17.17 - 1.7 (1.79 - 1.7) |
| Space group | P 21 21 21 | P 21 21 21 |
| Unit cell | 40.759 52.232 90.059 90 90 90 | 39.951 50.968 89.469 90 90 90 |
| Total reflections | 413917 (37168) | 248423 (31968) |
| Unique reflections | 31495 (3070) | 20729 (2898) |
| Multiplicity | 13.1 (12.1) | 12.0 (11.0) |
| Completeness (%) | 99.92 (99.96) | 99.93 (99.93) |
| Mean I/sigma(I) | 23.92 (4.15) | 19.64 (5.94) |
| Wilson B-factor | 13.72 | 13.19 |
| R-merge | 0.06283 (0.5493) | 0.0894 (0.3415) |
| R-meas | 0.06532 (0.573) | 0.09348 (0.3582) |
| R-pim | 0.0175 (0.1598) | 0.02667 (0.106) |
| CC1/2 | 0.999 (0.935) | 0.997 (0.965) |
| CC* | 1 (0.983) | 0.999 (0.991) |
| Reflections used in refinement | 25996 (2547) | 20720 (2895) |
| Reflections used for R-free | 1340 (129) | 1025 (122) |
| R-work | 0.1961 (0.1929) | 0.1747 (0.1808) |
| R-free | 0.2145 (0.1901) | 0.1952 (0.2244) |
| **Number of non-hydrogen atoms** | 1550 | 1550 |
| macromolecules | 1343 | 1337 |
| ligands | 76 | 97 |
| solvent | 131 | 116 |
| Protein residues | 169 | 169 |
| RMS(bonds) | 0.246 | 0.010 |
| RMS(angles) | 4.81 | 1.07 |
| Ramachandran favored (%) | 99.40 | 98.20 |
| Ramachandran allowed (%) | 0.60 | 1.80 |
| Ramachandran outliers (%) | 0.00 | 0.00 |
| Rotamer outliers (%) | 0.68 | 0.00 |
| Clashscore | 2.19 | 3.27 |
| **Average B-factor** | 16.62 | 14.82 |
| macromolecules | 16.25 | 14.20 |
| ligands | 15.28 | 14.47 |
| solvent | 21.89 | 23.25 |

**Table S1.** Data-collection and refinement statistics for the K-Ras$^{G12D}$-DR-2 and K-Ras$^{G13D}$-NK-31 complexes.

### D. Synthetic Procedures and Analytical Data

The purification of compounds was carried out on Waters RP-HPLC with a Prep C18 column. NMR spectra were recorded using a 500 MHz Bruker. Chemical shifts are reported in ppm on a δ scale. The following abbreviations were used to explain NMR peak multiplicities: s = singlet, d = doublet, t = triplet, q = quartet, p= pentet, sext= sextet, m = multiplet, br = broad. The ESI-QTof-HRMS mass spectra were carried out on a Waters Xevo G2-S Q-Tof mass spectrometer (Manchester, UK), equipped with an electrospray ionization (ESI) source. The sample was dissolved in acetonitrile: water and directly injected through a bypass with 0.1% aqueous formic acid in acetonitrile: water, 95:5 at a flow rate of 100 µL/min using Waters Acquity UPLC system. Spectra were recorded in the positive ion mode within a mass range from 100 to 2000, 2500 m/z. The parameters were set as follows: capillary voltage at 3 kV, cone gas flow at 50 l/h, source temperature at 120 °C, and cone voltage at 20 V(+). The desolvation temperature was set at 280°C, and the desolvation gas (N2) flow rate was set at 800 L $h^{-1}$. Mass accuracy was maintained using a lock spray with leucine enkephalin (m/z m/z= 556.2771 in positive mode) at a concentration of 200 ng $mL^{-1}$, delivered at a flow rate of 10 µL $min^{-1}$, acquired every 10 s for 1 s. Data acquisition and processing were performed using Waters MassLynx v4.2 software.

*Synthesis of precursor pre-1*

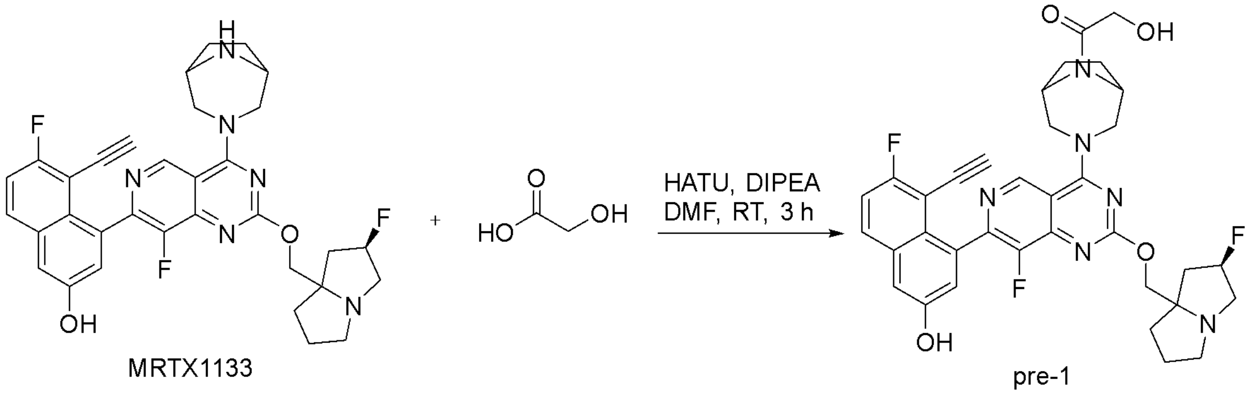


To a stirred solution of glycolic acid (38 mg, 0.5 mmol) in anhydrous DMF (5 mL), HATU (285 mg, 0.75 mmol), DIPEA (170 µL, 1 mmol), and MRTX1133 (300 mg, 0.5 mmol) were added at 25 °C. The reaction mixture was stirred at room temperature for 3 h. After completion of the reaction (as monitored by LC-MS), the reaction was quenched with water, and the resulting mixture was extracted with ethyl acetate (EA). The combined organic layer was then washed with brine, dried over anhydrous $Na_2SO_4$, and evaporated under vacuo, and the crude product was purified using combi flash column chromatography with MeOH: DCM (2:8) as eluent to give pre-1 as a yellowish solid (246 mg, 75% yield).

**$^1$H NMR** (500 MHz, DMSO-$d_6$) δ 10.18 (s, 1H), 9.05 (s, 1H), 8.02 – 7.93 (m, 1H), 7.46 (s, 1H), 7.39 (s, 1H), 7.18 (s, 1H), 5.34 (s, 1H), 4.87 (bs, 1H), 4.71 (s, 1H), 4.65 – 4.52 (m, *J* = 26.7, 12.4 Hz,

1H), 4.48 (s, 1H), 4.38 (d, $J$ = 12.2 Hz, 1H), 4.23 – 4.09 (m, 3H), 4.07 – 3.99 (m, $J$ = 10.3 Hz, 1H), 3.94 (s, 1H), 3.81 – 3.67 (m, $J$ = 26.1, 12.3 Hz, 1H), 3.66 – 3.53 (m, $J$ = 24.1, 12.4 Hz, 1H), 3.16 – 3.07 (m, $J$ = 10.1 Hz, 2H), 3.04 (s, 1H), 2.89 – 2.78 (m, 1H), 2.18 – 2.05 (m, 2H), 2.04 – 1.88 (m, $J$ = 42.9 Hz, 2H), 1.89 – 1.67 (m, 6H). **$^{13}C$ NMR** (126 MHz, DMSO-$d_6$) δ 167.86, 163.62, 163.22, 162.99, 161.03, 154.11, 151.54, 147.94, 147.85, 145.02, 144.91, 143.98, 133.95, 132.49, 130.57, 130.50, 125.13, 122.89, 116.08, 115.87, 111.57, 111.20, 103.90, 103.77, 98.57, 98.51, 97.18, 97.13, 91.53, 74.82, 73.17, 71.94, 60.67, 59.82, 59.66, 56.36, 54.90, 53.82, 52.84, 51.42, 42.43, 42.31, 35.60, 27.12, 25.24, 25.10. **$^{19}F$ NMR** (471 MHz, DMSO-$d_6$) δ -111.74 (s), -141.02 (d, $J$ = 90.1 Hz), -173.14 (s).

**HRMS** (ESI+): m/z calculated for $C_{35}H_{34}F_3N_6O_4$ $[M+H]^+$: 659.2594; found: $[M+H]^+$:659.2581.

##### *Synthesis of DR-1*

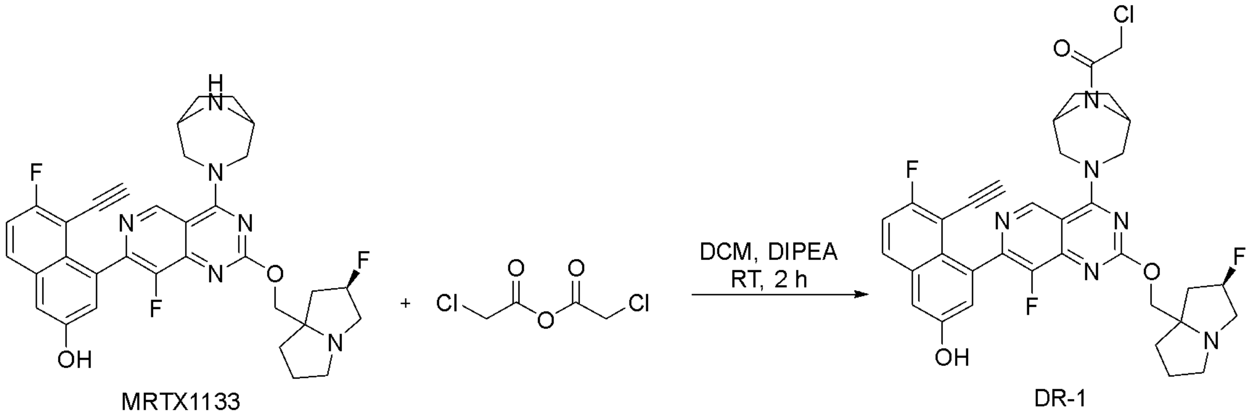


To a stirred solution of MRTX1133 (20 mg, 0.03 mmol) in anhydrous DCM (2 mL), DIPEA (16.4 µL, 0.10 mmol) was added, followed by chloroacetic anhydride (6.8 mg, 0.04 mmol). The reaction mixture was stirred at room temperature for 2 h. Upon completion of the reaction, as monitored by LC–MS, the solvent was removed under reduced pressure. The resulting crude product was purified by preparative HPLC using water/ACN (0.1% formic acid) solvent gradient and subsequently lyophilized to afford DR-1 as a solid (18 mg, 89% yield).

**$^{1}H$ NMR** (500 MHz, DMSO-$d_6$) δ 10.21 (s, 1H), 9.04 (s, 1H), 7.98 (dd, $J$ = 9.1, 6.0 Hz, 2H), 7.46 (t, $J$ = 9.0 Hz, 2H), 7.40 (d, $J$ = 2.3 Hz, 2H), 7.18 (s, 2H), 5.34 (s, 1H), 5.23 (s, 1H), 4.70 (s, 2H), 4.66 – 4.35 (m, 8H), 4.20 – 4.01 (m, 3H), 3.93 (t, $J$ = 13.1 Hz, 2H), 3.78 (dd, $J$ = 24.4, 12.5 Hz, 2H), 3.62 (dd, $J$ = 26.0, 12.4 Hz, 2H), 3.10 (d, $J$ = 10.3 Hz, 4H), 2.21 – 1.69 (m, 11H). **$^{13}C$ NMR** (126 MHz, DMSO-$d_6$) δ 165.27, 165.16, 163.58, 163.12, 162.98, 162.10, 161.02, 154.13, 154.11, 151.52, 149.48, 147.90, 147.81, 145.03, 144.95, 143.94, 133.90, 132.49, 130.57, 130.50, 125.13, 122.88, 116.08, 115.87, 111.58, 111.18, 103.89, 103.76, 98.46, 97.08, 91.53, 74.82, 73.09, 72.09, 59.80, 59.65, 56.38, 54.80, 54.58, 54.44, 54.37, 53.87, 51.81, 51.74, 42.40, 42.25, 42.12, 39.52, 35.58, 27.05, 25.37, 25.08. **$^{19}F$ NMR** (471 MHz, DMSO-$d_6$) δ -111.72 (s), -140.99 (dd, $J$ = 83.6, 13.0 Hz), -173.13 (d, $J$ = 39.3 Hz).

LC-MS purity (UV): 100%

**HRMS** (ESI+): m/z calculated for $C_{35}H_{33}F_3N_6O_3Cl$ $[M+H]^+$: 677.2255; found: 677.2244.

##### *Synthesis of DR-2*

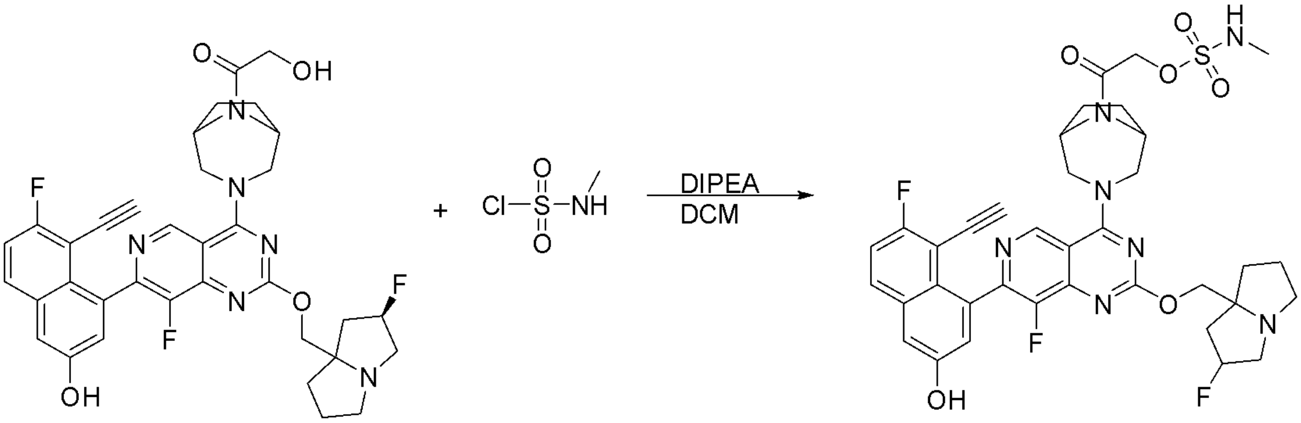



DR-2

To a stirred solution of pre-1 (40 mg, 0.06 mmol) in DCM (4 mL), N-methylsulfamoyl chloride (25.8 µL, 0.20 mmol) was added, followed by DIPEA (39.2 µL, 0.24 mmol). The reaction mixture was stirred at room temperature for 20 min. Upon completion of the reaction, as monitored by LC–MS, water (2 mL) was added, and the aqueous layer was extracted with DCM (3 × 1 mL). The combined organic layers were dried and concentrated under reduced pressure. The resulting crude product was purified by preparative HPLC using a water/ACN gradient containing 0.1% formic acid and subsequently lyophilized to afford DR-2 as a white solid (17.1 mg, 38% yield).

**$^1$H NMR** (500 MHz, DMSO-$d_6$) δ 9.08 (s, 1H), 8.30 (m, 1H), 8.25 (s, 1H), 8.23 (s, 1H), 7.71 (t, *J* = 8.9 Hz, 1H), 7.67 (s, 1H), 5.33 (s, 1H), 5.23 (s, 1H), 5.02 – 4.67 (m, 2H), 4.64 – 4.36 (m, 3H), 4.25 – 3.97 (m, 4H), 3.68 (m, 2H), 3.52 (s, 3H), 3.16 – 2.96 (m, 3H), 2.83 (m, 1H), 2.24 – 1.98 (m, 3H), 1.95 – 1.66 (m, 7H).**$^{13}$C NMR** (126 MHz, DMSO-$d_6$) δ 167.87, 165.16, 165.05, 163.71, 163.05, 151.67, 149.62, 148.06, 147.96, 145.44, 145.42, 144.27, 144.22, 143.78, 134.85, 132.57, 132.49, 131.39, 129.77, 125.71, 122.19, 117.37, 117.16, 111.42, 104.53, 104.40, 98.60, 98.55, 97.21, 97.17, 92.80, 74.03, 73.26, 71.85, 60.67, 59.83, 59.68, 56.36, 54.76, 53.94, 52.86, 51.39, 42.47, 42.32, 37.78, 35.61, 27.09, 25.26, 25.11. **$^{19}$F NMR** (471 MHz, DMSO-$d_6$) δ -105.96 (d, *J* = 10.9 Hz), -140.55 (dd, *J* = 90.7, 14.4 Hz), -173.11 (d, *J* = 31.7 Hz).

LC-MS purity (UV): 100%

**HRMS** (ESI+): m/z calculated for $C_{36}H_{37}F_3N_7O_6S$ $[M+H]^+$: 752.2478; found: 752.2477.

*Synthesis of DR-3*

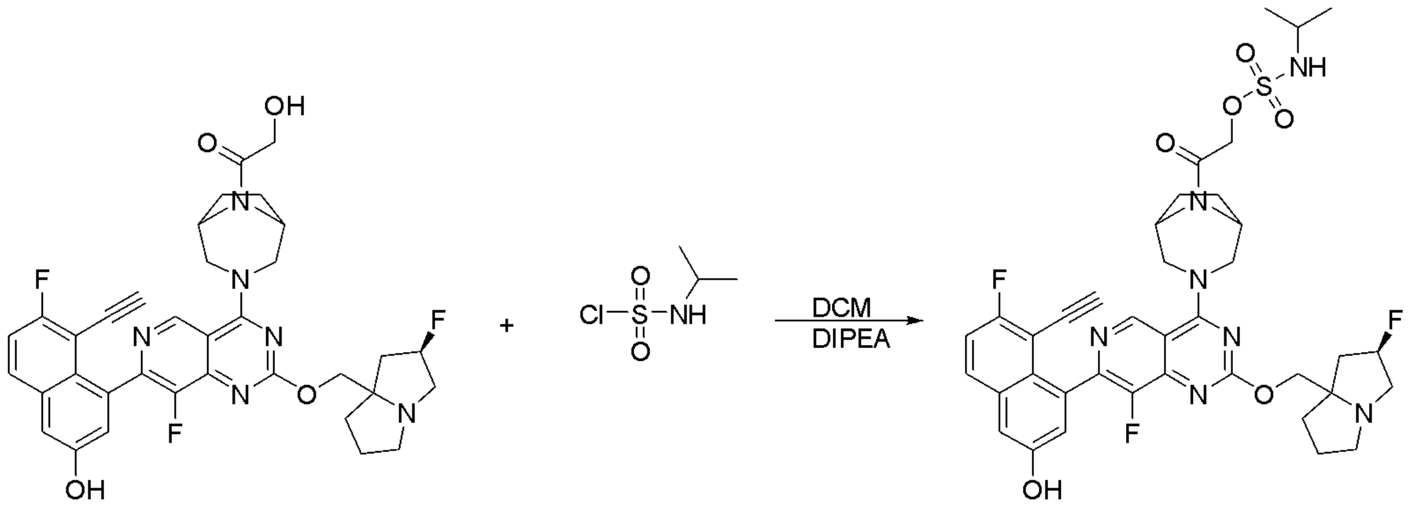


DR-3

Same synthesis as DR-2, using N-isopropylsulfamoyl chloride (24 μL, 0.20 mmol), to afford DR-3 as a white solid (19.65 mg, 42% yield).

**$^{1}H$ NMR** (500 MHz, DMSO-$d_6$) δ 9.06 (d, *J* = 14.0 Hz, 1H), 7.97 (m, *J* = 9.2, 6.0 Hz, 1H), 7.46 (t, *J* = 9.0 Hz, 1H), 7.40 (bs, 1H), 7.18 (s, 1H), 5.34 (s, 1H), 5.23 (s, 1H), 4.79 (s, 1H), 4.66 (br, *J* = 62.1 Hz, 2H), 4.50 – 4.36 (m, 2H), 4.24 – 3.99 (m, 3H), 3.98 – 3.85 (m, 1H), 3.82 – 3.43 (m, 4H), 3.17 – 2.95 (m, 3H), 2.83 (m, 1H), 2.04 (dd, *J* = 52.9, 22.9 Hz, 3H), 1.91 – 1.66 (m, 6H), 1.16 (m, 6H). **$^{13}C$ NMR** (126 MHz, DMSO-$d_6$) δ 168.34, 165.76, 165.64, 165.30, 164.15, 164.08, 163.45, 163.31, 161.95, 161.48, 154.63, 152.03, 149.98, 148.51, 148.41, 148.29, 147.00, 146.98, 145.53, 145.42, 144.74, 144.69, 144.43, 135.02, 134.36, 132.96, 132.89, 132.81, 131.84, 131.04, 130.96, 129.77, 126.07, 125.57, 123.37, 121.68, 117.63, 117.42, 116.54, 116.34, 112.05, 111.88, 111.68, 104.89, 104.76, 104.36, 104.24, 99.04, 98.99, 97.66, 97.60, 93.10, 92.00, 75.29, 74.59, 73.68, 72.37, 66.22, 61.14, 60.32, 60.29, 60.17, 60.14, 56.83, 55.24, 54.35, 54.12, 54.06, 53.32, 52.13, 52.07, 51.87, 47.32, 46.63, 44.99, 42.95, 42.91, 42.79, 42.75, 36.07, 27.56, 25.58, 24.35, 23.40.

LC-MS purity (UV): 100%

**HRMS** (ESI+): m/z calculated for $C_{38}H_{41}F_3N_7O_6S$ $[M+H]^+$: 780.2791; found: $[M+H]^+$:780.2777

*Synthesis of DR-4*

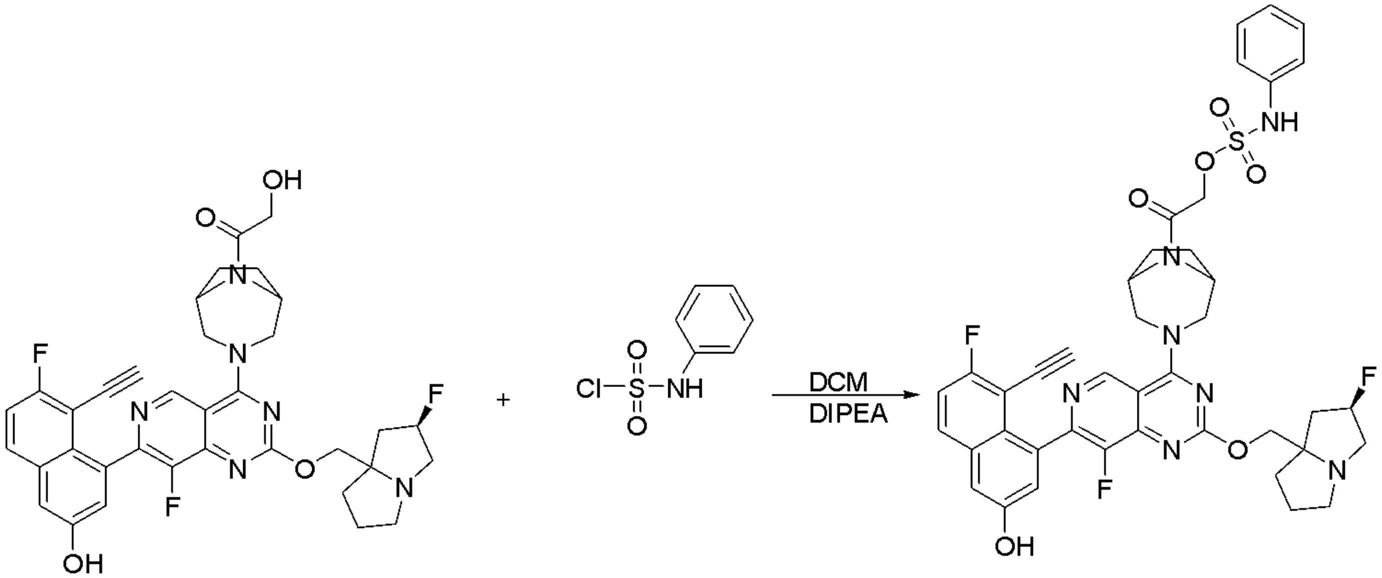


DR-4

Same synthesis as DR-2, using N-phenylsulfamoyl chloride (25.6 µL, 0.20 mmol), to afford DR-4 as a white solid (21 mg, 43% yield).

**$^{1}H$ NMR** (500 MHz, DMSO-$d_6$) δ 10.24 (s, 1H), 9.02 (s, 1H), 8.17 (s, 1H), 7.98 (t, *J* = 8.9, 6.1 Hz, 1H), 7.47 (t, *J* = 8.9 Hz, 1H), 7.39 (s, 1H), 7.27 (t, *J* = 7.5 Hz, 1H), 7.18 (br, 2H), 7.10 – 6.94 (m, 2H), 5.29 (s, 1H), 4.77 (s, 1H), 4.71 – 4.23 (m, 4H), 4.06 (m, 3H), 3.76 – 3.47 (m, 4H), 3.07 (m, 4H), 2.94 – 2.75 (m, 1H), 2.18 – 1.95 (m, 3H), 1.94 – 1.59 (m, 7H). **$^{13}C$ NMR** (126 MHz, DMSO-$d_6$) δ 163.59, 162.98, 162.27, 161.02, 154.11, 151.55, 149.48, 147.84, 143.93, 133.90, 132.49, 130.57, 128.92, 127.95, 125.09, 122.88, 120.15, 118.05, 116.12, 115.87, 111.57, 103.90, 103.77, 98.52, 97.19, 91.54, 74.80, 73.20, 71.91, 66.53, 59.82, 59.67, 56.36, 53.70, 42.43, 42.31, 35.60, 27.03, 25.10. **$^{19}F$ NMR** (471 MHz, DMSO-$d_6$) δ -111.72 (d, *J* = 7.8 Hz), -140.99 (dd, *J* = 99.1, 13.4 Hz), -173.12 (d, *J* = 39.1 Hz).

LC-MS purity (UV): 100%

**HRMS** (ESI+): m/z calculated for $C_{41}H_{39}F_3N_7O_6S$ $[M+H]^+$: 814.2635; found: 814.2612.

### *Synthesis of DR-5*

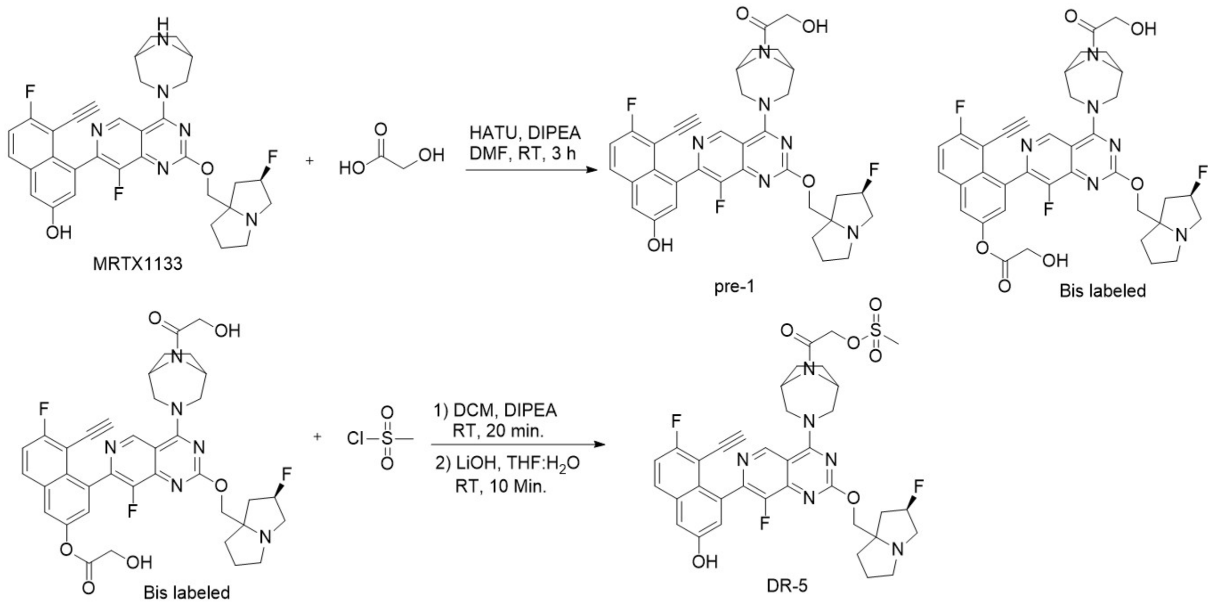



Pre-1 was synthesized as described above, to afford the mono and bis labeled compounds.

The bis-labeled compound (40 mg, 0.05 mmol) was treated with methanesulfonyl chloride (25 µL, 0.22 mmol) and DIPEA (41 µL, 0.25 mmol) at room temperature for 20 min. The reaction progress was monitored by LC–MS. Upon completion, the solvent was removed under reduced pressure using a rotary evaporator, and the crude material was directly subjected to the next step without further purification. The residue was then hydrolyzed with lithium hydroxide (5 mg, 0.20 mmol) in a THF/$H_2O$ mixture at room temperature for 10 min. The reaction progress was monitored by LC–MS. Upon completion, the reaction mixture was purified by preparative HPLC using a water/ACN gradient containing 0.1% formic acid and subsequently lyophilized to afford DR-5 as a white solid (12 mg, 32%).

LC-MS purity (UV): 100%

**HRMS** (ESI+): m/z calculated for $C_{36}H_{36}F_3N_6O_6S$ $[M+H]^+$: 737.2369; found: 737.2371.

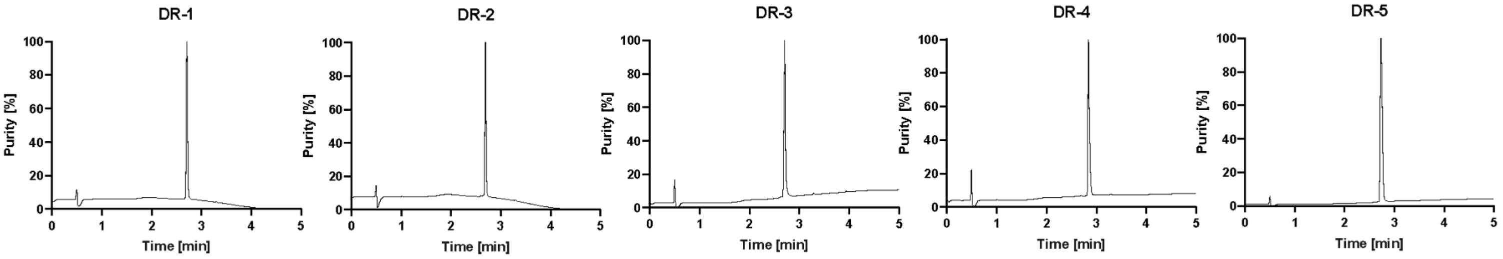



**Figure S19. LC-MS analytical data for compounds DR-1-DR-5.** Total absorbance UV chromatograms (220–480 nm) obtained from LC–MS analysis are shown for each compound.

### General synthetic procedure for the K-Ras$^{G13D}$ compounds

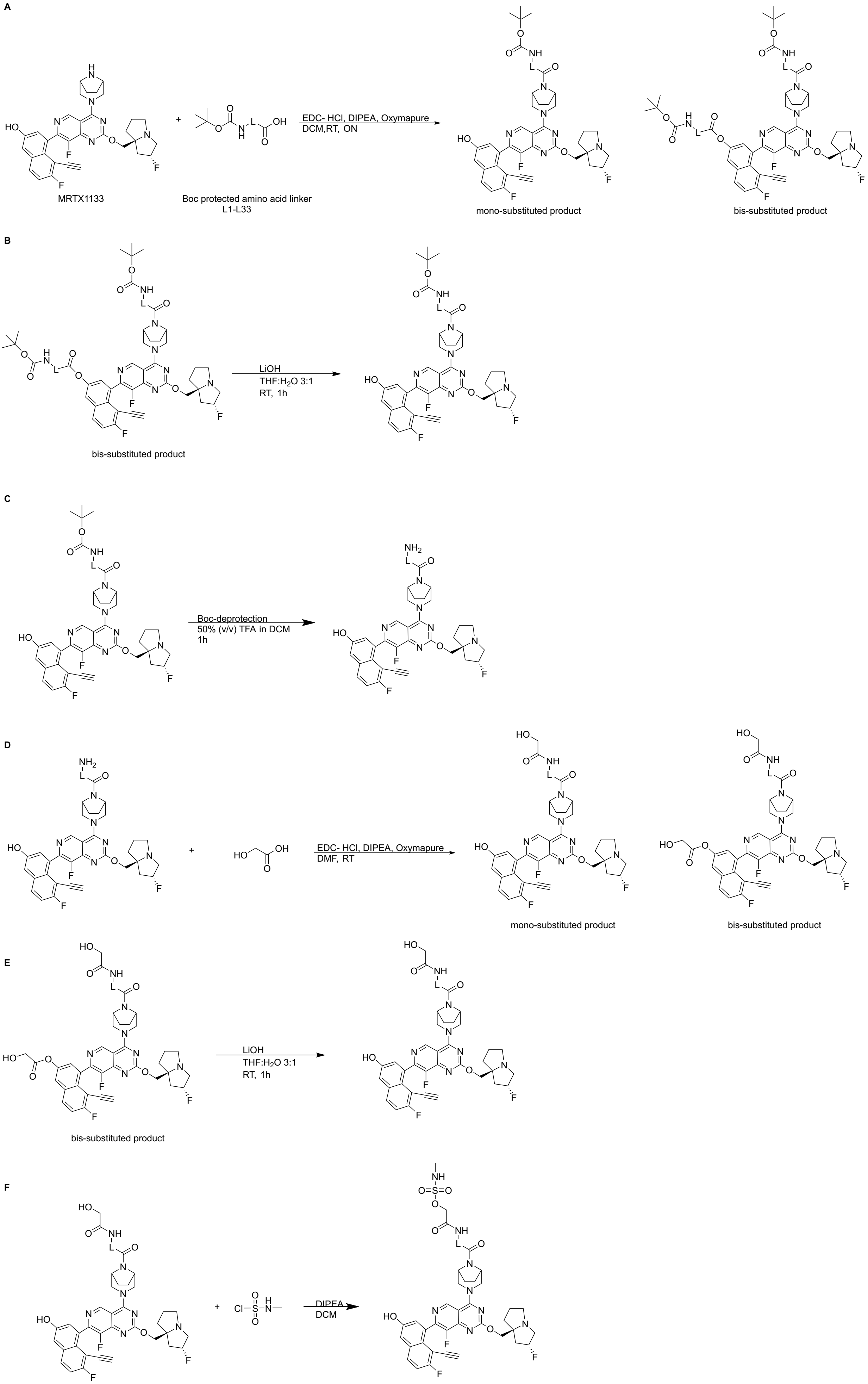

A. *Amide coupling between MRTX1133 amine and a carboxylic acid linker*

Boc-protected amino acid linker (1.3 eq), EDC·HCl (1.5 eq), and OxymaPure (1 eq) were dissolved in anhydrous DMF, followed by the addition of DIPEA (5 eq). The reaction mixture was stirred at room temperature for 5-10 min to activate the carboxylic acid. MRTX1133 (1 eq) was then added, and the reaction mixture was stirred at room temperature overnight. After completion of the reaction (as monitored by LC-MS), the crude product was purified by preparative HPLC using a water/acetonitrile gradient containing 0.1% formic acid to afford the desired product. During this purification step, both the mono- and bis-substituted products were collected separately, lyophilized, and weighed. If a significant amount of the bis-substituted product was obtained, procedure B was performed.

B. *Hydrolysis of the bis-substituted product*

The bis-substituted product (1 eq) was dissolved in a THF/water (3:1) mixture, followed by the addition of $LiOH·H_2O$ (10 eq). The reaction mixture was stirred at room temperature for 1 h until complete conversion, as monitored by LC-MS. The reaction was then quenched by the addition of formic acid (20 eq). The solvents were removed in vacuo, and the crude product was purified by preparative HPLC using a water/acetonitrile gradient containing 0.1% formic acid. The collected fractions were lyophilized to afford the desired mono-substituted product as a solid.

C. *Boc-deprotection*

The mono-substituted products obtained from procedures A and B (if performed) were combined and dissolved in anhydrous DCM, followed by the addition of TFA. The reaction mixture was stirred at room temperature for 1 h. After completion of the reaction (as monitored by LC-MS), DCM and excess TFA were removed in vacuo, and the crude product was used directly in the next step without further purification.

D. *Amide coupling between glycolic acid and the linker amine*

Glycolic acid (10 eq), EDC·HCl (10 eq), and OxymaPure (1 eq) were dissolved in anhydrous DMF, followed by the addition of DIPEA (15 eq). The reaction mixture was stirred at room temperature for 5-10 min to activate the carboxylic acid. The activated solution was then transferred to the vial containing the crude product obtained in procedure C (free linker amine, 1eq), and the reaction mixture was stirred at room temperature until completion, as monitored by LC-MS. The crude product was purified by preparative HPLC using a water/acetonitrile gradient containing 0.1% formic acid, and the collected fractions were lyophilized to afford the desired product as a solid. An excess of glycolic acid was used to shorten the reaction time and, more importantly, to drive the reaction toward formation of the bis-substituted product. Subsequent hydrolysis (procedure E) selectively cleaved the ester linkage at the phenolic hydroxyl group while leaving the amide bond at the linker amine intact, thereby affording the desired mono-substituted product. This strategy ensured that the final product contained glycolic acid conjugated to the linker amine rather than to the phenolic hydroxyl group of MRTX1133. It was particularly important for the less reactive aniline-containing linkers (NK-25–NK-33, Figure S13), for which initial coupling at the phenolic hydroxyl group could compete with amide formation at the linker amine.

*E. Hydrolysis of the bis-substituted product*

Same procedure as B.

*F. Warhead installation*

The product obtained in Procedure E (1 eq) was dissolved in anhydrous DCM, followed by the addition of DIPEA (3 eq). The reaction mixture was stirred at room temperature until complete dissolution. Methyl sulfamoyl chloride was then added, and the reaction progress was monitored by LC-MS after 5-10 min. Additional portions of methyl sulfamoyl chloride were added, if necessary, until the highest proportion of the mono-substituted product relative to the starting material and the bis-substituted product was achieved. The reaction was quenched by the addition of a small amount of acetonitrile and water. DCM was removed in vacuo, and the crude product was purified by preparative HPLC using a water/acetonitrile gradient containing 0.1% formic acid. The collected fractions were lyophilized to afford the desired mono-substituted product as a solid. Due to the rapid hydrolysis and limited stability of methyl sulfamoyl chloride, a large excess of the reagent was required in some cases to achieve sufficient conversion. Variations in the effective reactivity of different reagent batches resulted in differences in the number of equivalents required throughout the synthesis of the compound series.

Purity was determined by integration of the UV chromatographic peak area obtained during LC-MS analysis.

*NK-1*

Prepared according to the general procedure (A-F), using the linker L1: 2-{[(tert-butoxy)carbonyl]amino}acetic acid (Boc-Gly-OH).

Procedure B was not required.

Procedure C was performed using 500 µL anhydrous DCM, 250 µL TFA (33%).

Procedure F was performed using 20 eq of methyl sulfamoyl chloride, 20 eq of DIPEA.

Overall yield (5 steps): 0.26 mg (0.4%).

LC-MS purity (UV): 100%

HRMS (ESI+): m/z calculated for $C_{38}H_{40}F_3N_8O_7S$ $[M+H]^+$: 809.2693; found: 809.2689.

*NK-2*

Prepared according to the general procedure (A-F), using the linker L2: 3-{[(tert-butoxy)carbonyl]amino}propanoic acid (Boc-β-Ala-OH).

Procedure B was performed.

Procedure C was performed using 500 µL anhydrous DCM, 175 µL TFA (26%).

Procedure F was performed using 2.6 eq of methyl sulfamoyl chloride.

Overall yield (6 steps): 1.85 mg (2.8%).

LC-MS purity (UV): 99%

HRMS (ESI+): m/z calculated for $C_{39}H_{42}F_3N_8O_7S$ $[M+H]^+$: 823.2849; found: 823.2841.

*NK-3*

Prepared according to the general procedure (A-F), using the linker L3: 4-{[(tert-butoxy)carbonyl]amino}butanoic acid (Boc-GABA-OH).

This compound was prepared twice. Following an initial small-scale synthesis, a second, larger-scale synthesis was performed to obtain a sufficient amount of compound for characterization. The experimental details provided below correspond to the latter preparation.

Procedure B was not performed.

Procedure C was performed using 1 mL anhydrous DCM, 700 µL TFA (41%).

Procedure F was performed using 2.6 eq of methyl sulfamoyl chloride.

Overall yield (5 steps): 16.17 mg (2.6%).

LC-MS purity (UV): 100%

HRMS (ESI+): m/z calculated for $C_{40}H_{44}F_3N_8O_7S$ $[M+H]^+$: 837.3006; found: 837.2981.

**$^1$H NMR** (500 MHz, DMSO-$d_6$): $\delta$ 10.17 (s, 1H), 9.06 (s, 1H), 8.17 (t, $J = 5.5\ Hz$, 1H), 7.98 (dd, $J = 9.1, 5.9\ Hz$, 1H), 7.90 (q, $J = 4.5\ Hz$, 1H), 7.47 (t, $J = 9.0\ Hz$, 1H), 7.40 (d, $J = 2.5\ Hz$, 1H), 7.19 (s, 1H), 5.32 (d, $J = 53.8\ Hz$, 1H), 4.71 (br, 1H), 4.60 (t, $J = 10.5\ Hz$, 1H), 4.48-4.46 (m, 2H), 4.43 (s, 2H), 4.20-4.18 (m,1H), 4.12-4.09 (m, 1H), 3.94 (d, $J = 7.4\ Hz$, 1H), 3.74 (dd, $J = 25.5, 12.2\ Hz$, 1H), 3.60 (dd, $J = 26.2, 12.2\ Hz$, 1H), 3.21-3.17 (m, 5H), 3.12 (br, 1H), 2.91-2.88 (m, 1H), 2.62 (d, $J = 4.6\ Hz$, 3H), 2.44-2.41 (m, 2H), 2.18 (br, 1H), 2.12 (br, 1H), 2.05 (br, 1H), 1.96-1.73 (m, 11H).

**$^{13}$C NMR** (126 MHz, DMSO-$d_6$): $\delta$ 172.23, 168.61, 165.79, 165.65, 165.59, 163.99, 163.56, 163.47, 161.51, 154.59, 154.58, 152.03, 151.99, 149.99, 149.95, 148.39, 148.30, 145.51, 145.40, 144.52, 144.47, 134.39, 132.96, 131.06, 130.98, 125.60, 125.56, 123.36, 116.55, 116.35, 112.05, 111.70, 111.66, 104.36, 104.23, 98.65, 97.27, 91.96, 75.30, 73.15, 66.96, 61.96, 60.27, 60.24, 60.12, 60.08. 56.95, 55.42, 55.16, 54.47, 54.41, 51.57, 51.52, 42.73, 42.58, 38.66, 35.99, 35.10, 30.69, 30.50, 29.84, 29.26, 27.65, 27.59, 25.97, 25.92, 25.50, 24.98.

*NK-4*

Prepared according to the general procedure (A-F), using the linker L4: 5-{[(tert-butoxy)carbonyl]amino}pentanoic acid (Boc-AVA-OH).

Procedure B was performed.

Procedure C was performed using 300 µL anhydrous DCM, 45 µL TFA (13%).

Procedure F was performed using 40 eq of methyl sulfamoyl chloride, 40 eq of DIPEA.

Overall yield (6 steps): 0.29 mg (0.6%).

LC-MS purity (UV): 98%

HRMS (ESI+): m/z calculated for $C_{41}H_{46}F_3N_8O_7S$ $[M+H]^+$: 851.3162; found: 851.3135.

*NK-5*

Prepared according to the general procedure (A-F), using the linker L5: 1-[(tert-butoxy)carbonyl]piperidine-4-carboxylic acid.

Procedure B was not performed.

Procedure C was performed using 500 µL anhydrous DCM, 250 µL TFA (33%).

Procedure D was performed using glycolic acid (1.3 eq), EDC·HCl (1.5 eq), and DIPEA (5 eq) relative to the product obtained in procedure C (free linker amine, 1eq).

Procedure F was performed using 5.4 eq of methyl sulfamoyl chloride.

Overall yield (5 steps): 0.3 mg (1.6%).

LC-MS purity (UV): 62%

HRMS (ESI+): m/z calculated for $C_{42}H_{46}F_3N_8O_7S$ $[M+H]^+$: 863.3162; found: 863.3128.

*NK-6*

Prepared according to the general procedure (A-F), using the linker L6: (1R,3S)-3-{[(tert-butoxy)carbonyl]amino}cyclopentane-1-carboxylic acid.

Procedure B was not performed.

Procedure C was performed using 500 µL anhydrous DCM, 250 µL TFA (33%).

Procedure D was performed using glycolic acid (1.3 eq), EDC·HCl (1.5 eq), and DIPEA (5 eq) relative to the product obtained in procedure C (free linker amine, 1eq).

Procedure F was performed using 6.6 eq of methyl sulfamoyl chloride.

Overall yield (5 steps): 0.19 mg (1%).

LC-MS purity (UV): 99%

HRMS (ESI+): m/z calculated for $C_{42}H_{46}F_3N_8O_7S$ $[M+H]^+$: 863.3162; found: 863.3120.

*NK-7*

Prepared according to the general procedure (A-F), using the linker L7: (1S,3R)-3-{[(tert-butoxy)carbonyl]amino}cyclopentane-1-carboxylic acid.

Procedure B was not performed.

Procedure C was performed using 500 µL anhydrous DCM, 250 µL TFA (33%).

Procedure D was performed using glycolic acid (1.3 eq), EDC·HCl (1.5 eq), and DIPEA (5 eq) relative to the product obtained in procedure C (free linker amine, 1eq).

Procedure F was performed using 36 eq of methyl sulfamoyl chloride.

Overall yield (5 steps): 0.38 mg (1.8%).

LC-MS purity (UV): 97%

HRMS (ESI+): m/z calculated for $C_{42}H_{46}F_3N_8O_7S$ $[M+H]^+$: 863.3162; found: 863.3123.

### *NK-8*

Prepared according to the general procedure (A-F), using the linker L8: (1S,3S)-3-{[(tert-butoxy)carbonyl]amino}cyclopentane-1-carboxylic acid.

Procedure B was performed.

Procedure C was performed using 500 µL anhydrous DCM, 125 µL TFA (20%).

Procedure F was performed using 40 eq of methyl sulfamoyl chloride, 40 eq DIPEA.

Overall yield (6 steps): 0.17 mg (0.25%).

LC-MS purity (UV): 100%

HRMS (ESI+): m/z calculated for $C_{42}H_{46}F_3N_8O_7S$ $[M+H]^+$: 863.3162; found: 863.3156.

### *NK-9*

Prepared according to the general procedure (A-F), using the linker L9: 2-[(3R)-1-[(tert-butoxy)carbonyl]pyrrolidin-3-yl]acetic acid.

Procedure B was not performed.

Procedure C was performed using 500 µL anhydrous DCM, 250 µL TFA (33%).

Procedure D was performed using glycolic acid (1.3 eq), EDC·HCl (1.5 eq), and DIPEA (5 eq) relative to the product obtained in procedure C (free linker amine, 1eq).

Procedure F was performed using 8.8 eq of methyl sulfamoyl chloride, 6 eq DIPEA.

Overall yield (5 steps): 0.44 mg (2.1%).

LC-MS purity (UV): 94%

HRMS (ESI+): m/z calculated for $C_{42}H_{46}F_3N_8O_7S$ $[M+H]^+$: 863.3162; found: 863.3126.

### *NK-10*

Prepared according to the general procedure (A-F), using the linker L10: (1R,5S,6R)-3-[(tert-butoxy)carbonyl]-3-azabicyclo[3.1.0]hexane-6-carboxylic acid.

Procedure B was not performed.

Procedure C was performed using 500 µL anhydrous DCM, 250 µL TFA (33%).

Procedure D was performed using glycolic acid (1.3 eq), EDC·HCl (1.5 eq), and DIPEA (5 eq) relative to the product obtained in procedure C (free linker amine, 1eq).

Procedure F was performed using 20 eq of methyl sulfamoyl chloride, 6 eq DIPEA.

Overall yield (5 steps): 0.13 mg (0.6%).

LC-MS purity (UV): 98%

HRMS (ESI+): m/z calculated for $C_{42}H_{44}F_3N_8O_7S$ $[M+H]^+$: 861.3006; found: 861.2964.

*NK-11*

Prepared according to the general procedure (A-F), using the linker L11: 2-{1-[(tert-butoxy)carbonyl]azetidin-3-yl}acetic acid.

Procedure B was not performed.

Procedure C was performed using 500 µL anhydrous DCM, 250 µL TFA (33%).

Procedure D was performed using glycolic acid (1.3 eq), EDC·HCl (1.5 eq), and DIPEA (5 eq) relative to the product obtained in procedure C (free linker amine, 1eq).

Procedure F was performed using 60 eq of methyl sulfamoyl chloride, 20 eq DIPEA.

Overall yield (5 steps): 0.11 mg (0.45%).

LC-MS purity (UV): 97%

HRMS (ESI+): m/z calculated for $C_{41}H_{44}F_3N_8O_7S$ $[M+H]^+$: 849.3006; found: 849.3008.

*NK-12*

Prepared according to the general procedure (A-F), using the linker L12: 2-[(3S)-1-[(tert-butoxy)carbonyl]pyrrolidin-3-yl]acetic acid.

Procedure B was not performed.

Procedure C was performed using 500 µL anhydrous DCM, 250 µL TFA (33%).

Procedure D was performed using glycolic acid (1.3 eq), EDC·HCl (1.5 eq), and DIPEA (5 eq) relative to the product obtained in procedure C (free linker amine, 1eq).

Procedure F was performed using 40 eq of methyl sulfamoyl chloride, 20 eq DIPEA.

Overall yield (5 steps): 0.24 mg (1.7%).

LC-MS purity (UV): 96%

HRMS (ESI+): m/z calculated for $C_{42}H_{46}F_3N_8O_7S$ $[M+H]^+$: 863.3162; found: 863.3162.

*NK-13*

Prepared according to the general procedure (A-F), using the linker L13: (1r,3r)-3-{[(tert-butoxy)carbonyl]amino}cyclobutane-1-carboxylic acid.

Procedure B was performed.

Procedure C was performed using 500 µL anhydrous DCM, 300 µL TFA (38%).

Procedure F was performed using 30 eq of methyl sulfamoyl chloride, 30 eq DIPEA.

Overall yield (6 steps): 2.45 mg (3.4%).

LC-MS purity (UV): 100%

HRMS (ESI+): m/z calculated for $C_{41}H_{44}F_3N_8O_7S$ $[M+H]^+$: 849.3006; found: 849.2997.

*NK-14*

Prepared according to the general procedure (A-F), using the linker L14: (1s,3s)-3-{[(tert-butoxy)carbonyl]amino}cyclobutane-1-carboxylic acid.

This compound was prepared twice. Following an initial small-scale synthesis, a second, larger-scale synthesis was performed to obtain a sufficient amount of compound for characterization. The experimental details provided below correspond to the latter preparation.

Procedure B was not performed.

Procedure C was performed using 1 mL anhydrous DCM, 1 mL TFA (50%).

Procedure D was performed using glycolic acid (5 eq), EDC·HCl (5 eq), and DIPEA (10 eq) relative to the product obtained in procedure C (free linker amine, 1eq).

Procedure F was performed using 5 eq of methyl sulfamoyl chloride, 4 eq DIPEA.

Overall yield (5 steps): 4.06 mg (0.8%).

LC-MS purity (UV): 100%

HRMS (ESI+): m/z calculated for $C_{41}H_{44}F_3N_8O_7S$ $[M+H]^+$: 849.3006; found: 849.2999.

**$^1$H NMR** (500 MHz, DMSO-$d_6$): $\delta$ 9.06 (d, $J = 1.8\,Hz$, 1H), 8.49 (d, $J = 7.5\,Hz$, 1H), 7.98 (dd, $J = 9.2, 6.0\,Hz$, 1H), 7.85 (br, 1H), 7.47 (t, $J = 9.0\,Hz$, 1H), 7.40 (d, $J = 2.4\,Hz$, 1H), 7.18 (s, 1H), 5.29 (d, $J = 54.3\,Hz$, 1H), 4.68 (br, 1H), 4.60 (t, $J = 11.0\,Hz$, 1H), 4.45-4.44 (m, 2H), 4.38 (s, 2H), 4.23 (sext, $J = 8.3\,Hz$, 1H), 4.13 (d, $J = 10.4\,Hz$, 1H), 4.04 (d, $J = 10.4\,Hz$, 1H), 3.94 (d, $J = 3.4\,Hz$, 1H), 3.64-3.53 (m, 3H), 3.13-3.08 (m, 3H), 3.03 (s, 1H), 2.86-2.81 (m, 1H), 2.61 (s, 3H), 2.42-2.36 (m, 1H), 2.29-2.17 (m, 2H), 2.13 (br, 1H), 2.08-2.07 (m, 1H), 2.03-1.99 (m, 1H), 1.88-1.75 (m, 8H). **$^{13}$C NMR** (126 MHz, DMSO-$d_6$): $\delta$ 171.51, 169.71, 165.64, 164.88, 164.09, 163.79, 163.46, 161.50, 154.58, 151.98, 149.98, 149.94, 148.39, 148.30, 145.49, 145.38, 144.54, 144.49, 134.42, 132.96, 131.04, 130.97, 125.61, 123.35, 116.55, 116.34, 112.04, 111.66, 111.62, 104.37, 104.24, 99.06, 99.01, 97.68, 97.62, 91.98, 91.91, 75.29, 73.68, 72.34, 66.81, 61.82, 60.28, 60.14, 56.82,

54.18, 54.11, 51.64, 51.59, 42.96, 42.92, 42.76, 36.08, 33.77, 32.99, 30.56, 29.25, 27.68, 27.62, 25.96, 25.89, 25.58.

*NK-15*

Prepared according to the general procedure (A-F), using the linker L15: 4-{[(tert-butoxy)carbonyl](methyl)amino}butanoic acid.

Procedure B was performed.

Procedure C was performed using 500 µL anhydrous DCM, 450 µL TFA (47%).

Procedure F was performed using 20 eq of methyl sulfamoyl chloride, 10 eq DIPEA.

Overall yield (6 steps): 1.06 mg (1.7%).

LC-MS purity (UV): 100%

HRMS (ESI+): m/z calculated for $C_{41}H_{46}F_3N_8O_7S$ $[M+H]^+$: 851.3162; found: 851.3154.

*NK-16*

Prepared according to the general procedure (A-F), using the linker L16: 3-{[(tert-butoxy)carbonyl]amino}bicyclo[1.1.1]pentane-1-carboxylic acid.

Procedure B was performed.

Procedure C was performed using 500 µL anhydrous DCM, 450 µL TFA (47%).

Procedure F was performed using 20 eq of methyl sulfamoyl chloride, 10 eq DIPEA.

Overall yield (6 steps): 0.73 mg (1.2%).

LC-MS purity (UV): 100%

HRMS (ESI+): m/z calculated for $C_{42}H_{44}F_3N_8O_7S$ $[M+H]^+$: 861.3006; found: 861.2995.

*NK-17*

Prepared according to the general procedure (A-F), using the linker L17: 4-{[(tert-butoxy)carbonyl]amino}pentanoic acid.

Procedure B was performed.

Procedure C was performed using 500 µL anhydrous DCM, 125 µL TFA (20%).

Procedure F was performed using 40 eq of methyl sulfamoyl chloride, 40 eq DIPEA.

Overall yield (6 steps): 1.04 mg (1.4%).

LC-MS purity (UV): 100%

HRMS (ESI+): m/z calculated for $C_{41}H_{46}F_3N_8O_7S$ $[M+H]^+$: 851.3162; found: 851.3151.

*NK-18*

Prepared according to the general procedure (A-F), using the linker L18: 2-[(tert-butoxy)carbonyl]-2-azaspiro[3.3]heptane-6-carboxylic acid.

Procedure B was performed.

Procedure C was performed using 500 µL anhydrous DCM, 200 µL TFA (29%).

Procedure F was performed using 40 eq of methyl sulfamoyl chloride, 40 eq DIPEA.

Overall yield (6 steps): 0.46 mg (0.8%).

LC-MS purity (UV): 100%

HRMS (ESI+): m/z calculated for $C_{43}H_{46}F_3N_8O_7S$ $[M+H]^+$: 875.3162; found: 875.3143.

*NK-19*

Prepared according to the general procedure (A-F), using the linker L19: 2-{1-[(tert-butoxy)carbonyl]-3-methylazetidin-3-yl}acetic acid.

Procedure B was performed.

Procedure C was performed using 300 µL anhydrous DCM, 50 µL TFA (14%).

Procedure F was performed using 2.5 eq of methyl sulfamoyl chloride.

Overall yield (6 steps): 0.1 mg (0.2%).

LC-MS purity (UV): 80%

HRMS (ESI+): m/z calculated for $C_{42}H_{46}F_3N_8O_7S$ $[M+H]^+$: 863.3162; found: 863.3160.

*NK-20*

Prepared according to the general procedure (A-F), using the linker L20: (1R,3S,4R)-3-{[(tert-butoxy)carbonyl]amino}-4-hydroxycyclopentane-1-carboxylic acid.

Procedure B was not performed.

Procedure C was performed using 500 µL anhydrous DCM, 75 µL TFA (13%).

Procedure F was performed using 3 eq of methyl sulfamoyl chloride.

Overall yield (5 steps): 0.66 mg (0.96%).

LC-MS purity (UV): 100%

HRMS (ESI+): m/z calculated for $C_{42}H_{46}F_3N_8O_8S$ $[M+H]^+$: 879.3111; found: 879.3097.

*NK-21*

Prepared according to the general procedure (A-F), using the linker L21: (1R,3S,4S)-3-{[(tert-butoxy)carbonyl]amino}-4-hydroxycyclopentane-1-carboxylic acid.

Procedure B was performed.

Procedure C was performed using 400 µL anhydrous DCM, 100 µL TFA (20%).

Procedure F was performed using 4 eq of methyl sulfamoyl chloride.

Overall yield (6 steps): 0.52 mg (0.75%).

LC-MS purity (UV): 99%

HRMS (ESI+): m/z calculated for $C_{42}H_{46}F_3N_8O_8S$ $[M+H]^+$: 879.3111; found: 879.3102.

*NK-22*

Prepared according to the general procedure (A-F), using the linker L22: (2R,4S)-1-[(tert-butoxy)carbonyl]-4-({[(9H-fluoren-9-yl)methoxy]carbonyl}amino)pyrrolidine-2-carboxylic acid.

In Procedure A, the product was obtained following spontaneous Fmoc deprotection under the reaction conditions, without an additional deprotection step.

Procedures B and C were not performed.

Procedure F was performed using 9 eq of methyl sulfamoyl chloride, followed by the addition of 10 µL HCl 37% directly to the reaction mixture- Boc deprotection.

Overall yield (4 steps): 1.53 mg (0.96%).

LC-MS purity (UV): 100%

HRMS (ESI+): m/z calculated for $C_{41}H_{45}F_3N_9O_7S$ $[M+H]^+$: 864.3115; found: 864.3109.

*NK-23*

Prepared according to the general procedure (A-F), using the linker L23: (1s,3s)-3-{[(tert-butoxy)carbonyl](methyl)amino}cyclobutane-1-carboxylic acid.

Procedure B was not performed.

Procedure C was performed using 300 µL anhydrous DCM, 100 µL TFA (25%).

Procedure F was performed using 4 eq of methyl sulfamoyl chloride.

Overall yield (5 steps): 5.09 mg (3.5%).

LC-MS purity (UV): 100%

HRMS (ESI+): m/z calculated for $C_{42}H_{46}F_3N_8O_7S$ $[M+H]^+$: 863.3162; found: 863.3149.

*NK-24*

Prepared according to the general procedure (A-F), using the linker L24: (1s,3s)-3-{[(tert-butoxy)carbonyl]amino}-1-hydroxycyclobutane-1-carboxylic acid.

Procedure B was not performed.

Procedure C was performed using 400 µL anhydrous DCM, 65 µL TFA (14%).

Procedure F was performed using 10 eq of methyl sulfamoyl chloride.

Overall yield (5 steps): 0.82 mg (0.6%).

LC-MS purity (UV): 95%

HRMS (ESI+): m/z calculated for $C_{41}H_{44}F_3N_8O_8S$ $[M+H]^+$: 865.2955; found: 865.2947.

*NK-25*

Prepared according to the general procedure (A-F), using the linker L25: 3-{[(tert-butoxy)carbonyl]amino}benzoic acid.

This compound was prepared twice. Following an initial small-scale synthesis, a second, larger-scale synthesis was performed to obtain a sufficient amount of compound for characterization. The experimental details provided below correspond to the latter preparation.

Procedure B was performed.

Procedure C was performed using 1 mL anhydrous DCM, 1 mL TFA (50%).

Procedure D was performed using glycolic acid (13 eq), EDC·HCl (13 eq), and DIPEA (20 eq) relative to the product obtained in procedure C (free linker amine, 1eq), at 50℃.

Procedure F was performed using 6.6 eq of methyl sulfamoyl chloride.

Overall yield (6 steps): 1.63 mg (0.2%).

LC-MS purity (UV): 100%

HRMS (ESI+): m/z calculated for $C_{43}H_{42}F_3N_8O_7S$ $[M+H]^+$: 871.2849; found: 871.2840.

**$^1$H NMR** (500 MHz, DMSO-$d_6$): $\delta$ 10.36 (s, 1H), 9.08 (s, 1H), 8.00-7.97 (m, 2H), 7.93 (s, 1H), 7.70 (d, $J = 8.2\,Hz$, 1H), 7.49-7.45 (m, 2H), 7.40 (d, $J = 2.5\,Hz$, 1H), 7.33 (d, $J = 7.7\,Hz$, 1H), 7.18 (s, 1H), 5.28 (d, $J = 53.8\,Hz$, 1H), 4.87 (br, 1H), 4.67 (s, 2H), 4.58 (br, 1H), 4.42 (br, 1H), 4.29 (br, 1H), 4.13 (dd, $J = 10.3, 2.6\,Hz$, 1H), 4.04 (d, $J = 12.4\,Hz$, 1H), 3.94 (s, 1H), 3.82-3.75 (m, 2H),

3.08 (d, $J = 12.0\ Hz$, 2H), 3.02 (s, 1H), 2.85-2.81 (m, 1H), 2.64 (s, 3H), 2.13 (m, 1H), 2.07 (br, 1H), 2.01 (br, 1H), 1.91-1.78 (m, 9H). **$^{13}C$ NMR** (126 MHz, DMSO-$d_6$): $\delta$ 167.28, 164.99, 164.08, 163.45, 161.49, 154.60, 148.40, 144.52, 138.79, 136.30, 132.96, 129.61, 125.59, 123.33, 121.81, 119.12, 116.55, 116.35, 112.04, 111.65, 104.37, 104.23, 97.64, 75.27, 73.71, 72.31, 67.12, 60.30, 56.82, 42.96, 42.76, 36.08, 29.30, 25.57.

*NK-26*

Prepared according to the general procedure (A-F), using the linker L26: 3-{[(tert-butoxy)carbonyl]amino}-4-methoxybenzoic acid.

Procedure B was not performed.

Procedure C was performed using 500 µL anhydrous DCM, 150 µL TFA (23%).

Procedure D was performed using glycolic acid (5 eq), EDC·HCl (5 eq), and DIPEA (10 eq) relative to the product obtained in procedure C (free linker amine, 1eq).

Procedure F was performed using 2.6 eq of methyl sulfamoyl chloride.

Overall yield (5 steps): 1.18 mg (0.8%).

LC-MS purity (UV): 99%

HRMS (ESI+): m/z calculated for $C_{44}H_{44}F_3N_8O_8S$ $[M+H]^+$: 901.2955; found: 901.2935.

*NK-27*

Prepared according to the general procedure (A-F), using the linker L27: 1-[(tert-butoxy)carbonyl]-2,3-dihydro-1H-indole-6-carboxylic acid.

Procedure B was not performed.

Procedure C was performed using 500 µL anhydrous DCM, 150 µL TFA (23%).

Procedure D was performed using glycolic acid (5 eq), EDC·HCl (5 eq), and DIPEA (10 eq) relative to the product obtained in procedure C (free linker amine, 1eq).

Procedure F was performed using 5 eq of methyl sulfamoyl chloride.

Overall yield (5 steps): 1.48 mg (1%).

LC-MS purity (UV): 98%

HRMS (ESI+): m/z calculated for $C_{45}H_{44}F_3N_8O_7S$ $[M+H]^+$: 897.3006; found: 897.2992.

*NK-28*

Prepared according to the general procedure (A-F), using the linker L28: 5-{[(tert-butoxy)carbonyl]amino}-2-methylbenzoic acid.

Procedure B was not performed.

Procedure C was performed using 500 µL anhydrous DCM, 250 µL TFA (33%).

Procedure F was performed using 2.6 eq of methyl sulfamoyl chloride.

Overall yield (5 steps): 2.95 mg (2.5%).

LC-MS purity (UV): 100%

HRMS (ESI+): m/z calculated for $C_{44}H_{44}F_3N_8O_7S$ $[M+H]^+$: 885.3006; found: 885.2993.

*NK-29*

Prepared according to the general procedure (A-F), using the linker L29: 5-{[(tert-butoxy)carbonyl]amino}-2,3-dimethylbenzoic acid.

Procedure B was not performed.

Procedure C was performed using 500 µL anhydrous DCM, 150 µL TFA (23%).

Procedure F was performed using 2.6 eq of methyl sulfamoyl chloride.

Overall yield (5 steps): 2.71 mg (2.4%).

LC-MS purity (UV): 100%

HRMS (ESI+): m/z calculated for $C_{45}H_{46}F_3N_8O_7S$ $[M+H]^+$: 899.3162; found: 899.3141.

*NK-30*

Prepared according to the general procedure (A-F), using the linker L30: 5-{[(tert-butoxy)carbonyl]amino}-2-(2,2,2-trifluoroethoxy)benzoic acid.

Procedure B was not performed.

Procedure C was performed using 500 µL anhydrous DCM, 200 µL TFA (29%).

Procedure F was performed using 2.6 eq of methyl sulfamoyl chloride.

Overall yield (5 steps): 1.1 mg (1.1%).

LC-MS purity (UV): 100%

HRMS (ESI+): m/z calculated for $C_{45}H_{43}F_6N_8O_8S$ $[M+H]^+$: 969.2829; found: 969.2800.

*NK-31*

Prepared according to the general procedure (A-F), using the linker L31: 3-{[(tert-butoxy)carbonyl]amino}-5-(morpholin-4-yl)benzoic acid.

This compound was prepared twice. Following an initial small-scale synthesis, a second, larger-scale synthesis was performed to obtain a sufficient amount of compound for characterization. The experimental details provided below correspond to the latter preparation.

Procedure B was performed.

Procedure C was performed using 1 mL anhydrous DCM, 1 mL TFA (50%).

Procedure D was performed using glycolic acid (15 eq), EDC·HCl (15 eq), and DIPEA (25 eq) relative to the product obtained in procedure C (free linker amine, 1eq), at 50℃.

Procedure F was performed using 9 eq of methyl sulfamoyl chloride, 5 eq of DIPEA.

Overall yield (6 steps): 1.26 mg (0.3%).

LC-MS purity (UV): 100%

HRMS (ESI+): m/z calculated for $C_{47}H_{49}F_3N_9O_8S$ $[M+H]^+$: 956.3377; found: 956.3377.

**$^1$H NMR** (500 MHz, DMSO-$d_6$): $\delta$ 10.19 (s, 1H), 9.08 (s, 1H), 8.00-7.97 (m, 2H), 7.47 (t, $J = 9.0\ Hz$, 1H), 7.40 (d, $J = 2.5\ Hz$, 1H), 7.35 (s, 1H), 7.30 (s, 1H), 7.18 (s,1H), 6.85 (s, 1H), 5.28 (d, $J = 53.6\ Hz$, 1H), 4.84 (br, 1H), 4.63 (s, 2H), 4.29-4.26 (m, 1H), 4.13 (dd, $J = 10.4, 2.4\ Hz$, 1H), 4.04 (d, $J = 10.4\ Hz$, 1H), 3.94 (br, 1H), 3.77-3.75 (m, 6H), 3.16-3.14 (m, 4H), 3.10-3.07 (m, 2H), 3.03 (s, 1H), 2.85-2.81 (m, 1H), 2.64 (s, 3H), 2.13 (m, 1H), 2.07 (br, 1H), 2.03-2.01 (m, 1H), 1.90-1.78 (m, 9H). **$^{13}$C NMR** (126 MHz, DMSO-$d_6$): $\delta$ 167.70, 165.64, 164.87, 164.08, 163.45, 161.49, 154.59, 152.01, 151.91, 149.96, 148.41, 144.50, 144.44, 139.54, 137.08, 134.39, 132.96, 131.04, 125.57, 123.33, 116.54, 116.34, 112.03, 111.64, 109.95, 109.75, 107.88, 104.36, 104.23, 99.07, 97.63, 92.00, 75.27, 73.71, 72.31, 67.17, 66.46, 60.33, 60.17, 56.82, 48.59, 36.08, 29.30, 25.57.

*NK-32*

Prepared according to the general procedure (A-F), using the linker L32: 5-{[(tert-butoxy)carbonyl]amino}-2-fluoro-3-(trifluoromethyl)benzoic acid.

Procedure B was not performed.

Procedure C was performed using 1 mL anhydrous DCM, 400 μL TFA (29%).

Procedure F was performed using 5 eq of methyl sulfamoyl chloride.

Overall yield (5 steps): 0.83 mg (0.8%).

LC-MS purity (UV): 100%

HRMS (ESI+): m/z calculated for $C_{44}H_{40}F_7N_8O_7S$ $[M+H]^+$: 957.2629; found: 957.2618.

*NK-33*

Prepared according to the general procedure (A-F), using the linker L33: 3-{[(tert-butoxy)carbonyl]amino}-5-methanesulfonylbenzoic acid.

Procedure B was not performed.

Procedure C was performed using 1 mL anhydrous DCM, 400 µL TFA (29%).

Procedure F was performed using 8 eq of methyl sulfamoyl chloride.

Overall yield (5 steps): 0.25 mg (0.25%).

LC-MS purity (UV): 100%

HRMS (ESI+): m/z calculated for $C_{44}H_{44}F_3N_8O_9S_2$ $[M+H]^+$: 949.2625; found: 949.2617.

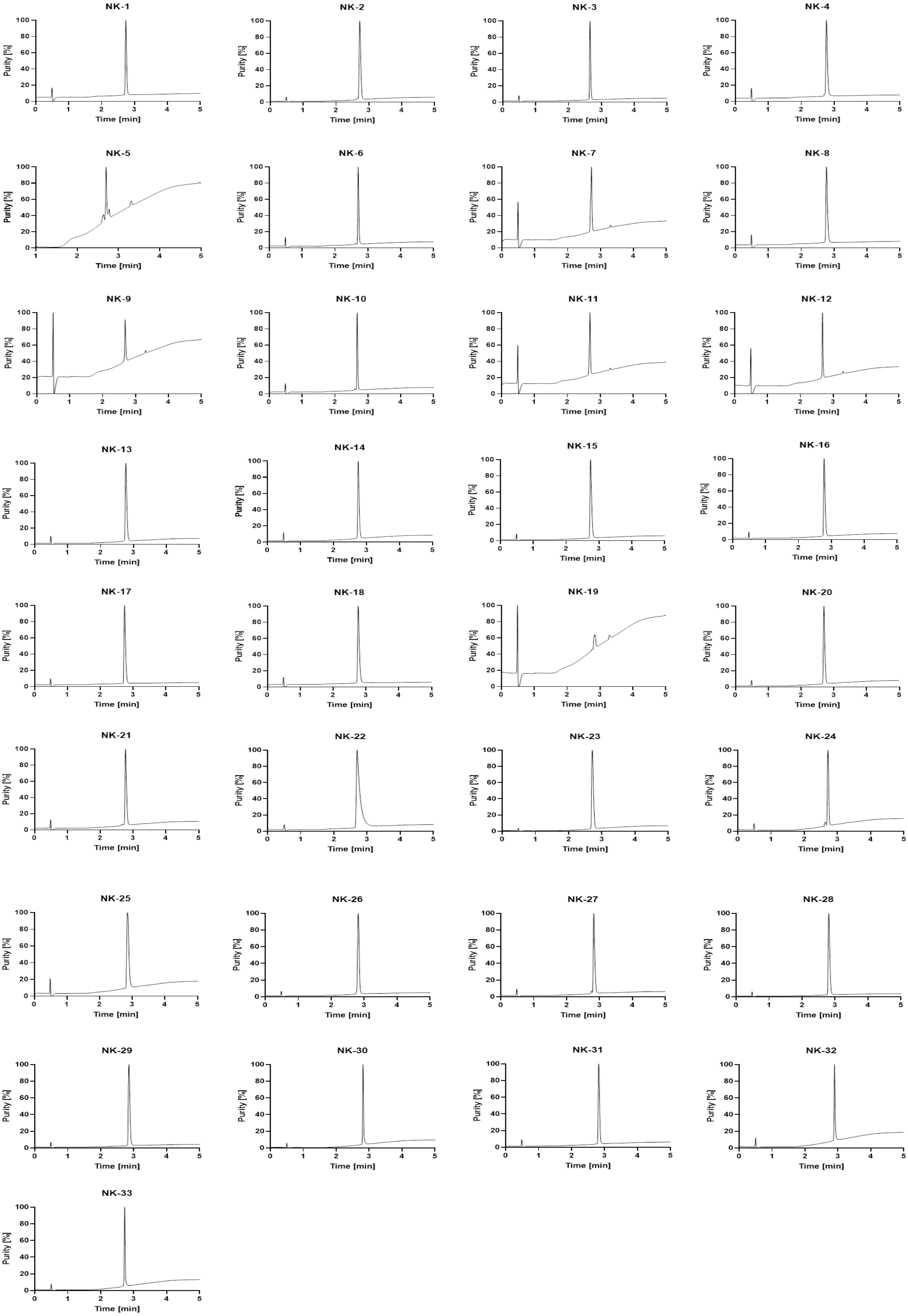


**Figure S20. LC-MS analytical data for compounds NK-1-NK-33.** Total absorbance UV chromatograms (220–480 nm) obtained from LC–MS analysis are shown for each compound.

### E. NMR Spectra

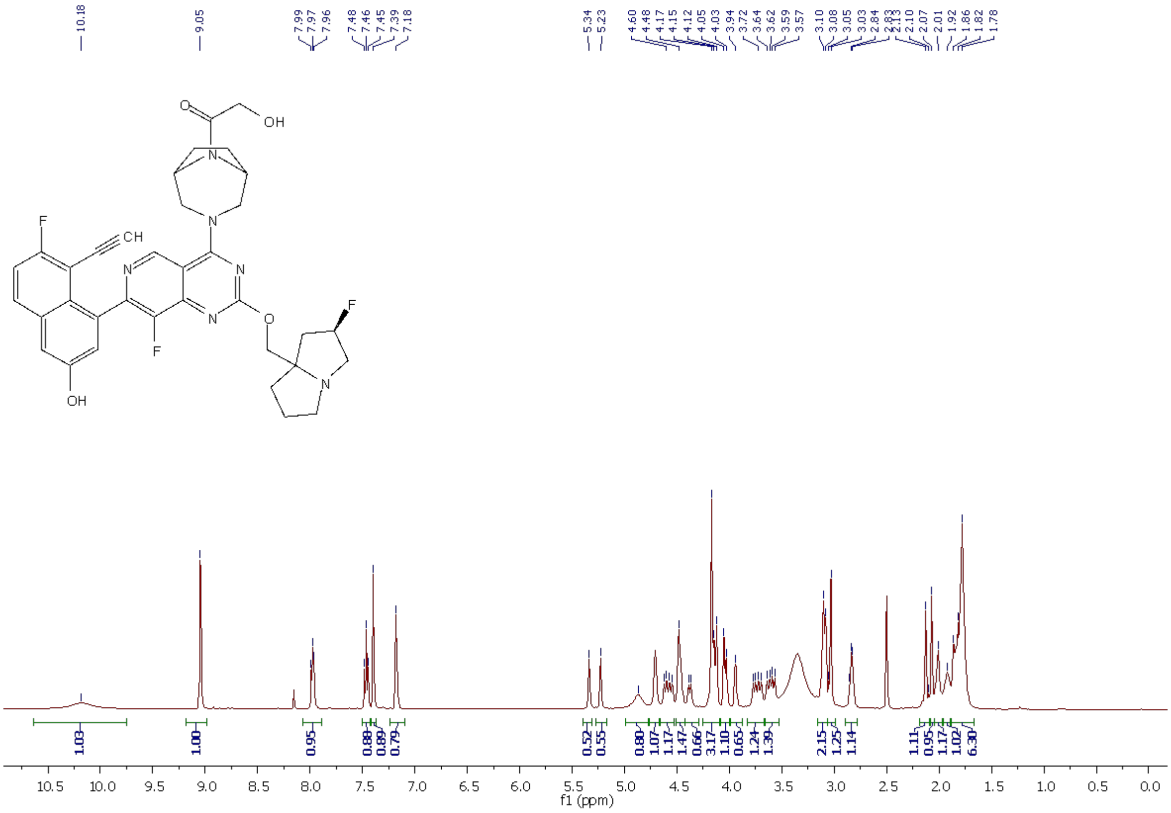


**$^1H$ NMR of pre-1.**

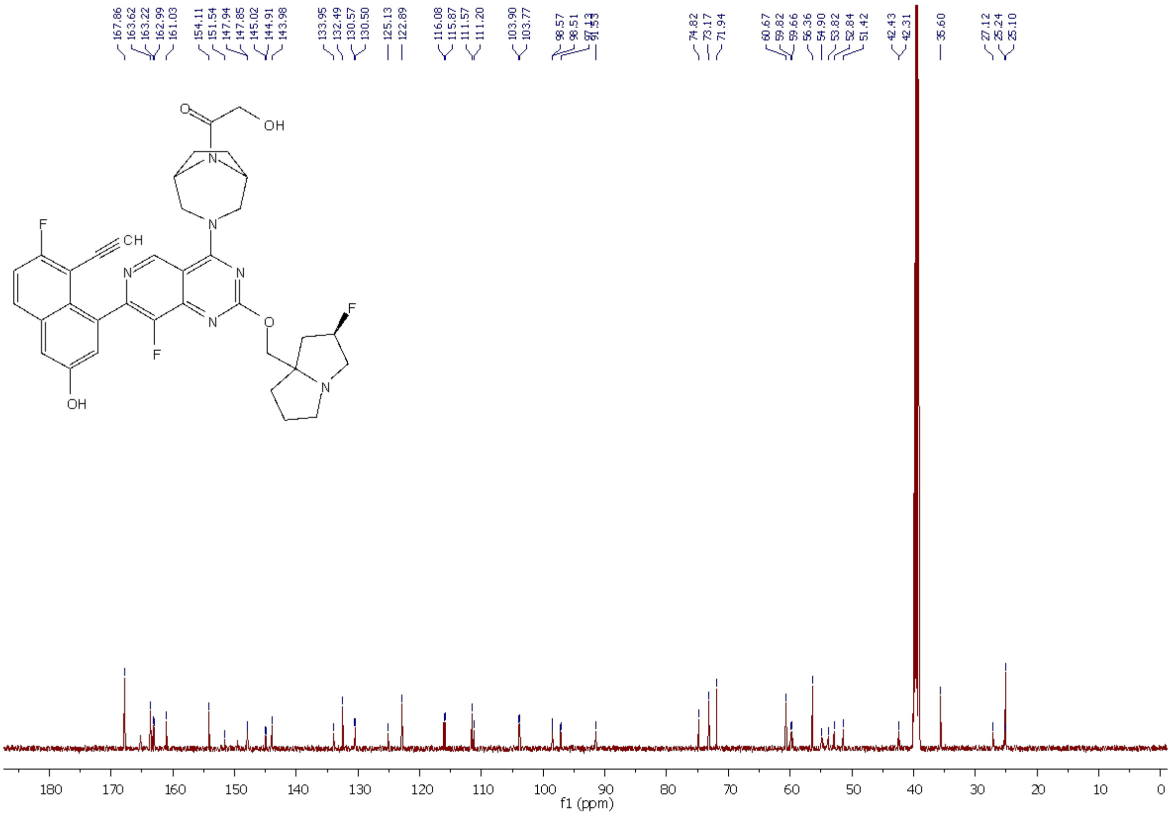


**$^{13}C$ NMR of pre-1.**

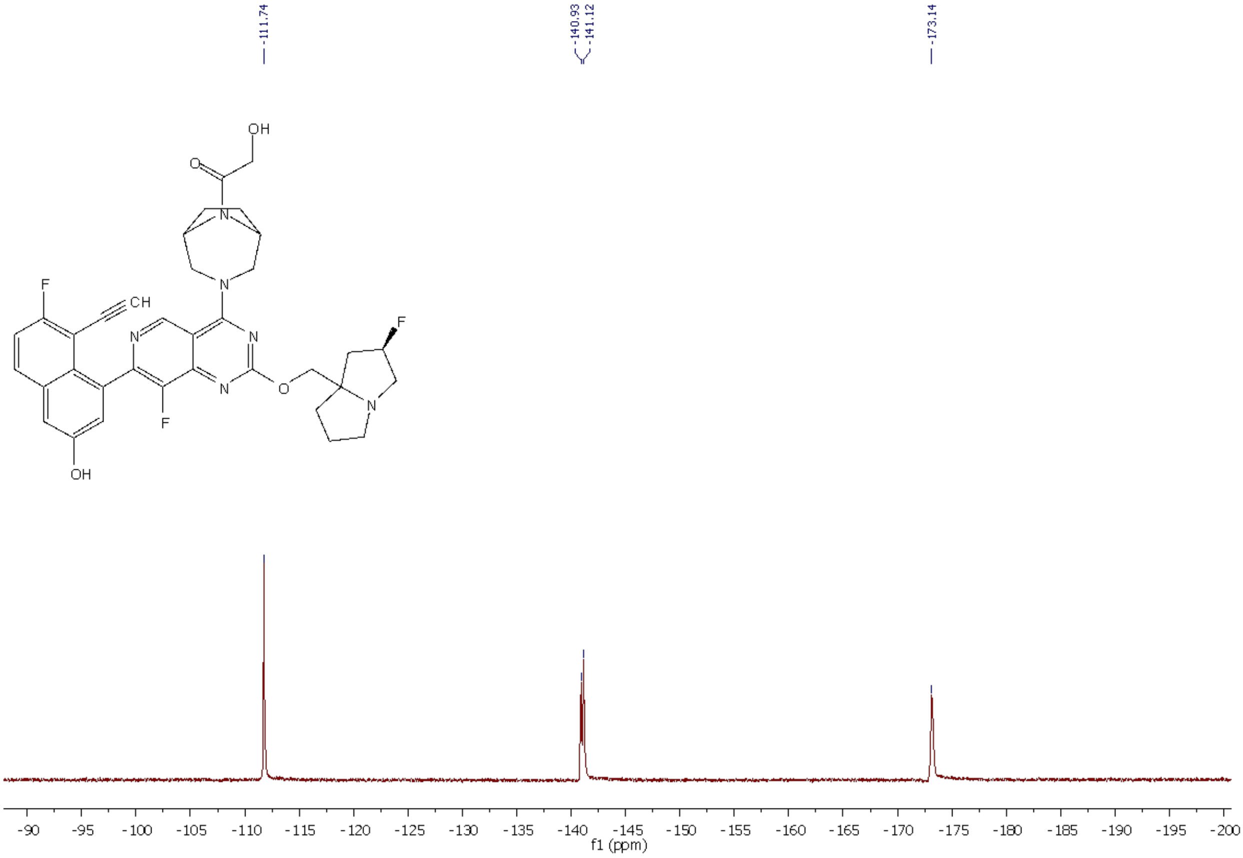


**$^{19}F$ NMR of pre-1.**

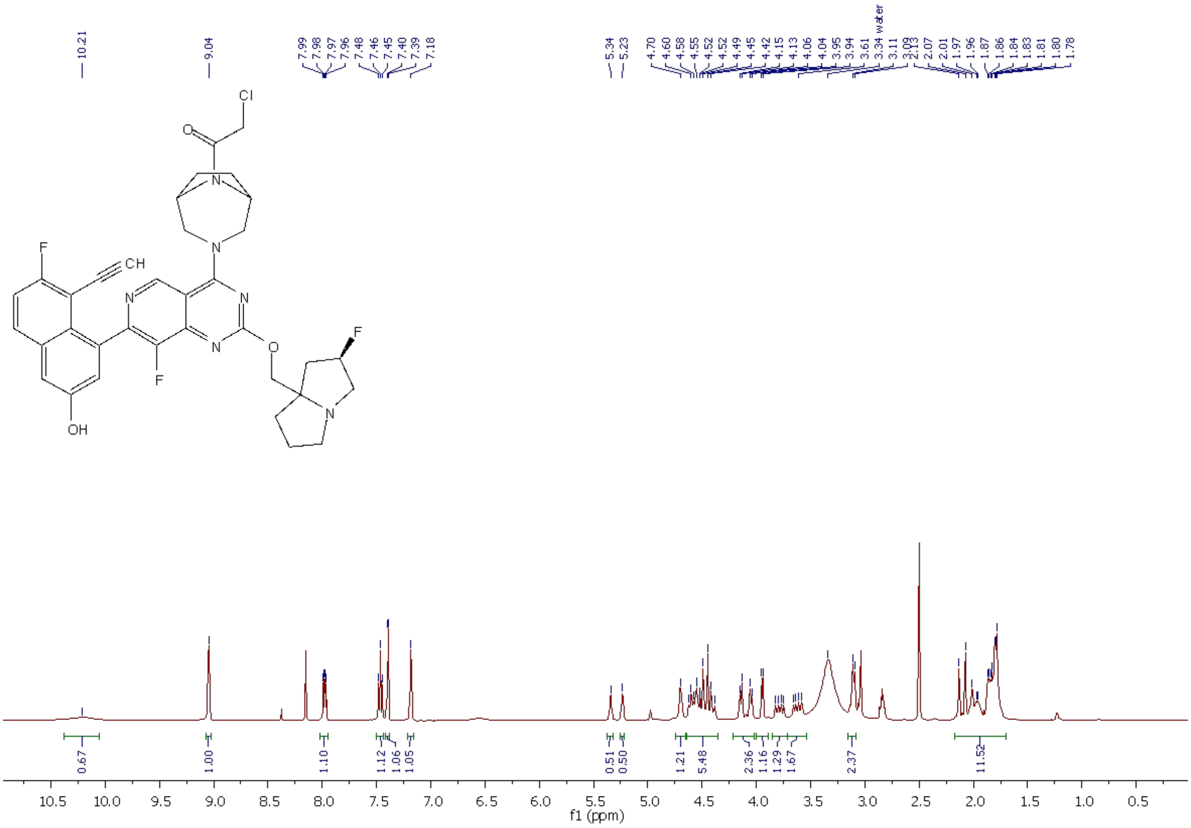


**$^{1}H$ NMR of DR-1.**

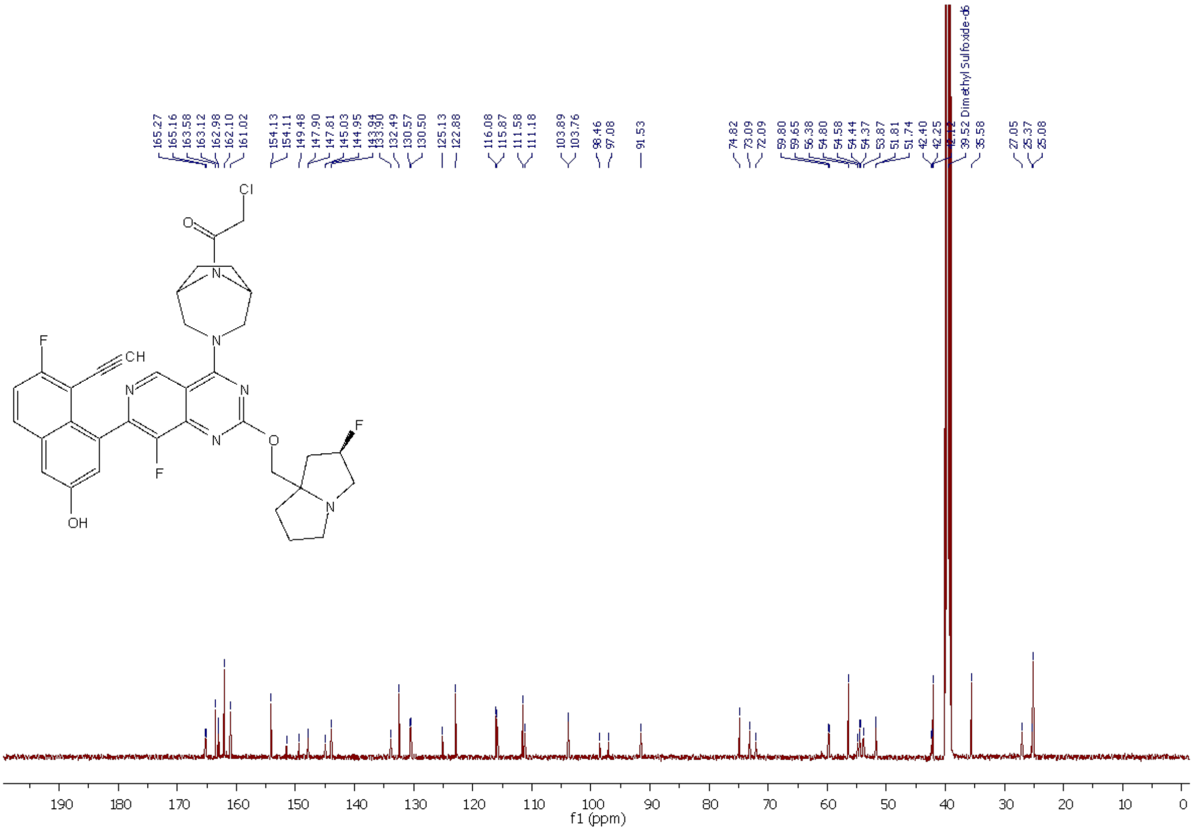


**$^{13}C$ NMR of DR-1.**

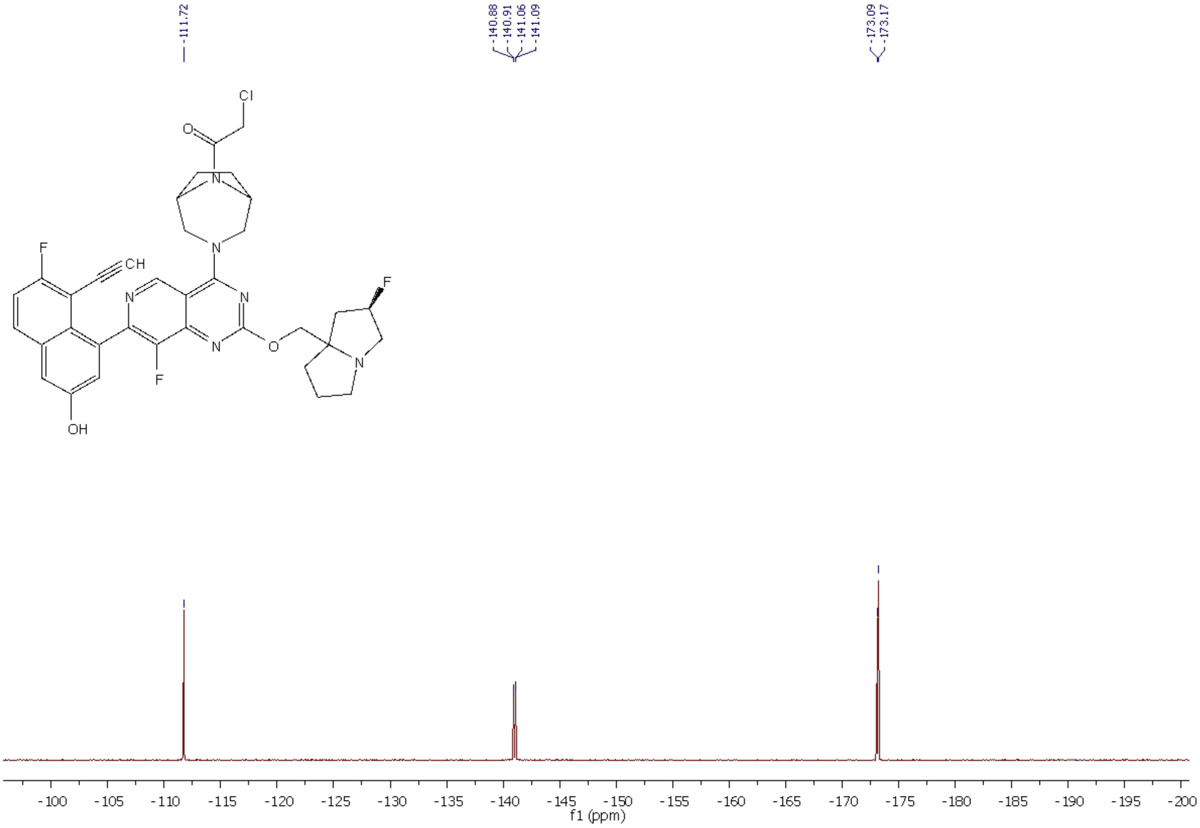


**$^{19}F$ NMR of DR-1.**

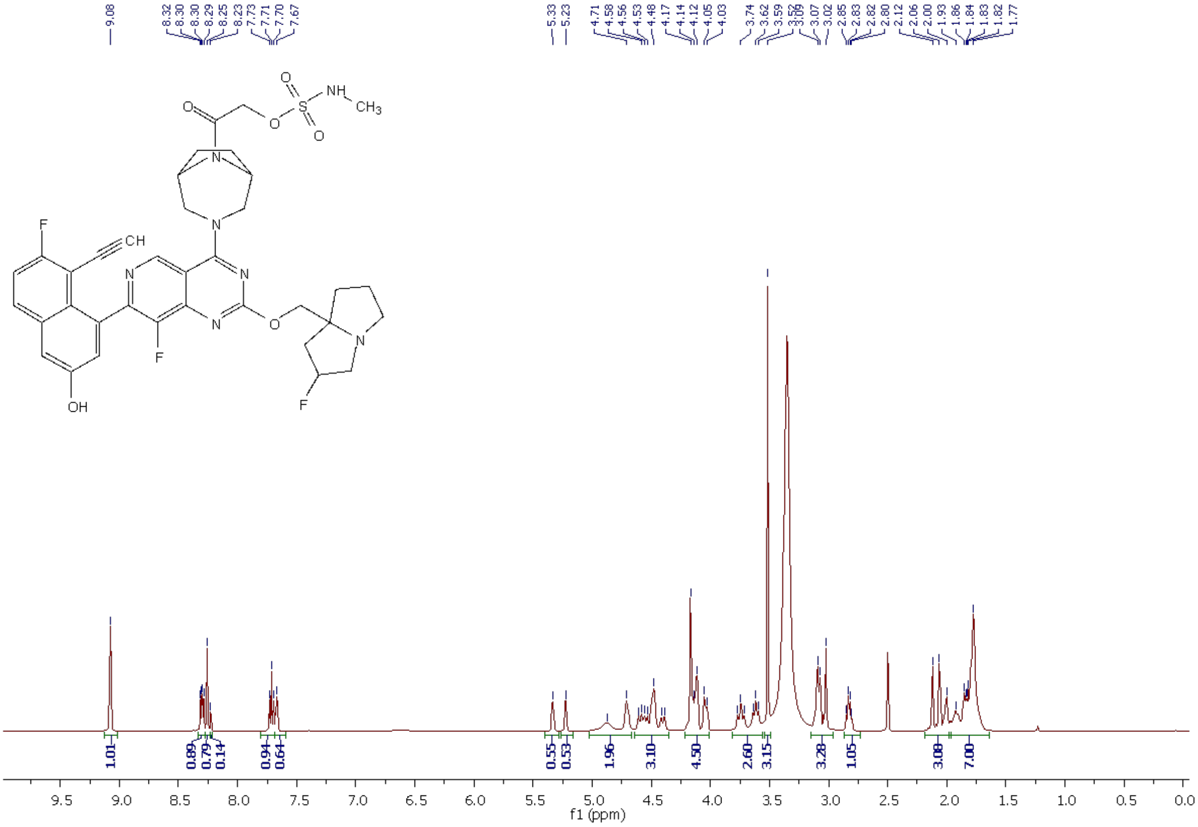


**$^{1}H$ NMR of DR-2.**

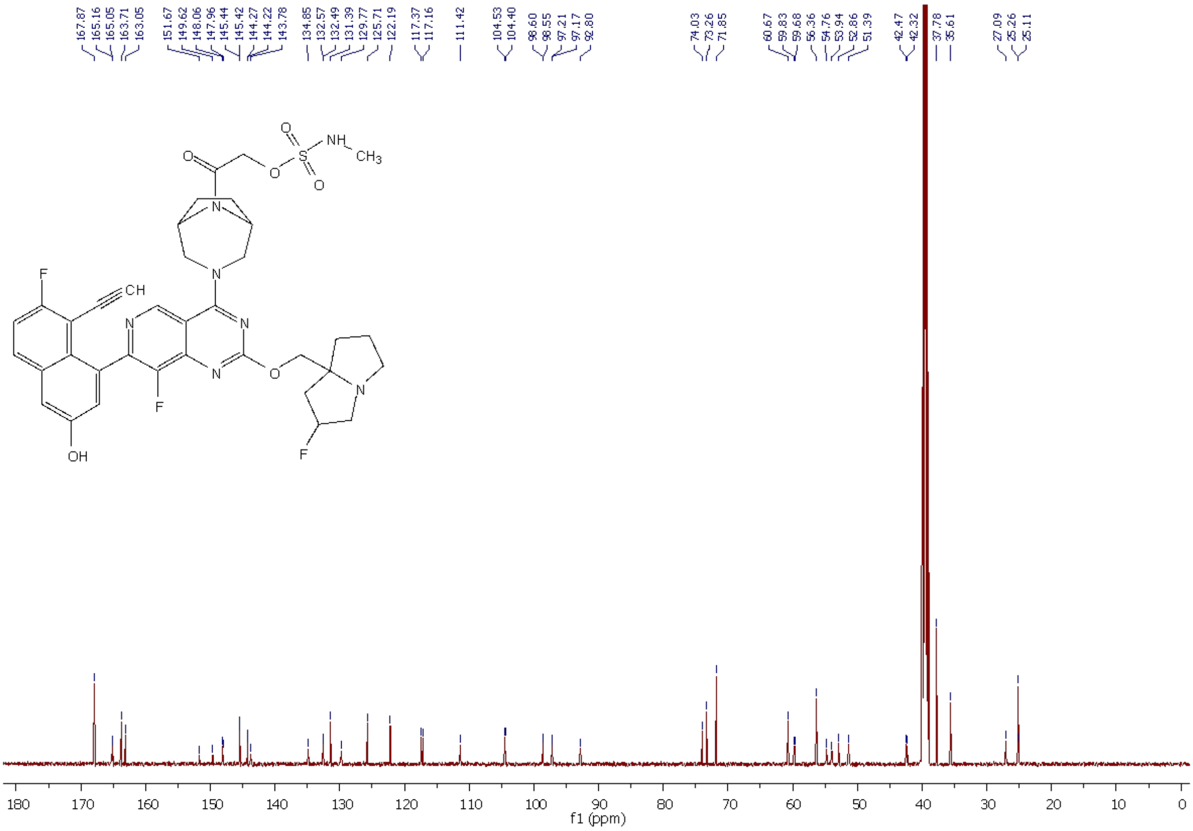


**$^{13}C$ NMR of DR-2.**

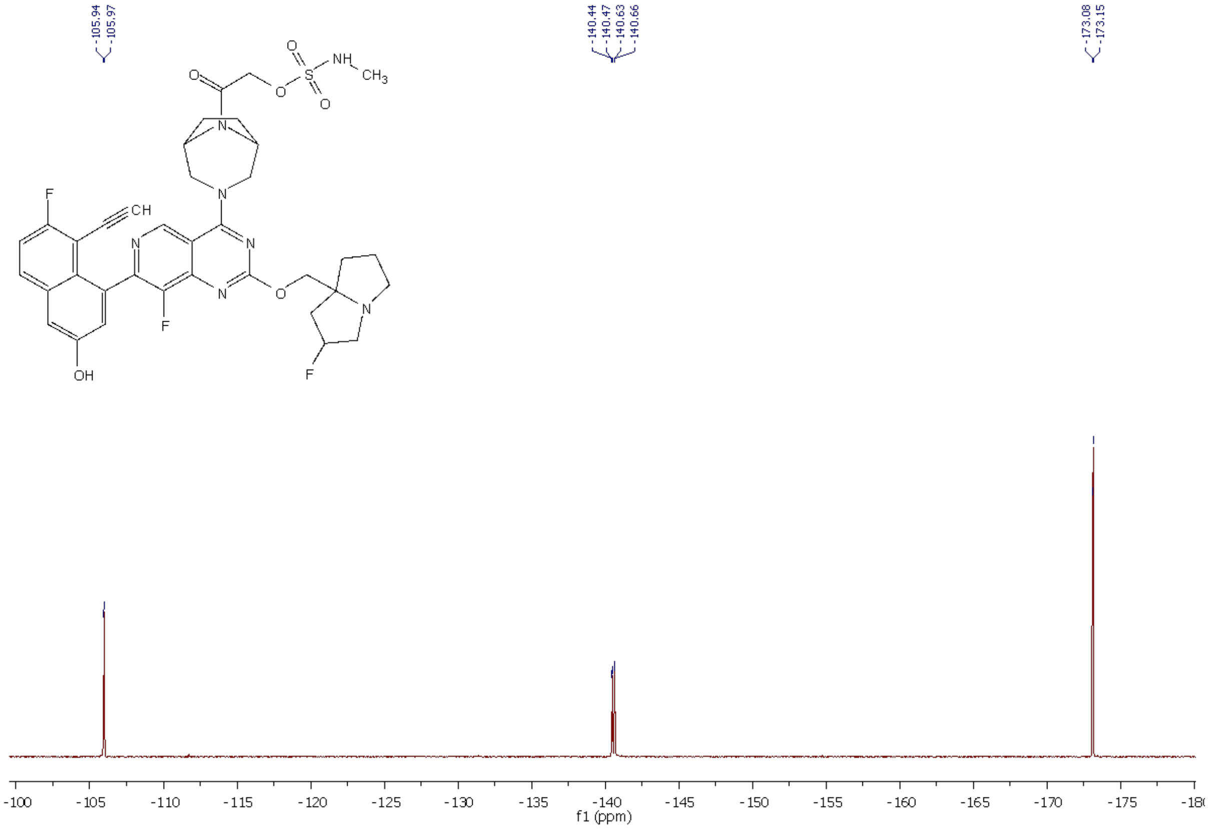


**$^{19}F$ NMR of DR-2.**

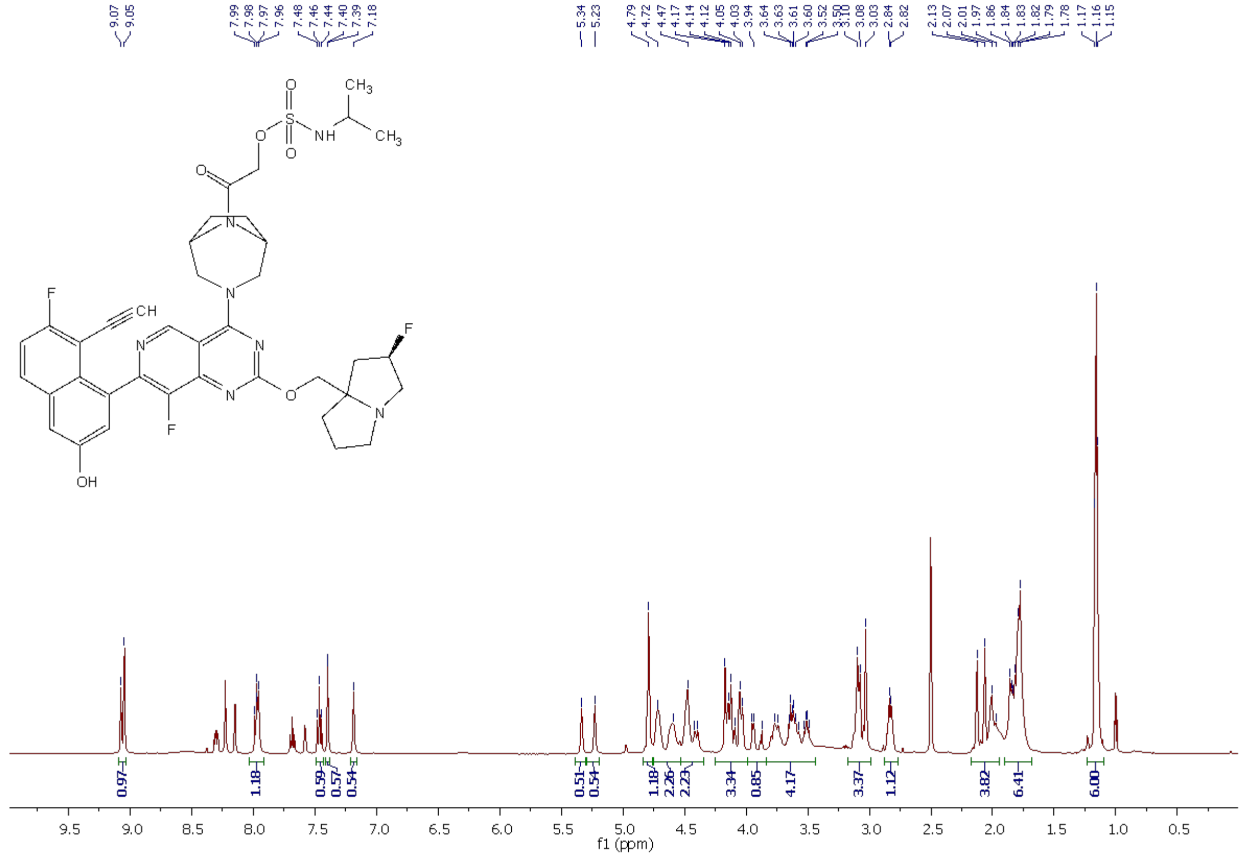


**$^{1}H$ NMR of DR-3.**

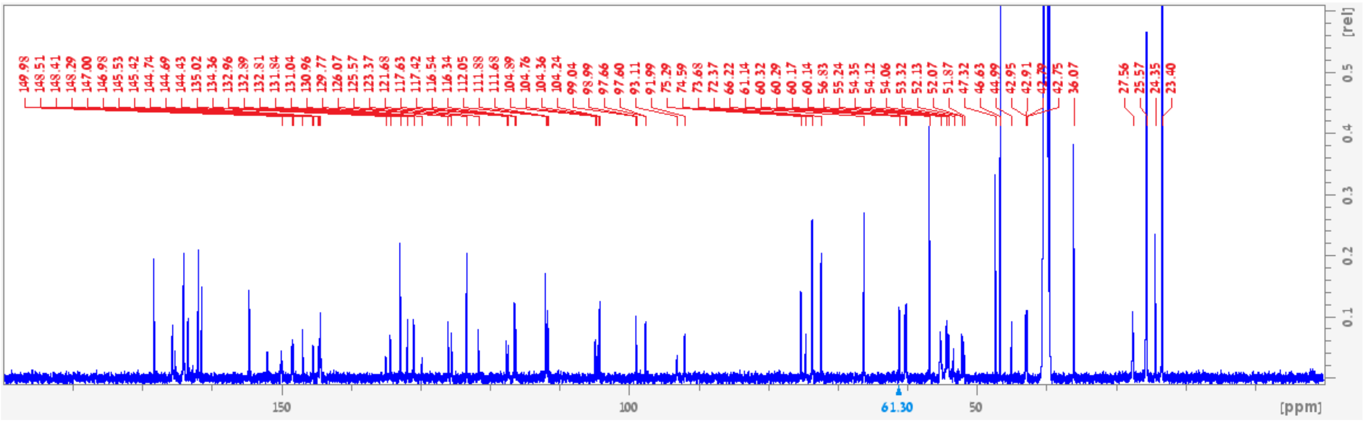


**$^{13}C$ NMR of DR-3.**

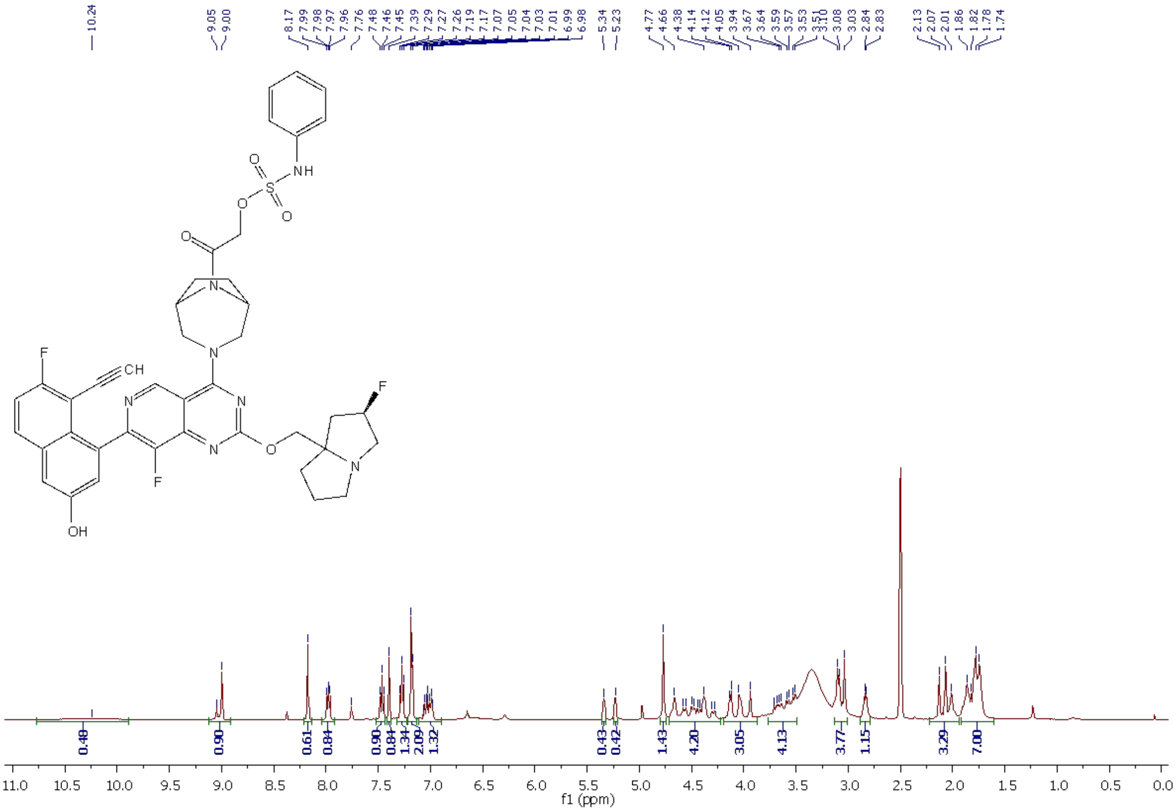


**$^{1}H$ NMR of DR-4.**

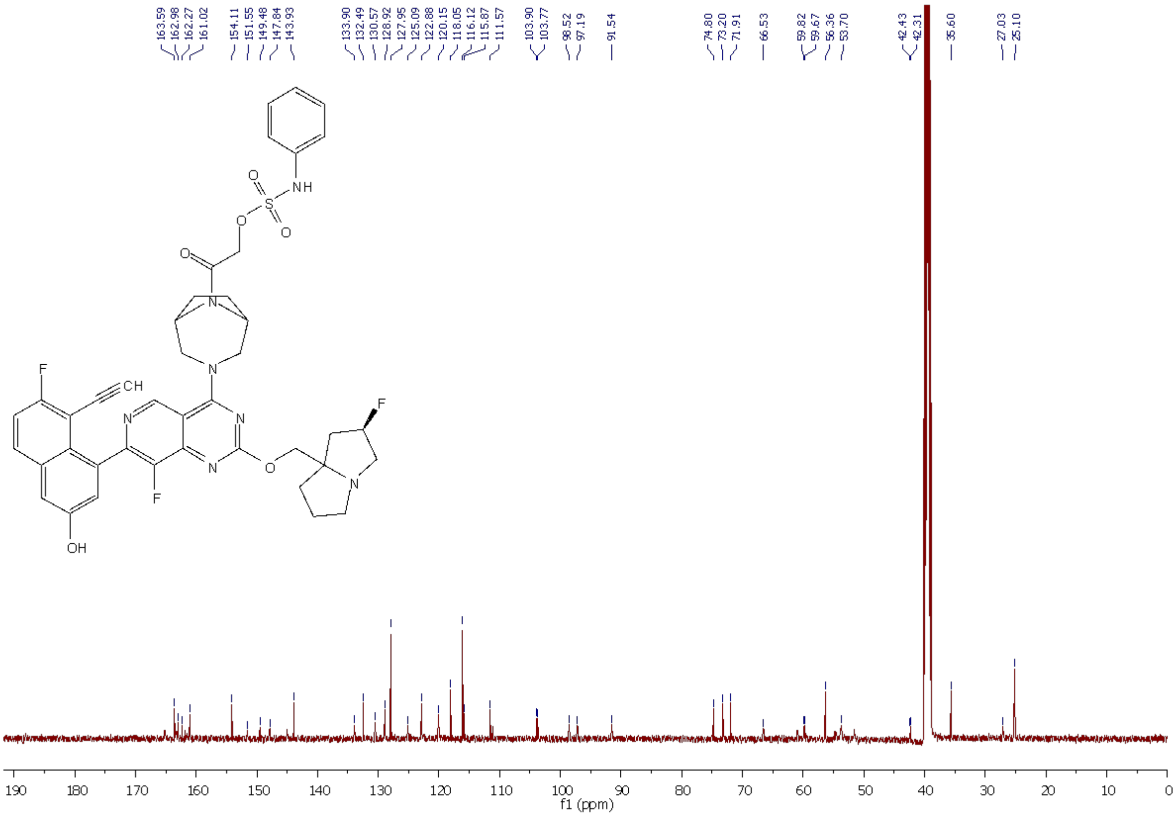


**$^{13}C$ NMR of DR-4.**

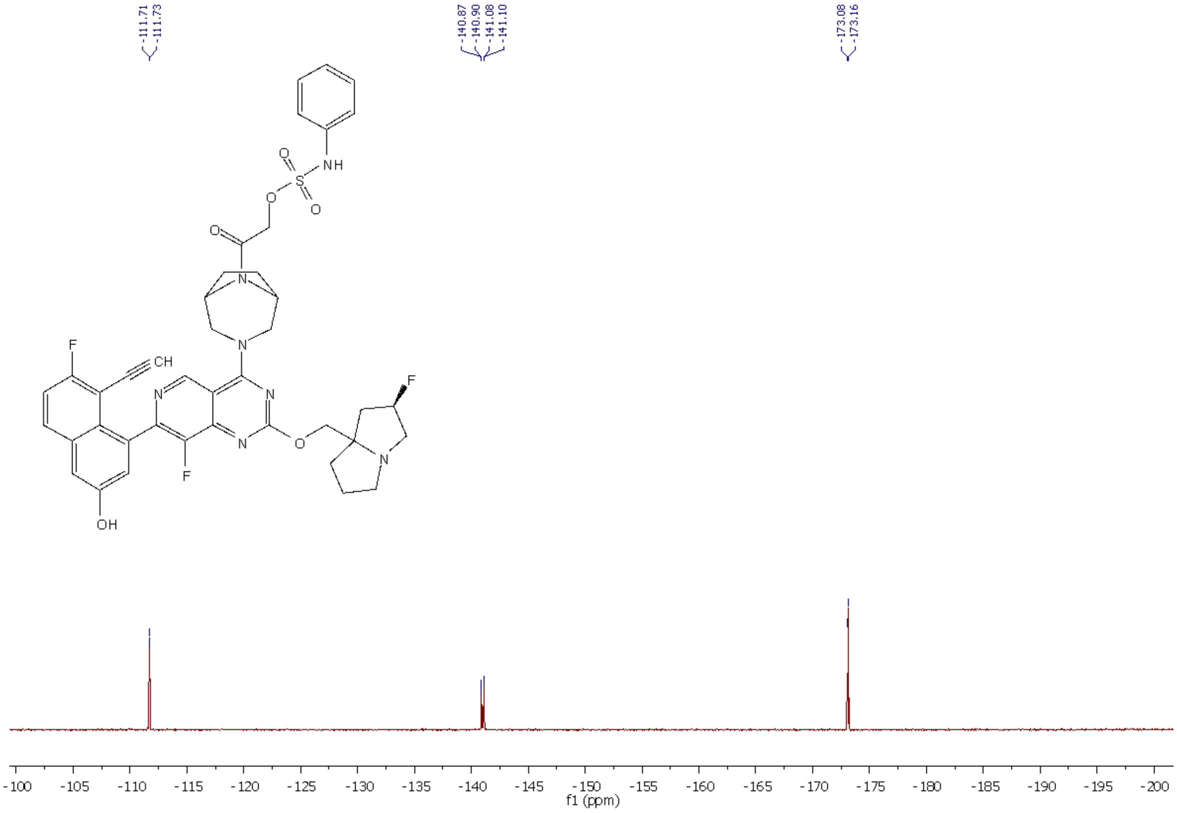


**$^{19}F$ NMR of DR-4.**

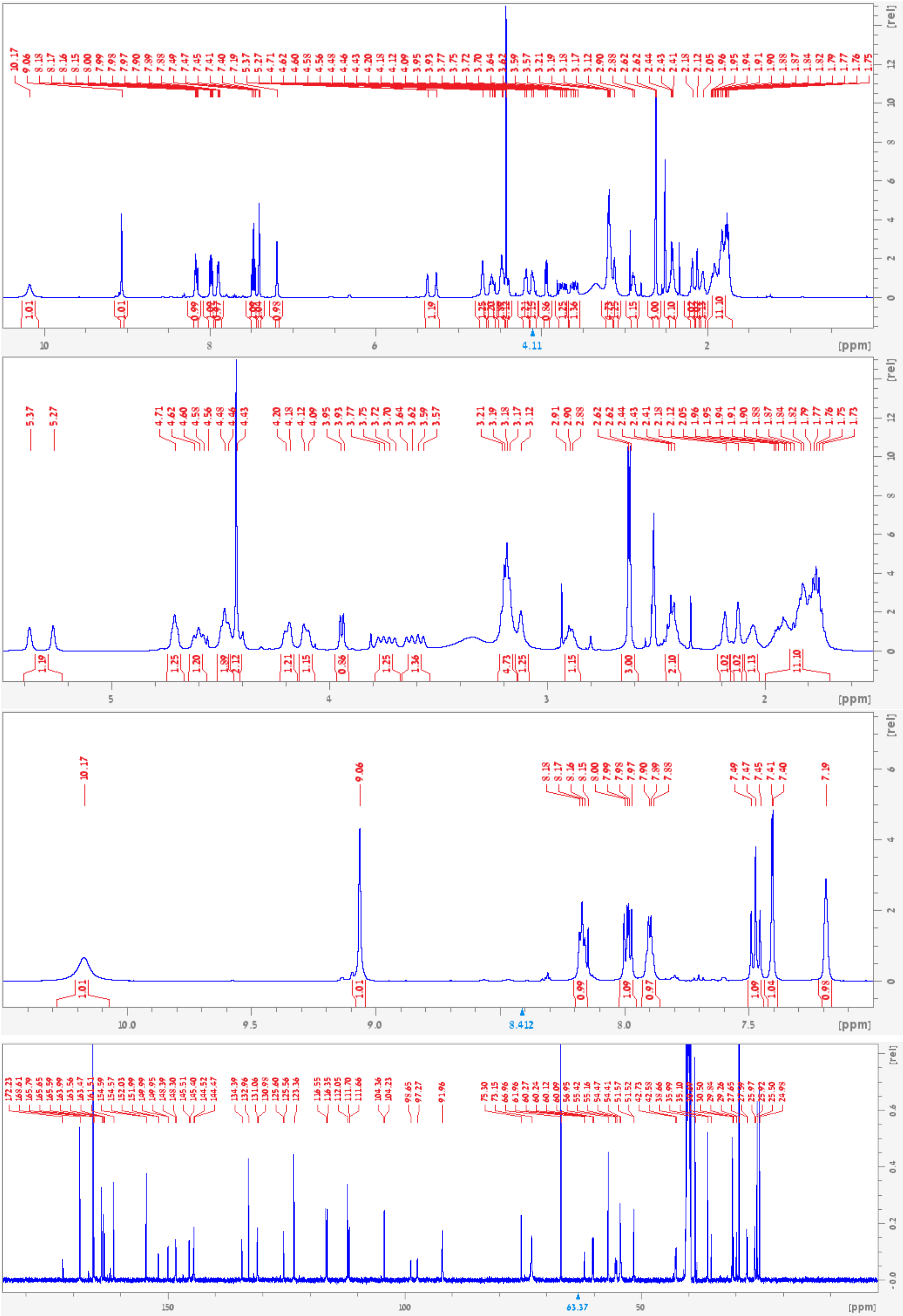


$^1H$ and $^{13}C$ NMR spectra of **NK-3**

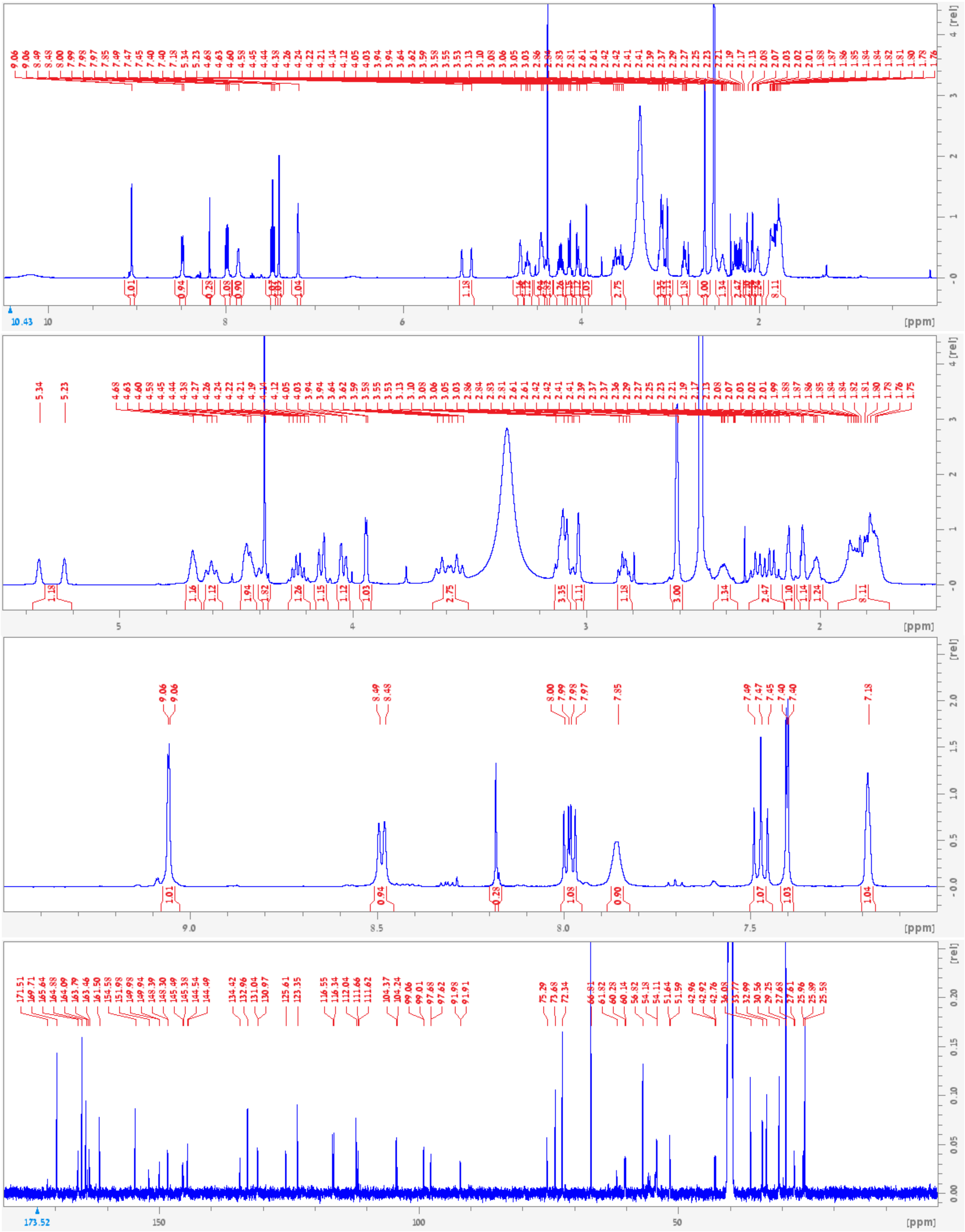


$^1H$ and $^{13}C$ NMR spectra of **NK-14**

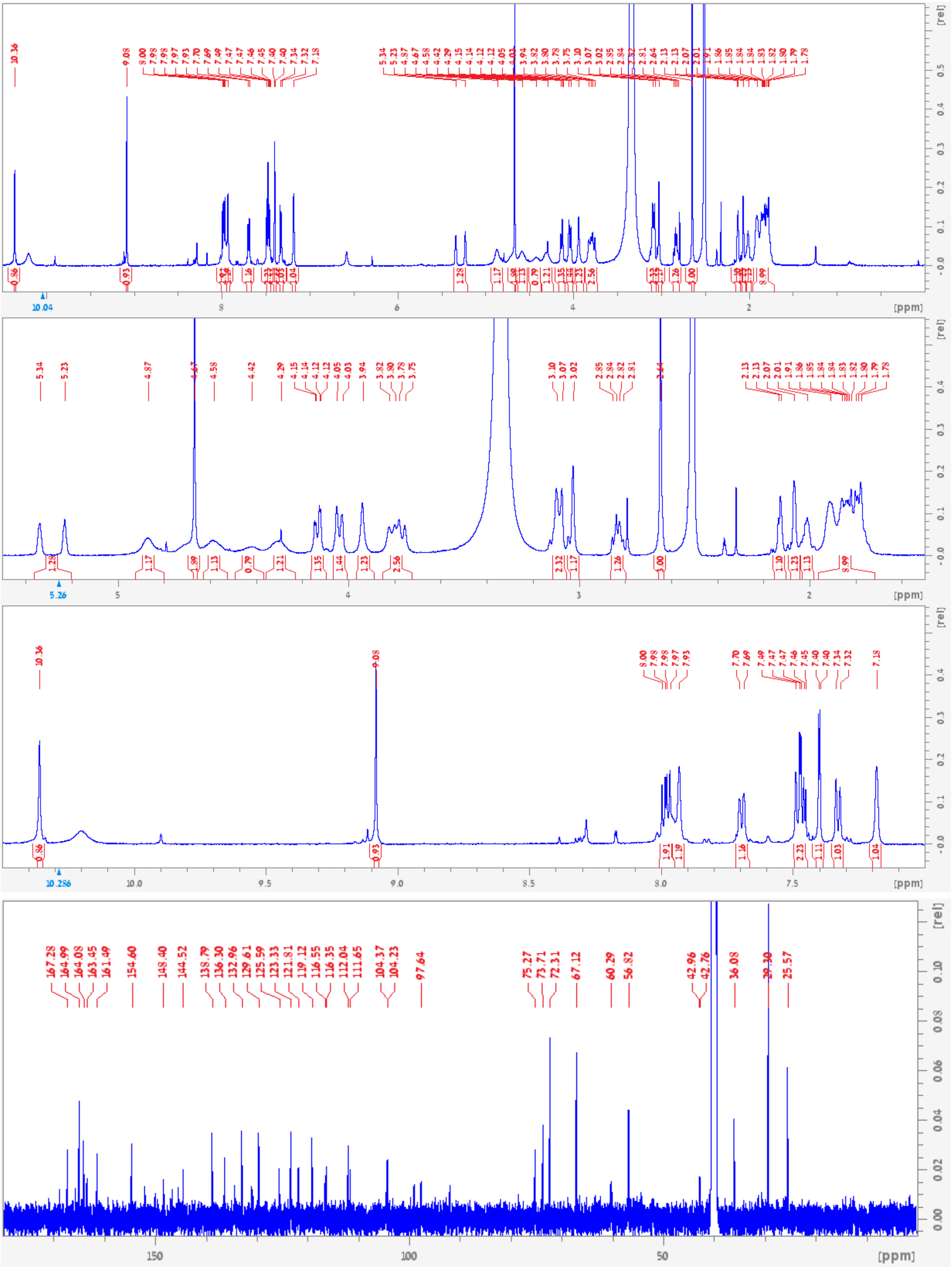


$^{1}H$ and $^{13}C$ NMR spectra of **NK-25**

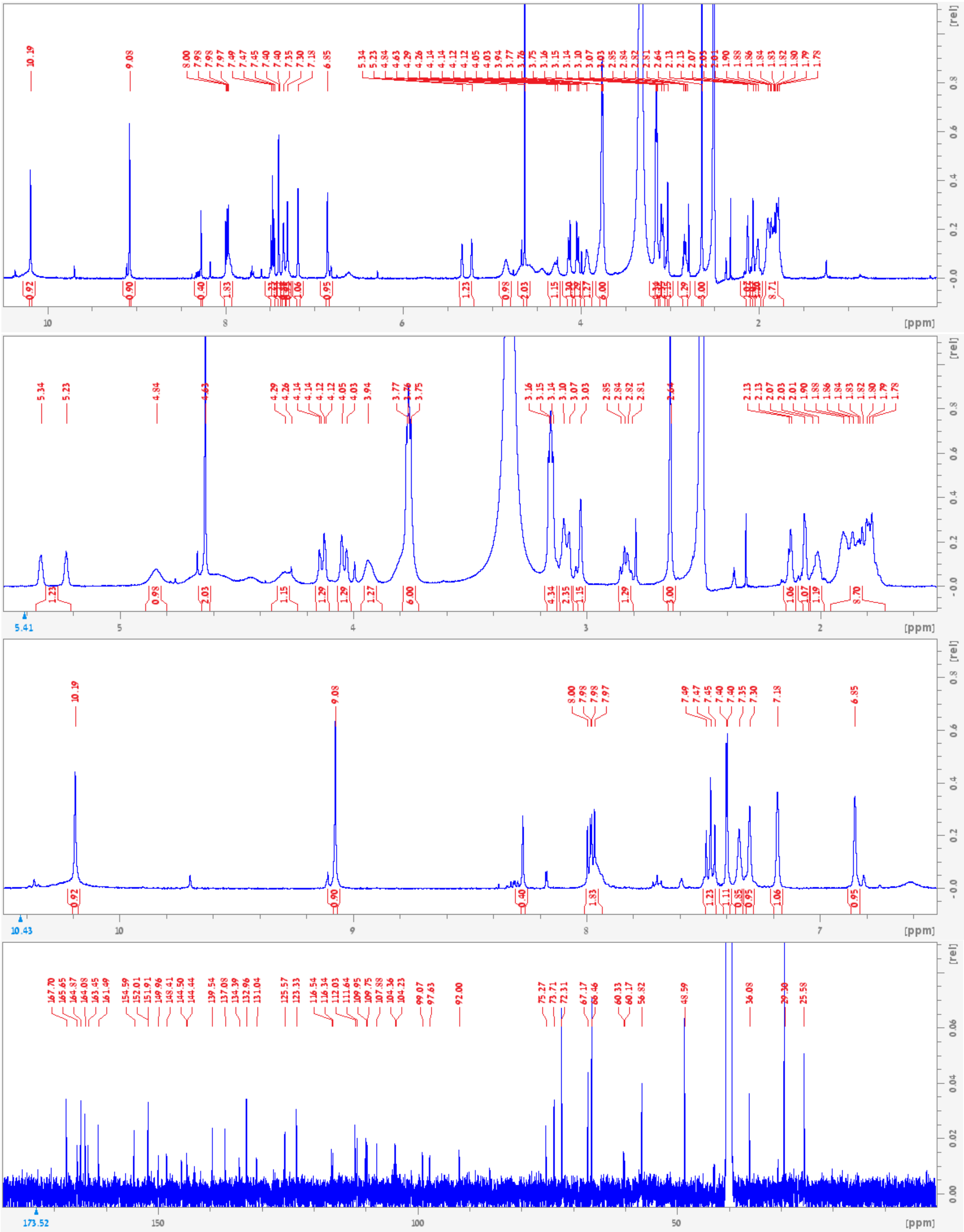


$^{1}H$ and $^{13}C$ NMR spectra of **NK-31**
